# Museomics reveals a non-monophyletic *Colpoptera* and repeated independent arrivals of Colpopterini in the Caribbean (Hemiptera: Fulgoroidea: Nogodinidae)

**DOI:** 10.64898/2026.12.09.772515

**Authors:** Jeidy C. Roman Irizarry, Dianaliz Feblez Rodriguez, Alfredo Rodriguez Ruiz, Cristian Arvelo Galera, Laura V. Martinez Aponte, Carlos Santos Flores, Timothy J. Colston, Brian W. Bahder, Charles R. Bartlett, Alex R. Van Dam

**Affiliations:** Department of Biology, University of Puerto Rico at Mayagüez, Carr. 108, Barrio Miradero Km 1.3, Mayagüez, Puerto Rico 00680, USA; Department of Entomology and Wildlife Ecology, University of Delaware, 250 Townsend Hall, Newark, DE 19716-2160, USA; Department of Entomology and Nematology, Fort Lauderdale Research and Education Center, University of Florida, 3205 College Ave., Davie, FL 33314-7719, USA; Museum für Naturkunde, Leibniz Institute for Evolution and Biodiversity Science, Invalidenstraße 43, 10115 Berlin, Germany

**Keywords:** ultraconserved elements, museomics, Caribbean biogeography, Nogodinidae, generic limits, incomplete lineage sorting, subspecies

## Abstract

Diversity in the planthopper tribe Colpopterini (Nogodinidae) is centered on the Caribbean and Central America, yet no phylogenomic study has been published for it, and generic limits rest entirely on external morphology. We generated ultraconserved element (UCE) data from 44 museum specimens, pinned and ethanol-preserved, and recovered up to 3,237 loci for 39 taxa spanning nine described genera, together with mitochondrial COI for 42 specimens. Recovery was governed by specimen age rather than preservation: pinned material collected since 2000 yielded as many loci as ethanol-preserved series. Concatenated maximum-likelihood and coalescent analyses agree that Colpopterini is monophyletic, and both reject the monophyly of *Colpoptera*, its largest genus. Species currently assigned to *Colpoptera* occupy four separate positions in the tribe with *Dozierana*, *Ugoa*, *Jamaha* and *Neocolpoptera* each nested among them, rendering *Colpoptera* paraphyletic. The mitochondrial tree recovers the same arrangement independently. Two intervening genera are represented by their type species, so the result cannot be attributed to misidentification. Combined with tegmen shape, the data point to ten lineages at the level of genus, at least four of them probably undescribed genera, whose formal treatment awaits study of the type species of *Colpoptera*. Island faunas are not single radiations: Puerto Rican taxa fall into three or more distantly related clades, and Jamaican and Hispaniolan taxa into at least two each. A fossil-calibrated chronogram places the crown of Colpopterini at 72.2 Ma (95% HPD 36.9-117.9), and among three geological scenarios compared in time-stratified DEC analyses, the one allowing the earliest island land fitted far better, reconstructing a Late Cretaceous ancestor shared by Central America, Hispaniola and South America, whereas a regional tectonic reconstruction implied dispersal from Central America to Hispaniola and the Puerto Rican Bank about 37-39 Ma. Within the *Colpoptera maculifrons* complex, the three nominal subspecies are interleaved in every analysis, co-occur at three localities, and show no nuclear differentiation, whereas populations from St. Croix and Dominica - islands never joined to the Puerto Rican Bank - differ from Puerto Rico by about 11% in COI, against 3.0-3.4% for islands on the Bank. The trinomial arrangement does not describe the variation in this complex.

## Introduction

The tribe Colpopterini (Hemiptera: Fulgoroidea: Nogodinidae) is primarily a Neotropical group of planthoppers ranging from Mexico through Central America and the Caribbean to South America. It was erected in Issidae (Gnezdilov, 2003) and later transferred to Nogodinidae (Gnezdilov, 2012), a history that reflects the wider instability of fulgoroid classification. As currently delimited, in the Americas the Colpopterini comprise 49 species in eight genera: *Colpoptera* Burmeister, 1835 (30 species), *Neocolpoptera* Dozier, 1931, *Jamaha* Gnezdilov & O’Brien, 2008 and *Caudibeccus* Gnezdilov & O’Brien, 2008 (both segregated from *Colpoptera*), *Dozierana* Gnezdilov, 2018, *Colomboga* Gnezdilov, 2023, *Aridorama* De Haas, Bartlett & Bahder, 2026, and *Ugoa* Fennah, 1945 (Gnezdilov & O’Brien, 2008; Gnezdilov, 2013, 2023; De Haas et al., 2026a, b). Of the 49 species, 29 in six genera are Antillean, from the Bahamas to the Leeward Antilles, and 20 in three genera are from the mainland and Trinidad; only *Colpoptera* has species in both. Species counts here and below are our own, from a checklist compiled from the World Auchenorrhyncha Database (Dmitriev et al., 2022 onward) and descriptions published since, as the database does not recognize subspecies. The southern African genus *Bumerangum* Gnezdilov, 2012 has also been placed in the tribe but lies outside the scope of this study. All of these boundaries have been drawn from external morphology alone. Neither the monophyly of the tribe nor the limits of its genera have been tested with genome-scale data: the only two specimens sequenced before, one each of *Colpoptera* and *Neocolpoptera*, were used in a study of planthopper symbionts only to screen for symbionts and were not included in its phylogeny (Michalik et al., 2026). The most recent molecular tree, based on COI, 18S and 28S rRNA, was built to test the placement of newly described species (Barrantes et al., 2026).

That absence matters because the tribe is being actively described. New taxa have appeared from Jamaica (*Jamaha playa* Bahder et al., 2023; *Colpoptera japortla* Bahder et al., 2024), Costa Rica (*C. stonei* Barrantes et al., 2024; *C. acinaces*, *C. alacuta* and *C. falx* Barrantes et al., 2025; *C. sudhii* and *C. zalomi* Barrantes et al., 2026), Colombia (*Colomboga brachyptera* Gnezdilov, 2023), the Leeward Antilles (*Aridorama cobbeni* De Haas et al., 2026b) and French Guiana (*Ugoa guianensis* De Haas et al., 2026a) within the last three years, alongside two fossil genera from Dominican amber (Poinar et al., 2021; Szwedo et al., 2022) and an older Nogodinidae from the Palaeocene of Argentina (Petrulevičius, 2005; Solórzano Kraemer & Petrulevičius, 2007). Canopy fogging in Amazonia suggests that planthopper diversity at these latitudes is undersampled by an order of magnitude (Barringer et al., 2019). As a result, new species are placed into genera whose reciprocal limits are untested, and the risk that the resulting classification does not track evolutionary history grows with every description.

*Colpoptera* is the largest genus in the tribe, with 30 species, 13 of them Antillean and 17 from Mexico, Central America and northern South America. The Puerto Rican Bank alone supports nine of these species, five of *Colpoptera* and four of *Neocolpoptera*, or eleven nominal taxa when the subspecies of *C. maculifrons* are counted (*maculata* is ranked as a species in the database and as a subspecies here): *C. brunnea* Muir, 1924, *C. fusca* Caldwell, 1951, *C. minuta* Caldwell, 1951, *C. m. maculifrons* Muir, 1924, *C. m. maculata* Dozier, 1931, *C. m. carinata* Dozier in Wolcott, 1936 and *C. m. flavifrons* Osborn, 1935; and *N. monticolens* Dozier, 1931, *N. portoricensis* Dozier, 1931, *N. nemonticolens* Caldwell, 1951 and *N. rara* Caldwell, 1951. Whether such island assemblages arose by in-situ radiation after a single arrival, or by repeated independent arrivals, is the central question of Caribbean historical biogeography and has been addressed for vertebrates and a handful of arthropod groups (Hedges, 2006; Ricklefs & Bermingham, 2008; Barker & Rodríguez-Robles, 2017; Crews & Esposito, 2020) but never for planthoppers. It bears directly on competing accounts of Antillean assembly, from the GAARlandia land-bridge hypothesis to strictly over-water dispersal (Iturralde-Vinent & MacPhee, 1999; Iturralde-Vinent, 2006; Pindell & Kennan, 2009; Ali, 2012; Ali & Hedges, 2021), and the geological history behind them is itself unresolved. Reconstructions disagree on when the Greater Antilles emerged, from Late Cretaceous land in global palaeo-elevation models (Scotese & Wright, 2018) to the emergence of the islands from Puerto Rico to Antigua only about 45 Ma (Montheil et al., 2025), and on whether and when land connected them to South America (Iturralde-Vinent & MacPhee, 1999; Ali & Hedges, 2021; Montheil et al., 2025). Rather than assume one history, we compare reconstructions under three of them.

The *C. maculifrons* complex is the most contentious species-level problem in the tribe. Its constituent forms have been treated at various times as full species and as subspecies (Muir, 1924; Dozier, 1931; Dozier in Wolcott, 1936; Fennah, 1955; Gnezdilov, 2013; Dmitriev et al., 2022 onward). They are separated principally by the frontal carina of the mesonotum, by wing venation and by coloration, characters whose continuity has never been assessed quantitatively, and the group has attracted no molecular work. Subspecies erected on such characters have repeatedly been found to not correspond to independently evolving lineages when tested (Zink, 2004), which makes the complex a useful test of whether the trinomial arrangement in *Colpoptera* describes anything real.

Ultraconserved elements have made phylogenies of exactly this kind tractable, because they can be captured from the degraded DNA of collection specimens, and they have resolved comparably difficult problems in other insect groups (Faircloth et al., 2012; Blaimer et al., 2015; Branstetter et al., 2017). Here we apply them to Colpopterini, working primarily from collection material, pinned and ethanol-preserved specimens spanning collection dates from 1940 to 2021. We ask three questions. Is the tribe monophyletic (and is *Colpoptera* monophyletic within it)? Do the Colpopterini of individual Caribbean islands descend from one arrival or several? And do the nominal subspecies of *C. maculifrons* correspond to independently evolving lineages?

## Materials and Methods

Full laboratory protocols, analytical parameters and the ancillary analyses summarised below are given in Supporting Information Appendix S1.

### Taxon sampling

We sampled 44 specimens of American Colpopterini and outgroups (Table S1). Ingroup sampling covered *Colpoptera* from Puerto Rico, the US and British Virgin Islands, the Dominican Republic, Dominica, Jamaica and Costa Rica, together with *Neocolpoptera* (Puerto Rico), *Dozierana* (Haiti), *Jamaha* (Jamaica) and *Ugoa* (Trinidad). Within *Colpoptera*, sampling focused on the *C. maculifrons* complex: *C. m. maculifrons* (n = 11), *C. m. maculata* (n = 8) and *C. m. carinata* (n = 2). Three Nogodinidae taxa outside Colpopterinae were included as intermediate outgroups, each an undetermined species of *Bladina* Stål, 1859 (Bladininae; Panama), *Vutina* Stål, 1862 (Nogodininae; Peru) and *Biolleyana* Distant, 1909 (Nogodininae; Panama), and the fulgorid *Zanna intricata* (Walker, 1858) (GCA_010016005.2) was used as the root. Material came from the UPRM Invertebrate Collection, the University of Florida Fort Lauderdale Research and Education Center (FLREC) and the US National Museum (USNM) and comprised both pinned museum specimens and ethanol-preserved field collections. Fresh material was available only from Puerto Rico and Costa Rica; for the rest of the range we relied on pinned specimens in these collections, as old as 1940 (Table S1). Counted against the Catalogue of Life (Bánki et al., 2026), the ingroup represents 13 of the 50 extant American species of Colpopterinae listed there (26%; the Catalogue treats *C. carinata* and *C. flavifrons* as species, hence 50 rather than the 49 of our checklist), five of the eight genera, which together hold 43 of the 50 species (86%), and two undescribed species of *Jamaha*. Authorities for all species-group names are given in Table S1 and are not repeated in the Results and Discussion. Specimens were photographed with a Leica M205 C stereomicroscope with a Leica FLEXACAM camera at UPRM; photographs of the holotypes of *C. acinaces* and *C. falx*, taken with a Leica M205 C and a Leica DFC25 camera, are reproduced from Barrantes et al. (2025). Specimens are identified throughout by their DNA extraction codes (Table S1); material from the USNM came from unsorted, unaccessioned Fulgoroidea and Issidae.

### Molecular methods and assembly

DNA was extracted from pro- and mesothoracic muscle with the DNeasy Blood & Tissue Kit (Qiagen). Extracts below 1 ng/uL were damage-repaired (NEBNext FFPE DNA Repair Mix) and whole-genome amplified with a phi29-based kit (GenomiPhi V2, Cytiva) at half the recommended incubation to limit bias. DNA was sheared on a Covaris M220 to a modal 300-500 bp, and libraries built with the NEBNext Ultra II kit at quarter reactions and sequenced as 150 bp paired-end reads on an Illumina NovaSeq 6000 (sequencing via MedGenome Labs Ltd., Foster City CA); the reads of five specimens (CMM3, CMM5, CMM7, Cmacu2 and CMC1) were produced on an Illumina HiSeq X, as their read headers record. Reads of 36 specimens were trimmed with Trimmomatic (Bolger et al., 2014; adapter clipping at 2:30:10, a three-base sliding window at Q25, leading and trailing bases below Q5 removed, minimum length 40 bp) and those of the other eight (the five HiSeq X specimens, CMC4, NCM1 and NCP1) with Cutadapt (Martin, 2011) at q20, and reads were assembled with SPAdes v3.15 (Bankevich et al., 2012) using k-mers up to 127. Because these are libraries from partly degraded material, assemblies are expectedly fragmented (Table S2).

### UCE extraction, alignment and matrices

UCE loci were recovered with PHYLUCE v1.7.3 (Faircloth et al., 2012), aligning the assemblies to the probes with LASTZ (Harris, 2007) at 50% identity, keeping contig-probe matches with at least 67% coverage and 80% identity, and slicing 400 bp of flanking sequence. Loci were aligned with MAFFT v7 (Katoh & Standley, 2013) and trimmed with Gblocks (Castresana, 2000; Talavera & Castresana, 2007) under relaxed parameters (b1 = 0.5, b4 = 8). A 40% completeness matrix was used throughout.

Because the genomes were shotgun-sequenced from museum specimens, the source contig of every UCE sequence was screened for human DNA with Kraken2 v2.17.2 (Wood et al., 2019) against a custom database of the human reference genome (GRCh38.p14), the published *Zanna intricata* genome and the two most complete Colpopterini assemblies (CMM3 and CB1, cleared beforehand of contigs aligning to the human genome). Every sequence whose source contig was classified as human was deleted from its aligned locus (in the 39-taxon matrix, 119 sequences in 72 loci from 20 specimens, 46 of them from JNC2), and loci left with fewer than 15 of the 39 taxa were dropped, leaving 2,553 of 2,572 loci (Appendix S1).

### Phylogenetic inference and gene tree conflict

Maximum-likelihood trees were estimated in IQ-TREE v3.1.2 (Minh et al., 2020) with each locus a partition, models chosen by ModelFinder Plus (Kalyaanamoorthy et al., 2017), and support from 1,000 ultrafast bootstrap (Hoang et al., 2018) and 1,000 SH-aLRT replicates (Guindon et al., 2010). Three nested analyses were run: 39 taxa (2,553 loci, each present in at least 15 of the 39 taxa); a 23-taxon *C. maculifrons* complex subset including CB1 and the Jamaican *Colpoptera* sp. JNC1 (1,073 loci); and a 9-taxon set of specimens exceeding 30% data completeness (2,927 loci). A coalescent species tree was estimated with ASTER (wASTRAL; Zhang & Mirarab, 2022) from per-locus gene trees for all 2,553 loci in the 39-taxon matrix, with local posterior probabilities (LPP) as support (Sayyari & Mirarab, 2016; Zhang et al., 2018), rooted on *Zanna* Kirkaldy and made ultrametric with chronos in ape (Paradis & Schliep, 2019); because JNC2 retained few loci, the ASTER tree was also re-estimated without it, and its placement was tested on its own 28 loci with the backbone of either tree fixed, by constrained IQ-TREE searches (models selected as above) and approximately unbiased (AU) tests of each candidate position (Shimodaira, 2002; 10,000 RELL replicates).

Gene and site concordance factors were computed in IQ-TREE (Minh et al., 2020) with 100 quartets per branch. Under incomplete lineage sorting (ILS) alone the two discordant topologies gDF1 and gDF2 are expected in equal frequency, whereas introgression produces an excess of one over the other; the two were compared at each branch with a two-sided exact binomial test on the gene tree counts, with Holm correction across branches. Normalized Robinson-Foulds distances (Robinson & Foulds, 1981) between each gene tree and the concatenated tree were computed in phangorn (Schliep, 2011). Because short internal branches can make a single ancestral polymorphism appear as repeated evolution, we estimated coalescent branch lengths and hemiplasy risk following Guerrero & Hahn (2018) and Hibbins et al. (2020); the analysis is reported in Appendix S1 (Fig. S7).

### Species delimitation and population structure

Joint delimitation and species tree estimation used BPP v4.7.0 under the multispecies coalescent (A11; Yang, 2015; Flouri et al., 2018) on 500 loci, with specimens assigned to the three subspecies and to CB1, a *C. m. carinata* specimen treated as a fourth group (in the 23-taxon analysis the Jamaican outgroup, JNC1, formed a fifth), with inverse-gamma priors θ ∼ IG(3, 0.002) and τ0 ∼ IG(3, 0.01), and 100,000 samples taken every second iteration after a burn-in of 8,000. The 9-taxon analysis was run three times from different random seeds. One biallelic SNP per locus was extracted for principal component analysis (scikit-learn; Pedregosa et al., 2011), ADMIXTURE v1.3.0 at K = 1-5 (Alexander et al., 2009) via PLINK v1.9 (Chang et al., 2015), and F-statistics; the 23-taxon ADMIXTURE analysis was run from 100 random seeds per K, and the run with the highest likelihood is reported. Differentiation between morphs and between localities was quantified with Hudson’s FST as a ratio of averages (Bhatia et al., 2013), the least biased estimator at small and unequal sample sizes, restricted to the eight individuals genotyped at 40% or more of the 2,921 SNPs. Isolation by distance was tested with Mantel tests (Mantel, 1967) in vegan (Oksanen et al., 2022) with 9,999 permutations and a fixed random seed, on patristic distances from the 23-taxon UCE tree, uncorrected COI p-distances (pairwise deletion) and great-circle distances between collecting localities, stratified to separate the Puerto Rican Bank and Virgin Islands core from the peripheral populations on St. Croix and Dominica. Full results are in Appendix S1 (Figs S3, S4, S10; Tables S3, S4).

### Mitochondrial COI

COI was recovered from mitochondrial scaffolds identified by coverage-based screening of the assemblies, using published *Colpoptera* barcodes as queries. Where several scaffolds carried COI hits we preferred high-coverage scaffolds over low-coverage ones, since the latter are likely NUMTs or trace contamination; sequences below 300 bp were discarded. Extracted sequences were combined with 10 published GenBank barcodes and the holotype barcode of *Jamaha* playa (OQ120945), aligned with MAFFT using --adjustdirectionaccurately, and analysed in IQ-TREE under GTR+G with 1,000 ultrafast bootstrap replicates. All 42 sequences were checked for internal stop codons under the invertebrate mitochondrial code and none was found. Identifications of the Costa Rican specimens were checked against every Colpopterini COI sequence in GenBank (retrieved 4 November 2026), which includes the holotype barcodes of *C. acinaces*, *C. falx*, *C. sudhii* and *C. zalomi* (Barrantes et al., 2025, 2026), with BLASTN v2.17.0 (Camacho et al., 2009).

### Divergence times

Divergence times were estimated in RevBayes (Höhna et al., 2016) on a concatenated alignment of 49 UCE loci (18,615 bp, 39 taxa), the top-ranked among loci with at least 30 variable sites and a root-to-tip variance below 1 in their gene trees, ranked by a combined score of completeness, number of variable sites and clock-likeness under GTR+G+I with an uncorrelated lognormal relaxed clock (Drummond et al., 2006) and a birth-death prior. The topology was fixed to the ASTER tree to avoid conflict between the concatenated likelihood surface and the coalescent topology; node support in the dated tree is therefore 1.0 by construction and ASTER LPP values are reported instead. Three minimum-age calibrations were applied: the Colpopterini crown at 15.8 Ma from the Dominican amber fossils *†Yobuenahuaboshka rectangialatus* (Szwedo et al., 2022) and *†Jatoba losbrachi* (Poinar et al., 2021); the Nogodinidae crown at 56 Ma from *Celinapterix* of the Palaeocene of Argentina (Petrulevičius, 2005); and a lognormal prior with mean approximately 125 Ma on the Fulgoroidea root from secondary calibrations. A fourth calibration on the Nogodinini stem was dropped because the ASTER topology renders that tribe paraphyletic. Two independent runs of 500,000 generations, each after 20,000 generations of move tuning and sampled every 500 generations, were run on a GPU with a RevBayes build using the BEAGLE library v4.0.1 (Ayres et al., 2019; RevBayes development branch dev_beagle-rebased, commit 7a1d23d), and the final likelihoods of both runs were confirmed by re-scoring their checkpoints with RevBayes v1.3.2. After a 15% burn-in per run, convergence was assessed with the potential scale reduction factor and the effective sample size summed over the two runs (coda; Plummer et al., 2006), and the maximum clade credibility tree was then summarised in RevBayes without *Colpoptera* sp. JNC2. Of the 49 dating loci, JNC2 retained only one (uce-279) after its human-derived sequences were removed, so its age in the dated tree rested on a single locus; it was therefore pruned from every post-burn-in tree before the summary, and the analyses based on the dated tree (biogeography and tegmen shape) exclude it.

### Biogeography

Ancestral areas were estimated on the dated tree in BioGeoBEARS (Matzke, 2013) over six areas - Puerto Rican Bank, Jamaica, Hispaniola, Lesser Antilles, Central America and South America - comparing DEC, DIVALIKE and BAYAREALIKE with and without founder-event speciation (Matzke, 2014) by AIC weight. Because unconstrained models reconstructed areas that were submarine at the ages concerned, we ran a time-stratified analysis with three intervals reflecting island availability, following the palaeogeography of Iturralde-Vinent & MacPhee (1999; hereafter IVM99), with Jamaica emergent only after 15 Ma (Robinson, 1994): before 35 Ma, when only the mainland areas existed; 35–15 Ma, with the Puerto Rican Bank and Hispaniola added; and after 15 Ma, with all six areas available. Dispersal between non-adjacent areas was penalised in each stratum. Paleocoastlines for nine time slices were reconstructed with the GPlates Web Service (Müller et al., 2018) under the SETON2012 model (Seton et al., 2012). A maximum-likelihood reconstruction over the same areas was also run with fitMk in phytools (Revell, 2012) on both the IQ-TREE and ASTER topologies under two alternative codings of St. Croix, as a sensitivity test; it is reported in Appendix S1 (Fig. S2).

Because the reconstruction depends on the island history imposed, the time-stratified analysis was repeated under two further geological scenarios on the same tree and data, with the same models and the same base dispersal multipliers, so that log-likelihoods are directly comparable (Table S5). The GrANoLA scenario follows the plate reconstruction of Montheil et al. (2025): the Puerto Rican Bank, Hispaniola and the Lesser Antilles are available from 45 Ma, when the islands from Puerto Rico to Antigua emerged, with increased dispersal between South America, the Lesser Antilles and the Puerto Rican Bank along their 45–25 Ma land corridor, and Jamaica, which that study does not treat, available after 15 Ma as before; it was also run without the corridor. The PALEOMAP scenario derives island availability from the palaeo-elevation models of Scotese & Wright (2018): each area was represented by a box moved through time with the PALEOMAP rotation model via the GPlates Web Service, and an island was available in each 5-Myr time slice in which its box held at least 1,000 km² of land above sea level, with isolated single-slice gaps filled (Appendix S1). An analysis with the same dispersal multipliers and no time strata served as a reference. DEC results are reported for comparability across scenarios, because AIC comparisons involving +J models are contested (Ree & Sanmartín, 2018). For each scenario, 100 biogeographical stochastic maps (Dupin et al., 2017) of the DEC fit were used to count the independent arrivals that left sampled descendants, to date dispersal events and to summarize lineage ranges through time (Table 3; Figs 6, S14–S17).

### Tegmen shape

To ask whether the shape of the tegmen tracks the phylogeny, and where it changed fastest, we analysed the outline of the tegmen nearest the camera in lateral photographs (see Taxon sampling), one specimen for each tip of the dated tree for which a usable photograph existed. Of the 34 ingroup tips of the dated tree (*Colpoptera* sp. JNC2 was pruned from it; see Divergence times), 27 had one; for the others the specimen was dissected, its tegmina were broken or detached, or no photograph of adequate resolution existed. Each tip is represented by its sequenced voucher specimen, except *C. acinaces* and *C. falx*, for which photographs of the holotypes, provided by B.W. Bahder, were used in place of the vouchers (CR_VB and CR_LSLV2). The tegmen of one *C. m. maculata* specimen (CMM10) is damaged at the apex and was excluded, leaving 26 specimens. Outlines were proposed in Descriptron v2.8.8 (Van Dam & Štarhová Serbina, 2026; Van Dam, 2026) from DINOv3 image features (Siméoni et al., 2025) and every outline was checked and corrected by hand in the Descriptron annotation window. Shape was analysed entirely within Descriptron v2.8.8 (Van Dam, 2026; source code at https://github.com/alexrvandam/Descriptron, archived at https://doi.org/10.5281/zenodo.24085970), from the hand-corrected outlines to the comparative analyses. One hundred semilandmarks were placed at equal intervals along each outline and slid to minimise bending energy (Bookstein, 1997); outlines that were mirror images of the others (photographs of the right side, or of specimens lying on their back) were reflected, and the configurations were superimposed by generalised Procrustes analysis (Rohlf & Slice, 1990) and summarised by principal components. Phylogenetic comparative analyses were run with descriptron_phylo (Descriptron v2.8.8) on the RevBayes maximum clade credibility tree pruned to the 26 specimens. Phylogenetic signal was measured as Kmult (Adams, 2014), the multivariate form of Blomberg’s K (Blomberg et al., 2003), with 999 permutations, for the Procrustes coordinates, the first six shape principal components, four outline descriptors (aspect ratio, length-to-height ratio, extent and solidity) and the colour pattern of the tegmen (578 features of homologous grid cells), and for each semilandmark separately, with a Benjamini & Hochberg (1995) correction across semilandmarks. Brownian motion (BM; Felsenstein, 1985), a single-optimum Ornstein-Uhlenbeck model (OU; Hansen, 1997), an early burst (Harmon et al., 2010), Pagel’s (1999) lambda and white noise were fitted to each of the first six principal components and compared by AICc, for PC1 and PC2 together with the regime models below, to identify the best-fitting model for each axis (Table S6E). Branch-specific rates of shape change were estimated under variable-rate Brownian motion by penalised likelihood (lambda = 1; Revell, 2021), and ancestral outlines at the internal nodes by maximum likelihood under BM on each Procrustes coordinate, as fastAnc in phytools (Revell, 2012).

Shifts between adaptive regimes were sought without a priori groups with SURFACE (Ingram & Mahler, 2013). To test whether the *C. maculifrons* complex, whose falcate tegmen is recognisable by eye, occupies a shape optimum or evolves at a rate of its own, the complex was contrasted with all other taxa. Membership of the complex was mapped on the tree under an Mk model (equal rates; an all-rates-different model fitted worse by AICc) with 200 stochastic maps (Huelsenbeck et al., 2003), and models with one optimum (OUM; Butler & King, 2004) or one Brownian rate (BMS; O’Meara et al., 2006) for each of the two groups were compared with BM, OU, SURFACE and white noise, the last with and without one mean per group. Because these models standardise their input and multivariate fits to principal components can be misleading (Uyeda et al., 2015), each was fitted to shape PC1 and PC2 separately.

Whether tegmen shape distinguishes the clades of the dated tree was tested with descriptron_trait_stats (Descriptron v2.8.8) on the six clades represented by at least two photographed tegmina: PERMANOVA on the first ten shape principal components (9,999 permutations), pairwise PERMANOVA with Benjamini-Hochberg correction, and leave-one-out nearest-neighbour assignment on the first five components. Each clade was also compared with all other tegmina, by PERMANOVA with Benjamini-Hochberg correction across the six clades and by phylogenetic generalised least squares under Brownian motion on the dated tree (descriptron_phylo; 9,999 permutations), and, because the trees disagree on the sister of JGH, the PERMANOVA and the assignment were repeated with JGH grouped with *C. insularis*; JNC2, which is not in the dated tree, was then placed by its tegmen alone: the tegmen was added, the Descriptron analysis re-run on all 27 tegmina, JNC2 assigned by leave-one-out under each of its two molecular placements (with *Jamaha* sp. JBT and JGH, as in the ASTER tree, or with *C. insularis*, as in the concatenated tree), and each clade again compared with all other tegmina by PERMANOVA.

## Results

### Data recovery

Of 44 specimens sequenced, 38 passed quality filtering and entered the full analysis, which with the published *Zanna intricata* genome comprised 39 taxa, with 3,237 UCE loci in the probe-match database and 3,198 recovered for the 23-taxon complex subset. Of the 43 specimens with full collection data, 29 were pinned and 14 ethanol-preserved. Recovery ranged from 19 loci (CMM8, collected 1947) to 2,755 (NCM1, 2019), and is predicted by the age of the specimen rather than by how it was preserved (Fig. S1). Collection year explains most of the variation in recovery (r = 0.79 between year and log10 loci, n = 43, R2 = 0.62), whereas preservation mode adds little once age is accounted for: pinned specimens collected since 2000 returned a median of 1,588 loci and as many as 2,676, against a median of 170 and a maximum of 555 for pinned material collected before 2000. The comparison is sharpest between the two best-preserved series. Four pinned specimens collected between 2007 and 2009 (CDR1, 2,676 loci; NCP1, 2,671; CMM7, 2,647; CMM5, 2,645) each yielded more loci than every one of the five ethanol-preserved Costa Rican specimens collected in 2019 (650-2,043). Pinning is therefore not what limits UCE recovery in this group; decades in the collection are. At 40% completeness, the 39-taxon matrix comprised 2,553 loci (each present in at least 15 of the 39 taxa). For the 23-taxon complex subset, 3,036 loci were retained after alignment and trimming (mean length 339 bp, mean 8.0 taxa per locus, 15,644 parsimony-informative sites), of which 1,073 met 40% completeness for the 23-taxon analysis and 2,927 entered the 9-taxon analysis. COI was recovered from 42 of 44 assemblies.

### Colpopterini is monophyletic; *Colpoptera* is not

Both nuclear analyses recovered Colpopterini as monophyletic with maximal support (100/100 in IQ-TREE; LPP = 1.00 in ASTER), with the non-Colpopterini Nogodinidae outside it and *Zanna* as the root (Fig. 1). Neither recovered the sampled species of *Colpoptera* as a clade. In the concatenated tree, *C. brunnea* (CCB1, CB2) fell with an early-diverging clade (100/100) with *Colpoptera* cf. *nana* CDR1 and *Dozierana* sp., within which *Dozierana* was sister to CDR1 (100/100). *Ugoa glauca* diverged next (90.5/92). *Colpoptera insularis* grouped with the Jamaican JNC2 and JGH and with *Jamaha* sp. JBT (100/100); the two *Neocolpoptera* formed a clade of their own (100/100); and the *C. maculifrons* complex, with *Colpoptera* sp. JNC1 (100/100) and the five Costa Rican specimens (*C. acinaces*, *C. falx*, *C. stonei* and *C. zalomi*), formed the remaining clade (100/100). The ASTER tree recovered the same groupings, with strong support for the *C. brunnea* + CDR1 + *Dozierana* clade (LPP = 1.00) and weaker support for most other groupings (LPP 0.75-0.94). Species currently assigned to *Colpoptera* therefore occupy four separate positions within Colpopterini, and each of the four other genera sampled, *Dozierana*, *Ugoa*, *Jamaha* and *Neocolpoptera,* is nested among them, leaving *Colpoptera* non-monophyletic and paraphyletic with respect to all four (Fig. 1).

**Figure 1.**
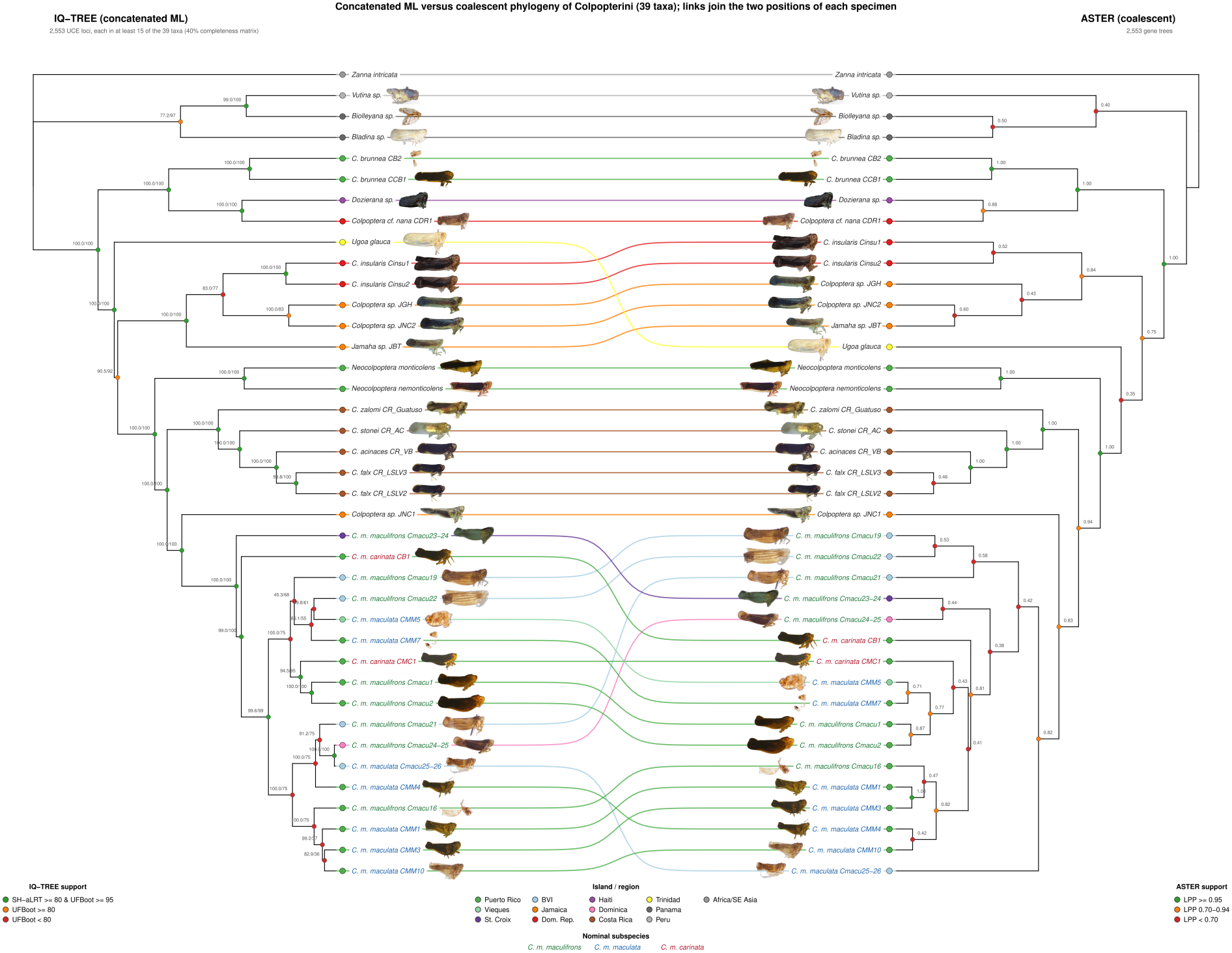
Tanglegram comparing the concatenated maximum-likelihood (IQ-TREE, left) and coalescent (ASTER, right) phylogenies of Colpopterini (39 taxa), both estimated from the same 2,553 UCE loci, each present in at least 15 of the 39 taxa (40% completeness matrix), with specimens labelled by taxon and voucher and lateral habitus photographs where available. Lines connect the two positions of each terminal. Node symbols give support: green, SH-aLRT >= 80 and UFBoot >= 95 (IQ-TREE) or LPP >= 0.95 (ASTER); orange, UFBoot >= 80 or LPP 0.70-0.94; red, UFBoot < 80 or LPP < 0.70. Tip dots indicate island or region. Species currently assigned to *Colpoptera* occupy four separate positions, with *Dozierana*, *Ugoa*, *Jamaha* and *Neocolpoptera* nested among them.

The mitochondrial data recover the same arrangement independently (Fig. 2). JBT and JNEW1 form a pair (UFBoot 95) sister to the *Jamaha playa* holotype barcode (97), within a clade that also contains JGH, JNC2 and *C. insularis* (99). Sequences from Costa Rica, Jamaica, Hispaniola and Puerto Rico are interdigitated rather than grouped by island, and species assigned to *Colpoptera* again fail to form a clade. Compared tip-for-tip across the tribe, the nuclear and mitochondrial topologies are congruent for the deeper relationships within Colpopterini, and essentially all cytonuclear discordance is confined to the *C. maculifrons* complex (Fig. 3). Five of our specimens matched published GenBank barcodes, confirming their identifications: CR_VB matched the holotype of *C. acinaces* (PV232737.1), CR_AC matched *C. stonei* (PP378885.1) and CR_Guatuso matched the holotype of *C. zalomi* (PX913410.1), each at 0% divergence, and CR_LSLV2 and CR_LSLV3 matched the holotype of *C. falx* (PP780002.1) at 0.7% and 0.6% divergence, so we refer them to *C. falx*. Coverage-aware scaffold selection detected two cases of NUMT or trace-contaminant capture, in *Neocolpoptera nemonticolens* (NCP1, a 3.5x scaffold identical to *C. maculifrons* alongside an authentic 196x scaffold 14.3% divergent from it) and in *N. monticolens* (NCM1, 3.4x versus 564x).

**Figure 2.**
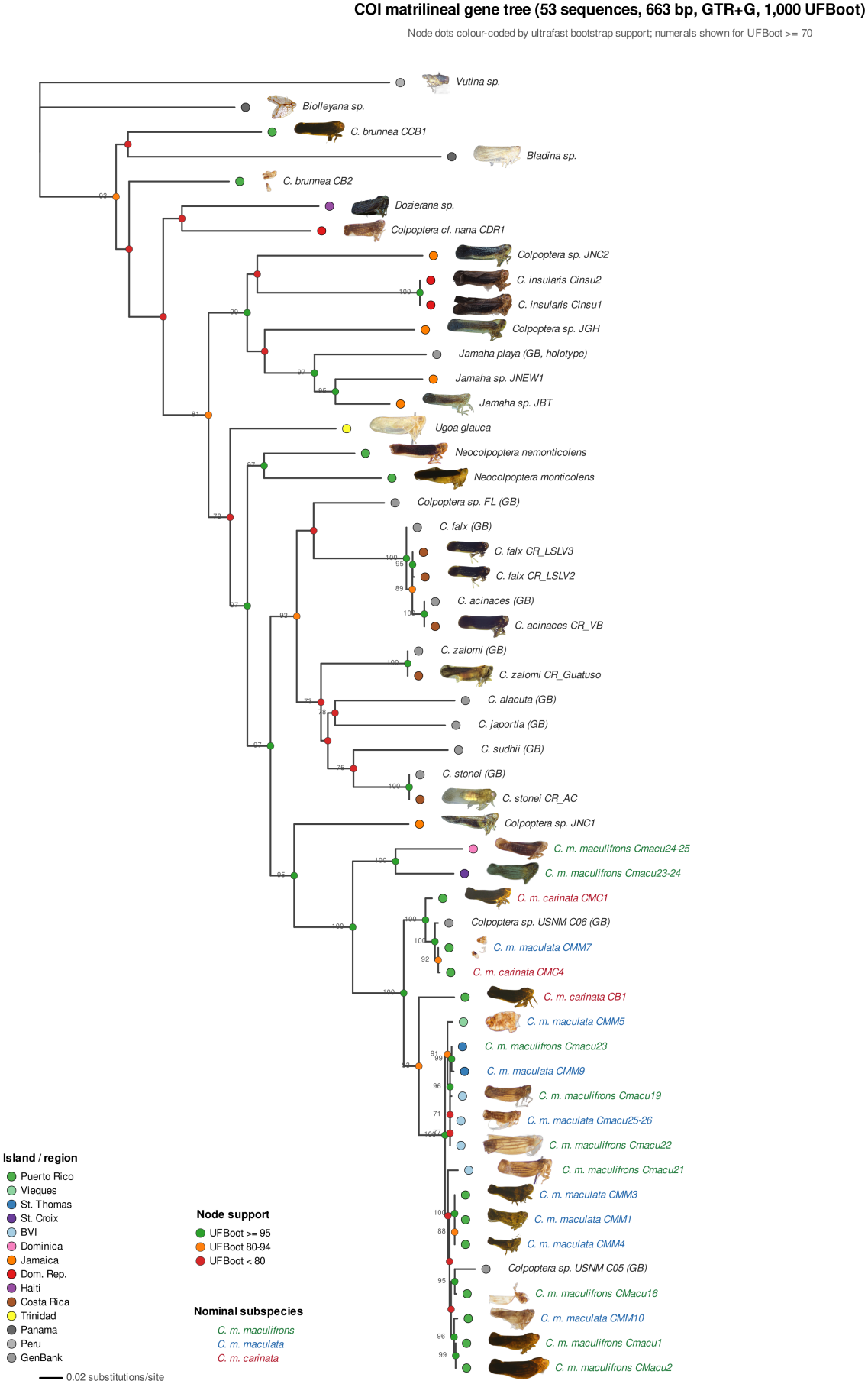
Mitochondrial (COI) gene tree of Colpopterini, all 53 sequences: 42 extracted from the genome assemblies, 10 published GenBank barcodes, and the holotype barcode of *Jamaha playa* (OQ120945). Maximum likelihood, 663 bp, GTR+G, 1,000 ultrafast bootstrap replicates. Node dots are coloured by bootstrap support, with numerals at or above 70; tips carry lateral habitus photographs where available and are coloured by island or region, with the three nominal morphs of the *C. maculifrons* complex coloured as elsewhere. Sequences from Costa Rica, Jamaica, Hispaniola and Puerto Rico are interdigitated rather than grouped by island, and *Colpoptera* again fails to form a clade, independently of the nuclear result in Fig. 1.

**Figure 3.**
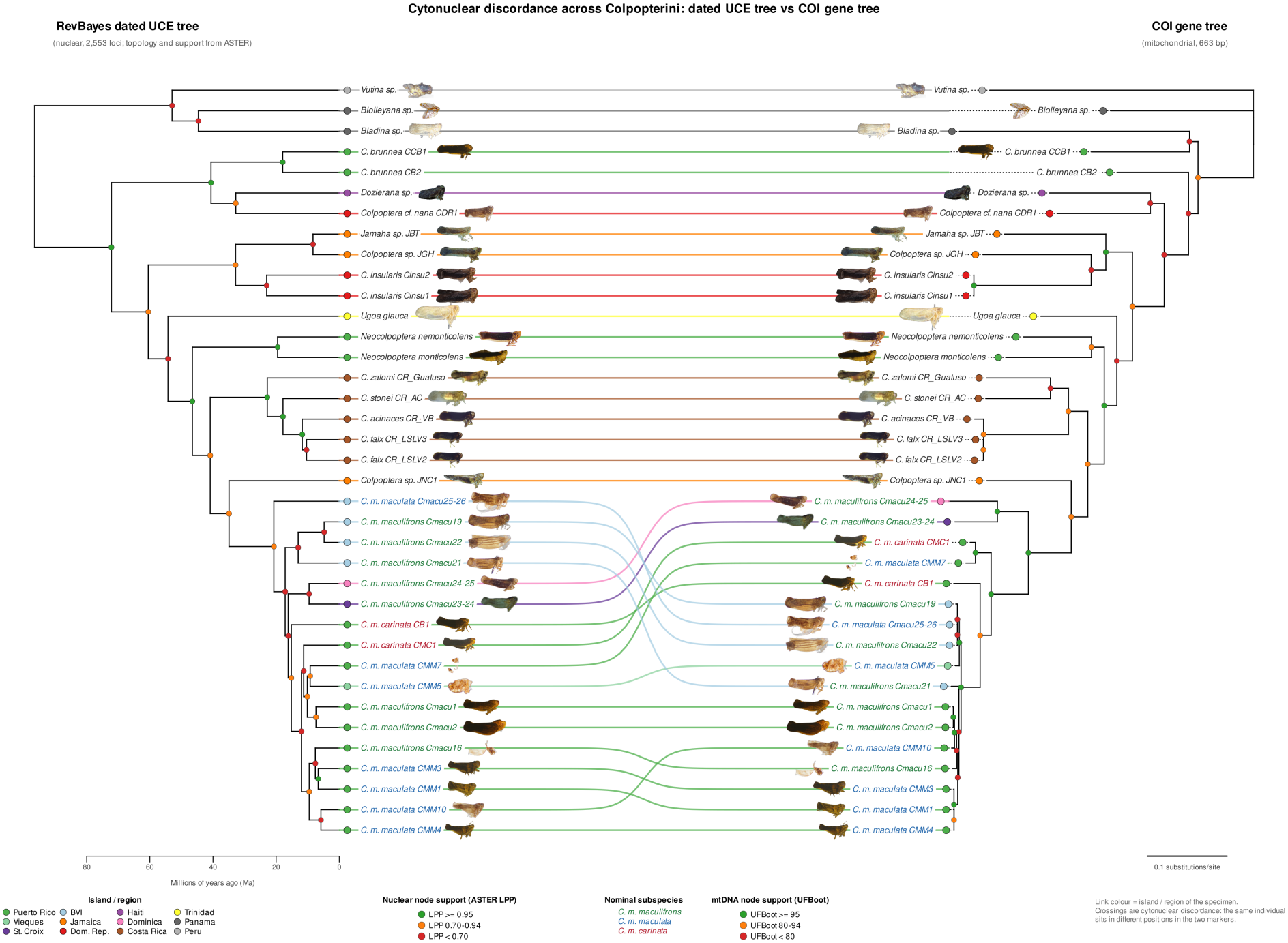
Cytonuclear tanglegram for the 38 individuals sequenced for both markers. Left, the fossil-calibrated nuclear chronogram, with node dots giving ASTER local posterior probabilities transferred by clade (the dated tree’s own posteriors are 1.0 by construction, the topology having been fixed to ASTER). Right, the maximum-likelihood COI tree with ultrafast bootstrap support. Both scales are real: millions of years on the left, substitutions per site on the right. Links join the two positions of each individual and are coloured by island or region. Links run essentially straight through the deeper part of the tribe and cross almost exclusively within the *C. maculifrons* complex, so cytonuclear discordance here is confined to the radiation in which the nuclear gene trees are themselves in conflict.

### Island faunas are not single radiations

No island fauna in this dataset is a single radiation. Puerto Rican taxa fall into at least three distantly related clades - the *C. maculifrons* complex, *C. brunnea* (CB2 + CCB1) and *Neocolpoptera* - each strongly supported in both trees. Jamaican taxa fall into at least two: JNC1 with the complex and the Costa Rican species, and the remaining Jamaican taxa with the Hispaniolan *C. insularis*. Within the latter group the concatenated tree places JGH and JNC2 together (100/83) as sister to *C. insularis* (83/77), with JBT outside them, and in the mitochondrial tree JBT and JNEW1 fall with *Jamaha*; the ASTER tree instead weakly joins JNC2 with JBT (LPP 0.60) and these with JGH (LPP 0.43). Re-estimated with the same settings from the same gene trees without JNC2, the ASTER tree has the ingroup topology of the dated tree, joining JBT and JGH at LPP 0.53 and these and *C. insularis* at 0.90. These low-coverage specimens share few loci (of the 2,553: JBT 138, JGH 317, *C. insularis* 408, JNC2 28): only two gene trees contain JBT, JGH and *C. insularis*, both joining JBT with JGH, and JNC2 shares one locus with JBT, four with JGH and eight with *C. insularis*. On its own 28 loci, JNC2 was rejected as the sister of *C. insularis* whether the ASTER or the concatenated backbone was fixed (ΔlnL = 37.5 and 37.0; AU P < 0.0001), whereas its attachment to JBT, to JGH or to the stem of the clade could not be distinguished (ΔlnL ≤ 0.54). Hispaniolan taxa fall into two clades: *C. insularis* in one, and, *C.* cf. *nana* (CDR1), with *Dozierana* in another (LPP = 0.88). The pattern was recovered in both the concatenated and the coalescent tree, and all four maximum-likelihood ancestral area reconstructions across two topologies and two codings of St. Croix gave the Puerto Rican Bank and Hispaniola more than one independent arrival (Fig. S2). Jamaica received more than one in two of the four; the other two placed the root itself in Jamaica (P = 0.96) or equally in Jamaica and South America (P = 0.47 each), an inference about the deepest node that we do not draw from these single-area models, which lack time strata (Appendix S1). The pattern is therefore insensitive both to the method of inference and to the treatment of ambiguous localities.

### The *C. maculifrons* trinomials do not partition the variation

In all three nuclear analyses, specimens assigned to *C. m. maculifrons*, *C. m. maculata* and *C. m. carinata* were completely interleaved, and no subspecies was monophyletic (Fig. 1). In the 23-taxon analysis, *C. m. carinata* CMC1 was embedded among *C. m. maculifrons* specimens and *C. m. maculifrons* Cmacu16 was sister to the *C. m. maculata* pair CMM3 + CMM1. In the 9-taxon analysis, 7 of 8 nodes received 100/100 support on a bush-like topology with very short internodes, yet the same interleaving held. The ASTER tree agreed: CMM1 + CMM3 were strongly supported as sisters (LPP = 1.00), but Cmacu16 was again placed with them rather than with other *maculifrons* (LPP = 0.47). The same interleaving is present in the mitochondrial tree, and in both markers, specimens group by island rather than by morph (Fig. 5).

Three sampled localities are morphologically mixed. At Maricao, Puerto Rico, *C. m. carinata* (CB1, CMC1) and *C. m. maculifrons* (Cmacu16) were collected together; at Carite, *C. m. carinata* (CMC4) and *C. m. maculata* (CMM7) co-occur; and on St. Thomas, *C. m. maculata* (CMM8, CMM9) and *C. m. maculifrons* (Cmacu23) were taken at the same site. Collection records further show that both the *maculifrons* and *maculata* morphologies occur throughout the Puerto Rican Bank and the Virgin Islands, so the polymorphism is general across the core of the range.

Nuclear differentiation between morphs is absent, and the contrast with geography is direct (Table S3). Two of the three morph comparisons return negative Hudson’s FST values (*carinata*-*maculifrons*, -0.054; *maculata-maculifrons*, -0.066), which arise when within-group variation exceeds between-group variation, and the third is near zero (*carinata-maculata*, 0.030); the mean is -0.030. The one locality comparison with adequate coverage in both groups, Guanica versus Maricao, returns FST = 0.094, roughly threefold larger. At Maricao, the only site where both morphs have adequate coverage, two individuals of the same morph (CB1 and CMC1) differ at 30.3% of 1,735 shared SNPs, while a *carinata* and a *maculifrons* individual from that site (CB1 and Cmacu16) differ at 28.8% of 1,426. Two planthoppers of the same nominal subspecies from one locality are as distinct from one another as either is from a different subspecies at the same site. Consistent with this, PCA showed no clustering by subspecies and ADMIXTURE assigned every individual at least 99.998% to a single cluster at K = 2 and K = 3, with cluster membership corresponding to neither taxonomy nor locality (Figs S3, S4).

### Pervasive incomplete lineage sorting

Gene concordance factors were low throughout: 0-28.6% (mean 9.5%) across the 23-taxon tree and 10.9-25.0% (mean 17.6%) across the better-covered 9-taxon tree. At 22 of the 23 internal branches at which discordant gene trees were recovered, the two discordant topologies did not differ in frequency (Table 1) - the signature expected under ILS, whereas introgression would produce an excess of one over the other. The exception was the branch uniting Cmacu16, CMM1 and CMM3 in the 9-taxon analysis (branch 10; 152 against 88 gene trees); in the 23-taxon analysis no branch showed a significant excess after Holm correction, including the same lineage (branch 35; 37 against 18). Limited introgression involving the Cmacu16 + CMM1 + CMM3 lineage therefore cannot be excluded; elsewhere the discordance is consistent with ILS alone. Discordance was extreme: the mean normalized Robinson-Foulds distance between the 1,073 gene trees and the concatenated tree was 0.907, with most gene trees approaching 1.0 (Fig. S6). A NeighborNet of the same alignment shows the conflict directly, with the complex resolving as a dense reticulate core in which the three morphs occupy no separate regions (Fig. S5). Coalescent branch lengths within the complex are correspondingly short (median 0.061 coalescent units across 15 internal branches), giving a median probability of gene tree discordance of 0.63 and a hemiplasy risk factor near 30, so morphs that appear polyphyletic on the tree are expected to do so from discordant sorting of a single ancestral polymorphism rather than from repeated evolution (Appendix S1).

**Table 1.** Gene (gCF) and site (sCF) concordance factors and the frequencies of the two alternative discordant topologies (gDF1, gDF2) at every internal branch of the 23-taxon and 9-taxon UCE trees of the *C. maculifrons* complex. Each branch is identified by the smaller of the two groups of specimens it separates (voucher codes as in Table S1). Support is SH-aLRT/UFBoot; gDFP, gene trees discordant through paraphyly; decisive, number of gene trees informative for the branch. Under incomplete lineage sorting alone gDF1 and gDF2 are expected to be equal; the asterisk marks the one branch at which they differ (two-sided exact binomial test on the gene tree counts, Holm-corrected P < 0.05).

| **Analysis** | **Branch** | **Clade** | **Support** | **gCF (%)** | **gDF1 (%)** | **gDF2 (%)** | **gDFP (%)** | **Decisive** | **sCF (%)** |
|---|---|---|---|---|---|---|---|---|---|
| 23-taxon | 24 | Cmacu20 + Cmacu21 + Cmacu23 + Cmacu24-25 + Cmacu25-26 + CMC4 + CMM4 + CMM8 + CMM9 | 82.5/86 | 10.0 | 0.0 | 0.0 | 90.0 | 10 | 10.4 |
| 23-taxon | 25 | Cmacu20 + Cmacu21 + Cmacu23 + Cmacu24-25 + Cmacu25-26 + CMC4 + CMM10 + CMM4 + CMM8 + CMM9 | 100/100 | 5.6 | 16.7 | 0.0 | 77.8 | 18 | 18.2 |
| 23-taxon | 26 | Cmacu1 + Cmacu20 + Cmacu21 + Cmacu23 + Cmacu24-25 + Cmacu25-26 + CMC4 + CMM10 + CMM4 + CMM8 + CMM9 | 100/100 | 6.3 | 9.1 | 2.8 | 81.8 | 286 | 30.8 |
| 23-taxon | 27 | CB1 + Cmacu19 + Cmacu2 + Cmacu22 + Cmacu23-24 + CMC1 + CMM5 + CMM7 + JNC1 | 99.9/99 | 5.6 | 6.9 | 3.8 | 83.7 | 319 | 18.1 |
| 23-taxon | 28 | CB1 + Cmacu19 + Cmacu2 + Cmacu22 + CMC1 + CMM5 + CMM7 | 57.9/70 | 2.6 | 8.7 | 3.6 | 85.1 | 416 | 35.5 |
| 23-taxon | 29 | Cmacu19 + Cmacu2 + Cmacu22 + CMC1 + CMM5 + CMM7 | 96.9/96 | 3.2 | 3.0 | 6.8 | 87.0 | 370 | 24.7 |
| 23-taxon | 30 | Cmacu2 + CMC1 + CMM5 + CMM7 | 48.9/69 | 3.5 | 4.0 | 4.0 | 88.6 | 377 | 32.6 |
| 23-taxon | 31 | Cmacu2 + CMC1 | 100/99 | 8.5 | 4.2 | 4.0 | 83.2 | 871 | 40.8 |
| 23-taxon | 32 | CMM5 + CMM7 | 100/96 | 11.6 | 5.2 | 3.1 | 80.1 | 965 | 31.4 |
| 23-taxon | 33 | Cmacu19 + Cmacu22 | 98.8/99 | 28.6 | 2.9 | 0.0 | 68.6 | 35 | 32.0 |
| 23-taxon | 34 | Cmacu23-24 + JNC1 | 96.2/89 | 20.9 | 2.3 | 0.0 | 76.7 | 43 | 22.6 |
| 23-taxon | 35 | Cmacu16 + CMM1 + CMM3 | 100/100 | 13.1 | 2.6 | 5.3 | 79.0 | 697 | 53.9 |
| 23-taxon | 36 | CMM1 + CMM3 | 100/100 | 18.5 | 10.4 | 13.9 | 57.2 | 731 | 42.4 |
| 23-taxon | 37 | Cmacu20 + Cmacu21 + Cmacu23 + Cmacu24-25 + Cmacu25-26 + CMC4 + CMM8 + CMM9 | 99.9/95 | 0.0 | 0.0 | 0.0 | 100.0 | 19 | 18.3 |
| 23-taxon | 38 | Cmacu21 + CMC4 | 98/64 | 0.0 | 0.0 | 0.0 | 100.0 | 11 | 29.4 |
| 23-taxon | 39 | Cmacu20 + Cmacu23 + Cmacu24-25 + Cmacu25-26 + CMM8 + CMM9 | 99.9/68 | 0.0 | 15.4 | 7.7 | 76.9 | 13 | 16.7 |
| 23-taxon | 40 | Cmacu20 + Cmacu23 + Cmacu25-26 + CMM8 + CMM9 | 78.7/48 | 0.0 | 15.4 | 7.7 | 76.9 | 13 | 10.3 |
| 23-taxon | 41 | Cmacu20 + Cmacu25-26 + CMM8 | 92.5/68 | 11.1 | 11.1 | 0.0 | 77.8 | 9 | 9.1 |
| 23-taxon | 42 | Cmacu20 + CMM8 | 100/100 | 20.0 | 20.0 | 0.0 | 60.0 | 5 | 7.0 |
| 23-taxon | 43 | Cmacu23 + CMM9 | 74.6/54 | 20.0 | 0.0 | 20.0 | 60.0 | 10 | 41.1 |
| 9-taxon | 10* | Cmacu16 + CMM1 + CMM3 | 100/100 | 25.0 | 8.9 | 5.1 | 61.0 | 1714 | 67.3 |
| 9-taxon | 11 | CMM1 + CMM3 | 100/100 | 22.0 | 15.3 | 19.4 | 43.3 | 1415 | 36.6 |
| 9-taxon | 12 | CB1 + Cmacu16 + CMM1 + CMM3 | 100/100 | 10.9 | 7.5 | 7.5 | 74.1 | 2658 | 38.9 |
| 9-taxon | 13 | Cmacu1 + Cmacu2 + CMC1 | 100/100 | 12.0 | 7.4 | 6.7 | 74.0 | 1969 | 34.5 |
| 9-taxon | 14 | Cmacu1 + Cmacu2 | 100/100 | 20.6 | 11.0 | 11.4 | 57.0 | 691 | 43.5 |
| 9-taxon | 15 | CMM5 + CMM7 | 100/100 | 15.1 | 8.6 | 7.8 | 68.5 | 2367 | 36.8 |

BPP did not give a stable delimitation. The 23-taxon analysis, which includes 12 specimens below 10% completeness, merged all three subspecies into one species with posterior probability 1.0 while keeping CB1 and the Jamaican outgroup distinct. In the 9-taxon analysis the three replicate runs disagreed: two favoured three species with the *maculifrons* specimens and CMC1 (*carinata*) merged (P = 0.999 and 0.993), the third three species with CMC1 and the *maculata* specimens merged (P = 0.696; four species, P = 0.304; Fig. S8). No run visited the three-species model favoured by another, so the runs did not mix between models and their posterior probabilities are unreliable. The only result common to all runs was that CB1, a *carinata* specimen, was distinct from the other specimens, which were grouped in varying combinations. A tblastn survey of 48 candidate proteins spanning P450 detoxification, pigmentation, genitalic and patterning pathways found no elevated divergence at any locus relative to the UCE background; within-ortholog divergence was 0-7% with all subspecies intermixed, and abdominal-B was effectively identical (0.00-0.24%) across *carinata*, *maculifrons* and *maculata* despite clear genitalic differences (Appendix S1).

### Mitochondrial divergence marks the peripheral populations

The COI tree recovers the three subspecies as interleaved, as the nuclear data do, but carries geographic information the nuclear data do not (Fig. 2). Within the Puerto Rican Bank and Virgin Islands core, mitotypes are nearly uniform: British Virgin Islands specimens differ by 0-1.7% and St. Thomas specimens by 0.19%, with a core mean of 3.0% and a maximum of 6.8%. The St. Croix and Dominica specimens fall far outside this, forming a deeply divergent sister pair (8.84% between them; UFBoot 100) that is also recovered, weakly, in the ASTER tree (LPP = 0.44) but not in the concatenated analysis. The nearest core individual is 10.6% from St. Croix and 10.8% from Dominica, and the two peripherals are closer to each other (8.84%) than either is to the core - a clean barcode gap. Both are known only by *maculifrons* morphology, with no records of *maculata*, so the morphological and mitochondrial discontinuities coincide.

Mitochondrial divergence in this complex tracks Pleistocene land connection rather than distance and does so as a step (Table 2). Among localities that lay on the emergent Puerto Rican Bank at lowstands, mean divergence from the Puerto Rican mainland is 3.0% for Caja de Muertos (53 km), 3.1% for Vieques (147 km), 3.4% for St. Thomas (203 km), 3.1-3.3% for Tortola, Guana and Virgin Gorda (236-257 km) and 3.1% for Anegada (274 km) - effectively constant over a 5.2-fold range of distance. Across the connectivity boundary, it jumps and then stays flat: St. Croix at 218 km differs by 11.1% and Dominica at 652 km by 11.3%. St. Croix and St. Thomas lie at essentially the same distance from Puerto Rico yet differ from it by 11.1% and 3.4%, and Anegada is farther than St. Croix but less than a third as divergent.

**Table 2.** Mitochondrial (COI) divergence of the island populations of the *C. maculifrons* complex from the Puerto Rican mainland. Divergence is the mean uncorrected p-distance over all pairs of an island specimen and a mainland specimen; distance is the mean great-circle distance over the same pairs. Connected, on the emergent Puerto Rican Bank at Pleistocene lowstands.

| **Locality** | **Connected** | **n** | **Mean distance to PR mainland (km)** | **Mean COI p-distance (%)** | **Range (%)** |
|---|---|---|---|---|---|
| Caja de Muertos | yes | 1 | 53 | 3.0 | 0.5-6.4 |
| Vieques | yes | 1 | 147 | 3.1 | 1.0-6.0 |
| St. Thomas | yes | 2 | 203 | 3.4 | 1.3-6.8 |
| Tortola | yes | 1 | 236 | 3.3 | 1.5-6.4 |
| Guana | yes | 1 | 242 | 3.3 | 1.3-6.4 |
| Virgin Gorda | yes | 1 | 257 | 3.1 | 1.1-6.2 |
| Anegada | yes | 1 | 274 | 3.1 | 1.1-6.2 |
| St. Croix | no | 1 | 218 | 11.1 | 10.6-11.5 |
| Dominica | no | 1 | 652 | 11.3 | 10.8-11.8 |

Stratifying the Mantel tests accordingly reverses the apparent contrast between markers. Across the whole complex, COI gives a significant correlation with geographic distance (r = 0.494, P = 0.019) and the nuclear data do not (r = 0.170, P = 0.100). Within the core alone, the nuclear data show significant isolation by distance (r = 0.260, P = 0.002, n = 20) while the mitochondrial signal vanishes (r = -0.022, P = 0.527, n = 18). Removing the two peripheral individuals collapses the mitochondrial correlation from 0.494 to zero, which a genuine distance-decay gradient would not do (Table S4). The nuclear genome records a continuous gradient of restricted gene flow across the core; the mitochondrial genome records a discontinuity at its edge.

### Divergence times and biogeography

The two runs converged on the same posterior (potential scale reduction factor at most 1.03 for every node age), but effective sample sizes were modest: the summed effective sample size was 186 for the posterior and at least 200 for 21 of the 38 node ages, with a minimum of 79 for the crown of *Neocolpoptera*. The Fulgoroidea root was estimated at 114.7 Ma (95% HPD 67.5-171.9), the Nogodinidae crown at 96.5 Ma (56.3-147.5) and the Colpopterini crown at 72.2 Ma (36.9-117.9), placing the origin of the tribe in the Late Cretaceous and far older than the 15.8 Ma minimum implied by the Dominican amber fossils (Fig. 4). The *C. maculifrons* complex originated at approximately 21 Ma, with all but one of the divergences within it during the Miocene and the shallowest at approximately 4.8 Ma (Fig. 5A; crown age 20.7 Ma, 95% HPD 7.7-36.1).

**Figure 4.**
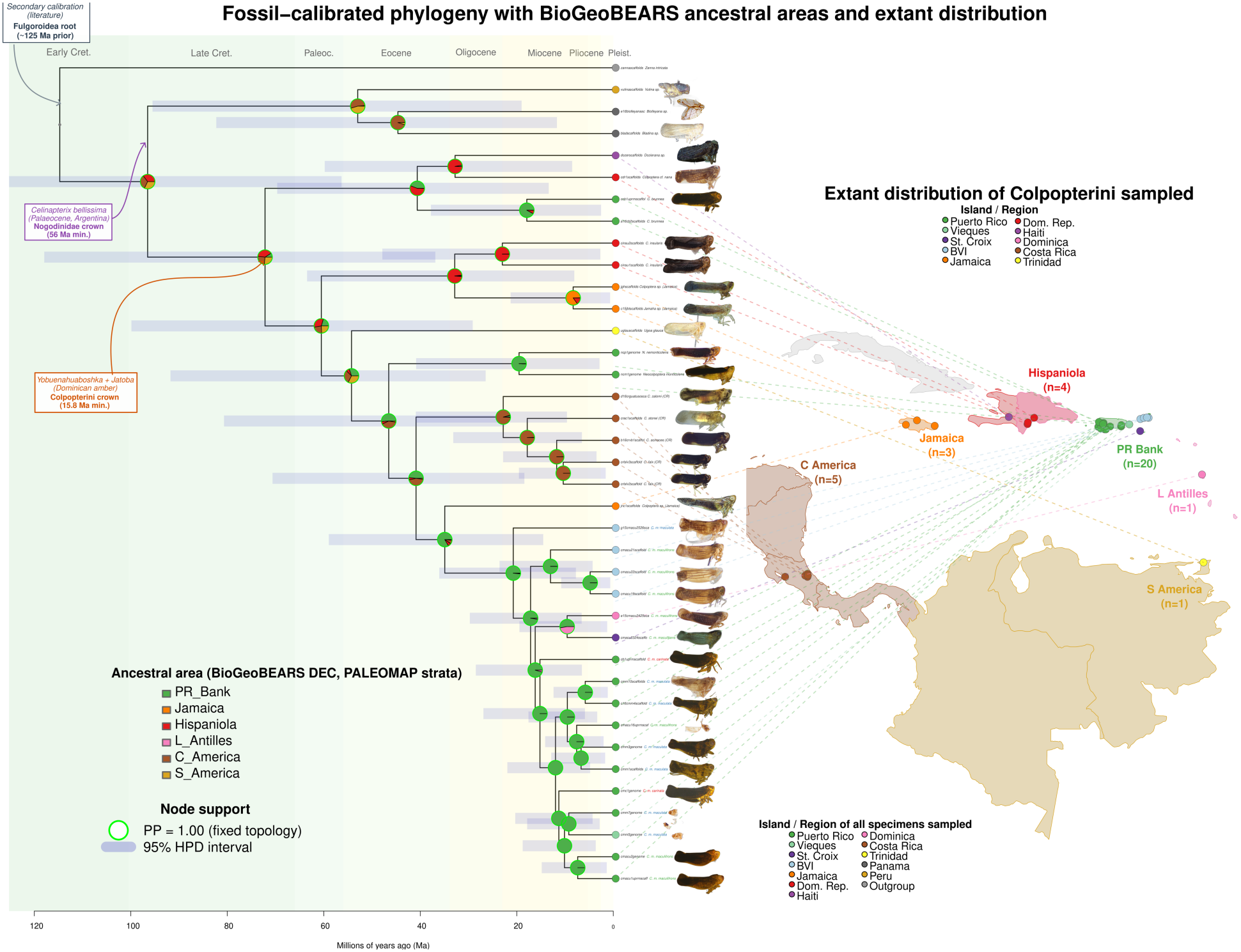
Fossil-calibrated phylogeny of Colpopterini with time-stratified BioGeoBEARS ancestral area reconstruction under the best-supported PALEOMAP time strata (Fig. 6, Table S5) and extant distribution. Left, RevBayes maximum clade credibility tree (two runs of 500,000 generations, UCLN relaxed clock, GTR+G+I, birth-death prior, ASTER topology fixed), with epoch shading, 95% HPD bars on node ages, and pie charts giving DEC ancestral area probabilities over six areas. The three calibrated nodes are marked: the Fulgoroidea root (secondary, ∼125 Ma prior), *Celinapterix bellissima* (Palaeocene, Argentina; Nogodinidae crown, 56 Ma minimum) and *Yobuenahuaboshka rectangialatus* with *Jatoba losbrachi* (Dominican amber; Colpopterini crown, 15.8 Ma minimum). Right, extant distribution of sampled Colpopterini, with dashed lines connecting tips to sampling localities. Root age 114.7 Ma; Colpopterini crown 72.2 Ma.

**Figure 5.**
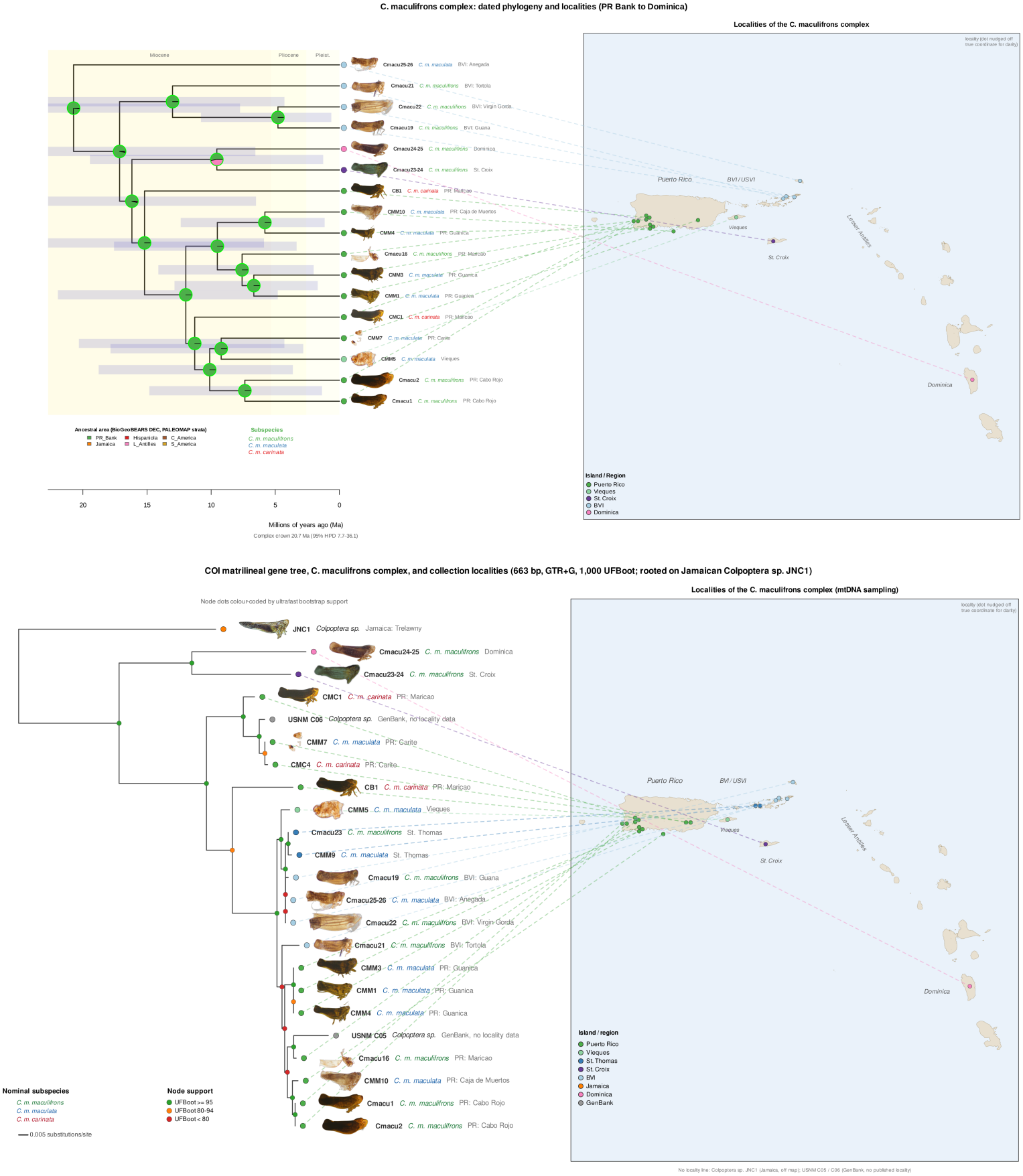
Nuclear and mitochondrial phylogenies of the *Colpoptera maculifrons* complex against the geography of its sampling localities. (A) Chronogram pruned to the 17 complex specimens, with epoch shading, 95% HPD bars and time-stratified DEC ancestral area pies under the PALEOMAP strata (as in Fig. 4); crown age 20.7 Ma (95% HPD 7.7-36.1). (B) Maximum-likelihood COI tree for the same complex (663 bp, GTR+G, 1,000 ultrafast bootstrap replicates), rooted on the Jamaican *Colpoptera* sp. JNC1 and including two USNM GenBank barcodes. In both panels each tip carries a lateral habitus photograph, voucher code, nominal morph (green, *maculifrons*; blue, *maculata*; red, *carinata*) and locality, with dashed lines to the map of the Puerto Rican Bank east to Dominica. Neither marker recovers any nominal subspecies as monophyletic, and both place the peripheral individuals from St. Croix and Dominica outside the variation of the core.

Without geological constraints, model selection preferred DIVALIKE+J (AIC weight 0.699) and all +J models over their counterparts, but reconstructed an island ancestor at 72 Ma (Hispaniola, P = 0.31, or the Puerto Rican Bank, P = 0.29), when the Greater Antilles were largely submerged. Under the IVM99 strata, model selection preferred DEC+J (AIC weight 0.77; DEC 0.13). Under these strata the ancestor of Colpopterini was Central American (P = 0.86 for that single range at 72.2 Ma), as was the root (P = 0.59 at 96.5 Ma; Central plus South America 0.38). In the stochastic maps the islands then received eight independent over-water arrivals that left sampled descendants (73% of maps; otherwise nine or ten): two in Jamaica, three on the Puerto Rican Bank, two in Hispaniola and one in the Lesser Antilles (Fig. S14). Five of them can be dated from the marginal reconstruction, given here as the probability that the island lay in the range of the node concerned: Central America to Hispaniola by approximately 33 Ma (CDR1 + *Dozierana*, P = 0.86); Central America to the Puerto Rican Bank by approximately 21 Ma (crown of the *C. maculifrons* complex, P = 1.0); a second lineage from Central America, *Neocolpoptera*, to the Bank by approximately 20 Ma (P = 1.0, with Central America still in the range at P = 0.41); a lineage reaching Jamaica mostly from Central America (68% of maps; Hispaniola in 22%), whose Jamaican crown, JBT + JGH, dates to approximately 8 Ma (P = 1.0); and the Bank to Dominica by approximately 10 Ma (St. Croix + Dominica, P = 0.73). The Costa Rican clade remained Central American throughout (P ≥ 0.99), and the *C. maculifrons* complex was established on the Bank by 17 Ma (P = 0.97).

The geological scenario strongly affected the fit (Table S5). The PALEOMAP strata fitted far better than the GrANoLA and IVM99 strata (DEC lnL −48.61, −65.89 and −72.28), the ranking was the same under DEC+J, DIVALIKE and DIVALIKE+J, and among the geological scenarios PALEOMAP received essentially all of the weight. Removing the South American corridor left the GrANoLA fit unchanged (lnL −65.92), so its advantage over the IVM99 strata came entirely from earlier island availability. No scenario fitted as well as the reference without time strata (lnL −41.05). The preference for early island availability traces to three island lineages whose stems predate 35 Ma: *Neocolpoptera* (46.5 Ma), *C. brunnea* (40.6 Ma) and the Hispaniolan CDR1 + *Dozierana* clade (40.6 Ma); the stem of the Jamaican JNC1 is only slightly younger (34.9 Ma).

Figure 6 contrasts the lineage histories implied by the two best-supported scenarios. Each column is an age, each block the mean number of lineages with a given range at that age across the stochastic maps, and each ribbon the lineages passing from one age to the next; a ribbon that keeps its colour represents lineages diversifying within an area, a change of colour a dispersal, and blended colours lineages occupying several areas at once. Under the PALEOMAP strata (Fig. 6A) the root lineage occupied Central America, Hispaniola and South America together (P = 0.59 at 96.5 Ma), and this shared range had largely broken up by 60 Ma, so that in 74% of maps neither Hispaniolan lineage arose from an independent arrival: the lineage of *C. insularis* was separated from the mainland by vicariance at 60.5 Ma (60% of maps), and that of *Dozierana* and *C.* cf. *nana* CDR1 by subset division at the crown of the tribe, 72.2 Ma (65% of maps); the Puerto Rican Bank was reached from Hispaniola (median 55 Ma) or by expansion of the shared range itself (median 70 Ma), Jamaica from Hispaniola and the Puerto Rican Bank (medians 25 and 22 Ma), and the Lesser Antilles from the Puerto Rican Bank (median 13 Ma). Under the GrANoLA strata (Fig. 6B) the tribe remained Central American (P = 0.66 at 72.2 Ma) until Hispaniola and the Puerto Rican Bank were reached from Central America at about 37–39 Ma (medians 39.4 and 37.4 Ma), with a smaller South American contribution to the Bank along the corridor (0.52 arrivals per map). The number of independent arrivals that left sampled descendants was eight in most maps under the GrANoLA and IVM99 strata (94% and 73%; otherwise nine or ten): two for Jamaica, three for the Puerto Rican Bank, two for Hispaniola and one for the Lesser Antilles. Under PALEOMAP it was five (80% of maps; otherwise six or seven): two for Jamaica, two for the Bank (one in 16% of maps), one for the Lesser Antilles and, in 74% of maps, none for Hispaniola. In all three scenarios the Lesser Antilles were reached once, from the Puerto Rican Bank (Table 3; Figs S14–S17).

**Figure 6.**
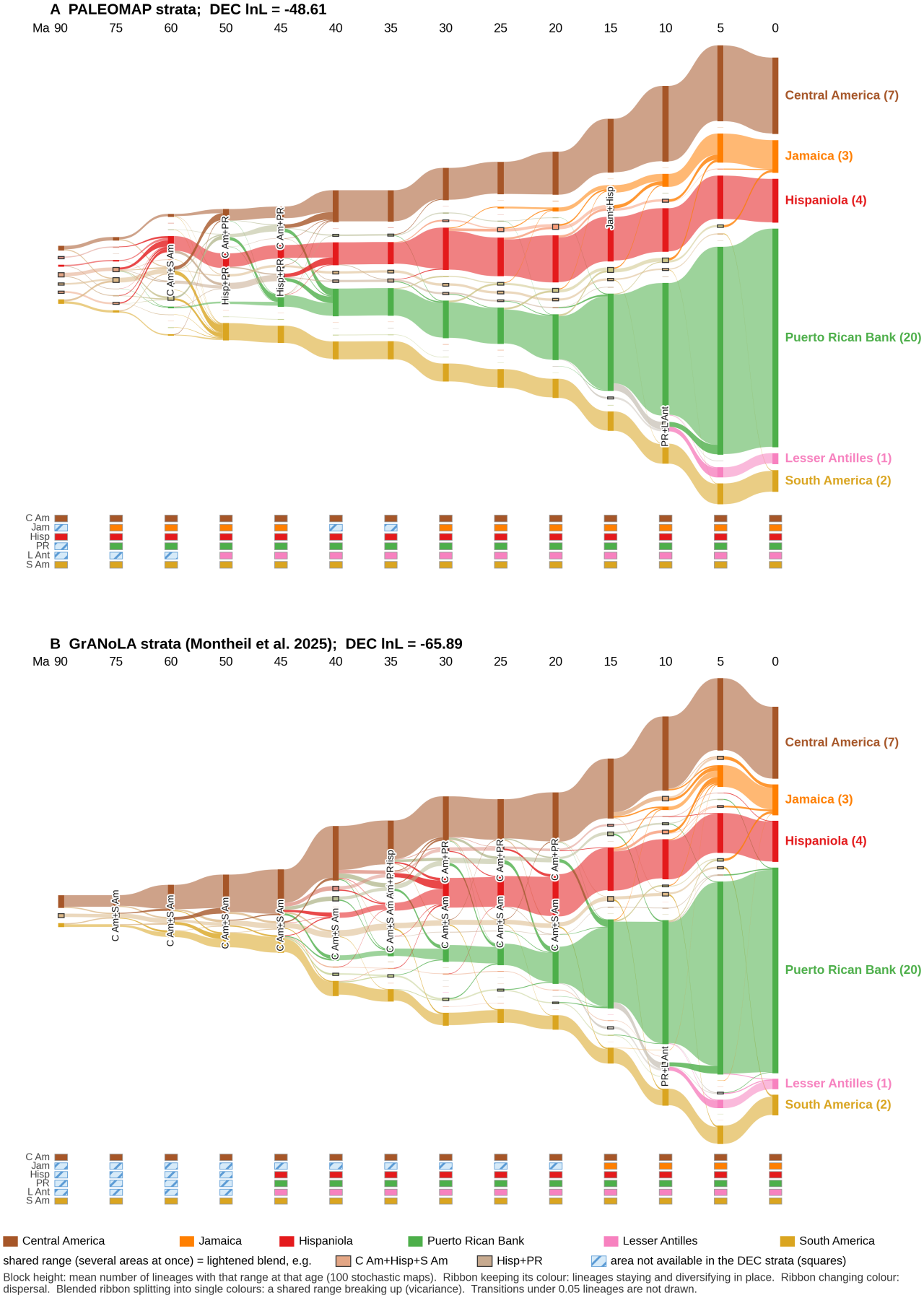
Lineage histories of Colpopterini under the two best-supported geological scenarios, from 100 biogeographical stochastic maps of the time-stratified DEC analysis. (A) PALEOMAP strata, with island availability from the palaeo-elevation models of Scotese & Wright (2018) (DEC lnL −48.61); (B) GrANoLA strata after Montheil et al. (2025) (lnL −65.89). Columns are ages (Ma); each block is the mean number of lineages with a given range at that age and each ribbon the lineages passing from one age to the next, tapered from ancestral to descendant lineages. Ribbons keeping their colour are lineages diversifying within an area; a change of colour is a dispersal; lightened blends of the area colours, outlined, mark lineages occupying several areas at once (shared ranges), which split when the range breaks up. Squares below each column show which areas the time strata allow at that age (hatched blue, not available). Transitions of fewer than 0.05 lineages are not drawn. The IVM99 strata are shown in Fig. S14.

**Table 3.** Origin of the sampled lineages of each island area under the three time-stratified DEC analyses (PALEOMAP, GrANoLA and IVM99 strata; Table S5), from 100 biogeographical stochastic maps each. Independent arrivals are range expansions that founded the sampled lineages of an island, given as the modal number per map with the percentage of maps showing it. Sources are the ranges occupied by the lineages when they dispersed, as the mean number of arrivals per map with the median age (Ma); a widespread range spans an island and the mainland (under PALEOMAP mostly the shared Central America–Hispaniola–South America range), and sources contributing fewer than 0.05 arrivals per map are pooled as other. Inherited lineages occupied the island from the ancestral range onward and were separated from the mainland by vicariance (the sister lineage kept the mainland part of the range) or subset sympatry (the sister kept the whole range); they occur only for Hispaniola under PALEOMAP. Ages of individual events can differ from the route medians in Figs S15–S17, which include dispersals that left no sampled descendants.

| **Island** | **Strata** | **Independent arrivals per map, mode (% of maps)** | **Sources of arrivals: mean per map (median age, Ma)** | **Lineages inherited from the ancestral range: separating event (% of maps, median age, mainland separated from)** |
|---|---|---|---|---|
| Jamaica | PALEOMAP | 2 (100%) | Hispaniola 1.01 (24.6); PR Bank 0.89 (22.1); C. America 0.07 (22.2); other 0.03 | – |
|  | GrANoLA | 2 (99%) | C. America 0.77 (11.3); Hispaniola 0.52 (11.9); PR Bank 0.44 (11.2); widespread range 0.12 (13.4); S. America 0.11 (10.1); other 0.05 | – |
|  | IVM99 | 2 (100%) | C. America 1.54 (11.8); Hispaniola 0.24 (13.0); widespread range 0.09 (12.6); C. + S. America 0.05 (12.7); S. America 0.05 (10.5); other 0.03 | – |
| Puerto Rican Bank | PALEOMAP | 2 (77%) | Hispaniola 0.98 (55.2); widespread range 0.62 (70.1); C. America 0.23 (51.0); C. + S. America 0.05 (54.7); other 0.03 | – |
|  | GrANoLA | 3 (99%) | C. America 1.96 (37.4); S. America 0.52 (39.4); widespread range 0.20 (41.2); Hispaniola 0.16 (29.4); C. + S. America 0.14 (38.5); other 0.03 | – |
|  | IVM99 | 3 (96%) | C. America 2.87 (28.8); S. America 0.11 (30.6); other 0.06 | – |
| **Island** | **Strata** | **Independent arrivals per map, mode (% of maps)** | **Sources of arrivals: mean per map (median age, Ma)** | **Lineages inherited from the ancestral range: separating event (% of maps, median age, mainland separated from)** |
| Hispaniola | PALEOMAP | 0 (74%) | PR Bank 0.18 (52.7); C. + S. America 0.06 (79.7); other 0.07 | *C. insularis: inherited in 85% of maps; vicariance 60% (60.5 Ma, from C. + S. America); subset sympatry 23% (60.5 Ma, from C. + S. America)*<br>*Dozierana + C. cf. nana CDR1: inherited in 80% of maps; subset sympatry 65% (72.2 Ma, from C. + S. America); vicariance 13% (96.5 Ma, from C. + S. America)* |
|  | GrANoLA | 2 (96%) | C. America 1.37 (39.4); S. America 0.29 (40.4); widespread range 0.16 (41.0); PR Bank 0.12 (36.7); C. + S. America 0.09 (41.6); other 0.01 | – |
|  | IVM99 | 2 (76%) | C. America 2.07 (33.0); C. + S. America 0.09 (34.2); S. America 0.07 (34.1); other 0.01 | – |
| Lesser Antilles | PALEOMAP | 1 (100%) | PR Bank 1.00 (12.8) | – |
|  | GrANoLA | 1 (100%) | PR Bank 1.00 (12.5) | – |
|  | IVM99 | 1 (100%) | PR Bank 0.97 (11.6); other 0.03 | – |
| All islands | PALEOMAP | 5 (80%) | other islands 4.07 (24.0); widespread range 0.68 (69.6); mainland 0.47 (51.1) | 1.51 per map (Hispaniola) |
|  | GrANoLA | 8 (94%) | mainland 5.27 (36.8); other islands 2.31 (12.5); widespread range 0.48 (38.5) | – |
|  | IVM99 | 8 (73%) | mainland 6.87 (27.7); other islands 1.26 (11.8); widespread range 0.15 (14.3) | – |

### Tegmen shape is conserved except in a few lineages

The first two principal components explained 43.4% and 32.8% of the variation in tegmen shape (Fig. 7). PC1 runs from the narrow, pointed apex of *Colpoptera* sp. JNC1 to the broad, rounded apex of *Ugoa glauca*, and its change is concentrated in the apical third of the tegmen (Fig. 7A). PC2 largely separates the falcate tegmina of the *C. maculifrons* complex, which have a broad base and an upturned dorsal apical corner, from the other taxa (with one exception, *C. m. carinata* CMC1), with *Colpoptera* cf. *nana* (CDR1), JGH and *Neocolpoptera monticolens* at the opposite extreme. Shape carried clear phylogenetic signal (Kmult = 0.61, P = 0.001; first six principal components, 0.63), as did the outline descriptors (0.83, P = 0.001), while the colour pattern of the tegmen carried less (0.37, P = 0.014; Table S6). Along the outline, signal was strongest at the dorsal apical corner (semilandmark Kmult up to 0.94) and absent only from the basal part of the ventral margin; 88 of the 99 semilandmarks retained significant signal after correction (Fig. 7B).

**Figure 7.**
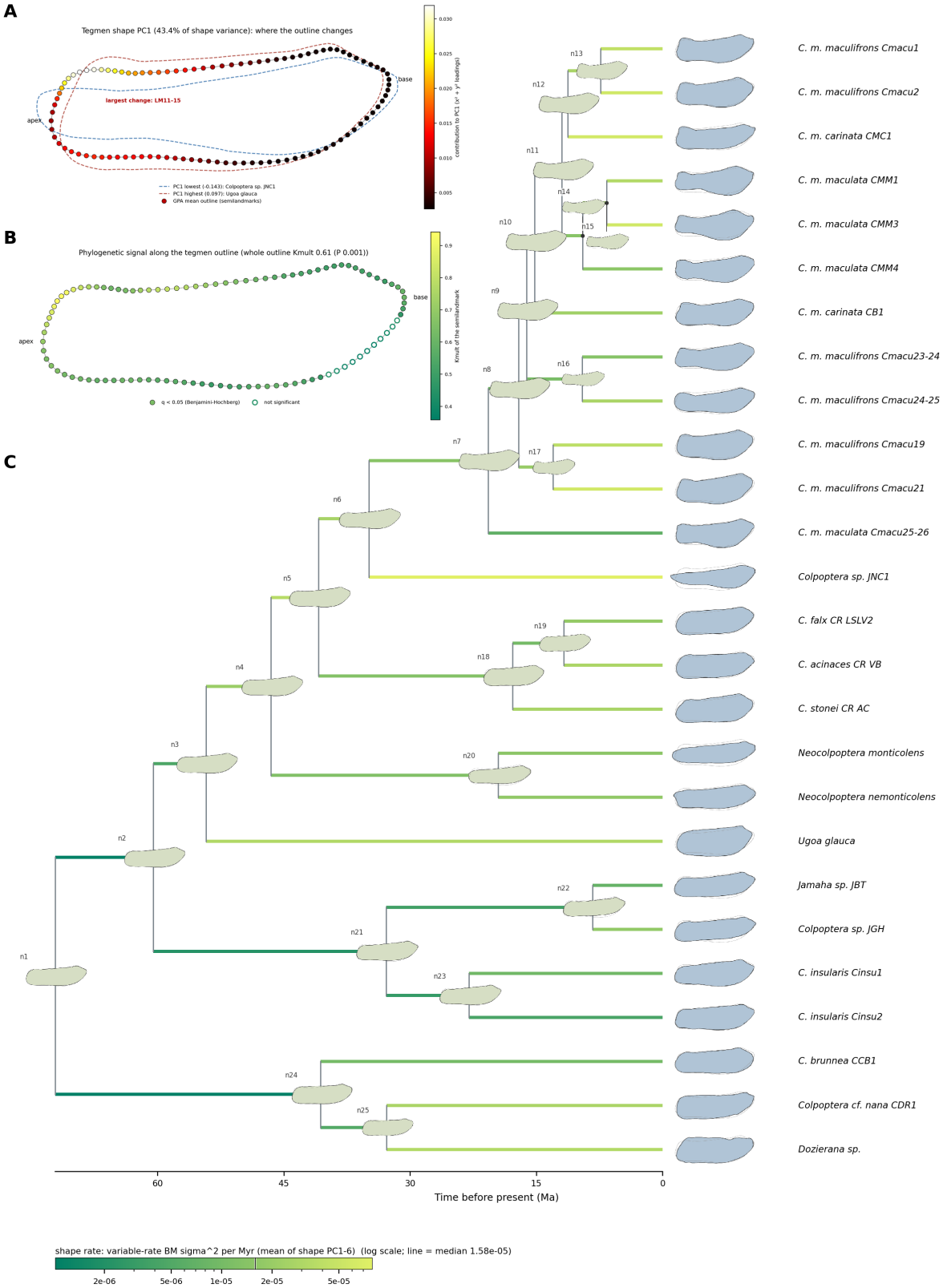
Evolution of tegmen shape in Colpopterini. (A) Shape PC1 (43% of the variance) on the mean outline, each semilandmark coloured by its contribution to PC1, with the outlines at the lowest (*Colpoptera* sp. JNC1) and highest (*Ugoa glauca*) scores. (B) Phylogenetic signal (Kmult, 999 permutations) of each semilandmark; filled circles, significant after Benjamini-Hochberg correction. (C) Dated phylogeny (RevBayes maximum clade credibility tree pruned to the 26 photographed specimens; time in Ma) with the maximum-likelihood ancestral outline of the tegmen under Brownian motion at each internal node (green) and each specimen’s Procrustes-aligned outline at its tip (blue; the grey line in each outline is the mean shape). Branches are coloured by the rate of shape change under variable-rate Brownian motion (sigma^2^ per Myr, mean of shape PC1-6; log scale, median marked). All outlines show the tegmen nearest the camera as in a lateral view with the head to the right, as in the other figures (apex left, base right, dorsal margin up); mirror-image outlines were reflected. The outlines of *C. acinaces* (CR_VB) and *C. falx* (CR_LSLV2) are from photographs of their holotypes; all others are from the sequenced voucher specimens. Shape analyses in Descriptron v2.8.8.

Which model fitted best differed among the axes of shape (Table S6). For PC1, Brownian motion was the best of the nine models fitted (Akaike weight 0.39), and no regime model improved on it: SURFACE placed a shared regime on JNC1 and *Neocolpoptera* but was 2.0 AICc units worse than BM, and a separate optimum or rate for the *C. maculifrons* complex was 6.5 and 2.6 units worse. The fastest change in PC1 lay on the stems leading to the *C. maculifrons* complex: those of the clade of the Costa Rican *Colpoptera*, JNC1 and the complex (11.2 times the median branch rate), of JNC1 and the complex (7.0 times) and of the clade that adds *Neocolpoptera* (6.5 times; Fig. 7C); with JNC1, the most extreme specimen, removed, the first and the last remained the two fastest internal branches (11.8 and 7.3 times). PC2 departed from Brownian motion. A single-optimum OU model fitted it better than BM (by 3.4 AICc units); SURFACE inferred a single shift, in the *C. m. maculata* pair CMM1 + CMM3 (2.3 units better than BM); and a separate optimum for the complex was 7.6 units better than BM, with a half-life of 4.5 Myr, short against the 72 Myr depth of the tree. The best model for PC2, however, was one mean for the complex and one for all other taxa, without phylogenetic structure (Akaike weight 0.73; 10.2 units better than BM). Of the remaining axes, which together account for 19% of the shape variation, PC3 was best fitted by OU (Akaike weight 0.48) and PC4 to PC6 by white noise (Akaike weights 0.49-0.63).

The clades of the dated tree differed in tegmen shape (Table S6F). Across the six clades represented by at least two tegmina, clade explained half of the variation in outline shape (PERMANOVA R² = 0.50, P = 0.0001; outline descriptors, 0.69, P = 0.0001; colour pattern, 0.31, P = 0.013), and a left-out tegmen was assigned to its own clade in 19 of 24 cases (79%, 95% CI 60-91%; 17% by chance). All tegmina of *Neocolpoptera*, *C. insularis* and the Jamaican lineage of *Jamaha* sp. JBT and JGH were assigned correctly, as were 11 of the 12 of the *C. maculifrons* complex and two of the three Costa Rican species, but none of those of *C. brunnea*, *C.* cf. *nana* and *Dozierana* sp. The complex differed from the Costa Rican species, the *Jamaha* lineage and *Neocolpoptera* at the smallest P attainable with these sample sizes (P = 0.011; q = 0.055 across the 15 pairs); the other pairs, with two or three tegmina each, could not reach significance (Table S6G). Against all other tegmina, only the complex differed after correction (R² = 0.17, P = 0.002, q = 0.010), and *Neocolpoptera* nominally (P = 0.022, q = 0.065); *C. insularis*, although its two tegmina were each assigned to the other, did not differ from the rest (P = 0.76; Fig. S18). The tegmina of *C. insularis* are the closest of all to the mean shape (Procrustes distance 0.040 and 0.043, against a median of 0.068), those of the Costa Rican species lie near it (0.066-0.075), and *C. insularis* is nearest in shape to the Costa Rican clade, from which it did not differ (R² = 0.36, P = 0.30). Grouping JGH with *C. insularis*, as in the concatenated tree, gave the same result (R² = 0.45, P = 0.0002; 18 of 23 assigned correctly), and with both groupings available JGH was nearest to JBT. No clade differed from all other taxa more than expected under Brownian motion on the dated tree (phylogenetic generalised least squares, P = 0.38-0.98). The tegmen of JNC2, which is not in the dated tree, places it with *Jamaha* (27 tegmina; Table S6H; Fig. S19). With JNC2 grouped with *Jamaha* sp. JBT and JGH, as in the ASTER tree, clade explained 52% of the variation in outline shape (PERMANOVA P = 0.0001), and 20 of 25 tegmina, JNC2 among them, were assigned to their own clade (80%); with JNC2 grouped with *C. insularis* instead, as in the concatenated tree, JNC2 was still assigned to *Jamaha* (R² = 0.48; 19 of 25 assigned correctly). With JNC2 included, all three tegmina of the *Jamaha* lineage were assigned back to it, and the lineage was nominally distinct from all other tegmina (R² = 0.10, P = 0.034), as was *Neocolpoptera* (P = 0.023), although neither passed correction across the six clades (q = 0.068 for both); the *C. maculifrons* complex remained distinct (R² = 0.18, P = 0.001, q = 0.006), and *C. insularis* again did not differ from the rest (P = 0.78). In this analysis the first two components explained 41.2% and 34.6% of the variation in shape.

## Discussion

### *Colpoptera* is not a clade

The most consequential result here is not about the *C. maculifrons* complex but about the genus that contains it. Two independent nuclear analyses and an independently inherited mitochondrial marker agree that species currently assigned to *Colpoptera* do not form a clade, and that four other genera of the tribe are nested among them (Figs 1, 2). The pattern is not marginal. Each of the four *Colpoptera* positions is strongly supported in the concatenated analysis, and the intervening genera are not doubtful attributions: *Ugoa*, a distinctive genus probably of mainland South America, is represented by its type species, *U. glauca* Fennah, 1945, while *Dozierana* is monotypic, erected by Gnezdilov (2018) for *Thionia gibbicollis* Dozier, 1931, the sequenced specimen therefore being *D. gibbicollis* (Dozier, 1931). Their placement among *Colpoptera* cannot be explained by misidentification, and the concordance of the mitochondrial tree rules out an artefact of nuclear gene tree conflict.

Which clade should retain the name *Colpoptera* cannot be settled here, because the type species, *C. sinuata* Burmeister, 1835 (from Mexico; type in the Museum für Naturkunde Berlin), could not be examined for this study. Resolving the generic limits of Colpopterini will require it, and we therefore describe no new genera and propose no new combinations. What the data do establish is where the boundaries fall, and that is already enough to change how new material should be treated.

The Jamaican fauna is the clearest case. It is not one lineage but two. JBT and JNEW1 belong to *Jamaha* Gnezdilov & O’Brien, 2008, sister to the holotype barcode of *J. playa* in the mitochondrial tree and the only genus of Nogodinidae so far recorded from the island, and JNC1 sits with the *C. maculifrons* complex and the Costa Rican species. JGH and JNC2 fall in a clade with *Jamaha* and the Hispaniolan *C. insularis* that every analysis recovers (100/100; LPP 0.84; mitochondrial UFBoot 99), but the trees differ on their place within it. The ASTER tree, on whose topology the chronogram was dated, joins them with JBT (LPP 0.60 and 0.43; JBT with JGH 0.53 when re-estimated without JNC2); the concatenated tree joins JGH and JNC2 (100/83) and places them with *C. insularis* (83/77); and the mitochondrial tree divides them, JGH with *Jamaha* (52) and JNC2 with *C. insularis* (49). The molecular data narrow the question without settling it. JNC2 retained only 28 loci once human sequences were removed, and on them it is rejected as the sister of *C. insularis* whichever backbone is fixed (AU P < 0.0001), but its position elsewhere in the clade cannot be resolved; on the concatenated backbone it simply follows JGH. The tegmen points one way. Tegmen shape carries phylogenetic signal (Kmult = 0.61), and the tegmina of JGH and JNC2 resemble that of JBT more than those of *C. insularis*: all three were assigned back to their lineage, and JNC2 was assigned to it even when grouped with *C. insularis* (Table S6H; Fig. S19). That resemblance most plausibly reflects shared ancestry, and it agrees with the ASTER topology. We therefore regard JGH and JNC2 as undescribed species of *Jamaha*, and *C. insularis*, separated from them for about 33 Myr (95% HPD 8.1-63.5), as a lineage of its own. The specimen recorded in our voucher series as *Neocolpoptera* sp. (JGH) is therefore not referable to that genus, which is confined to Puerto Rico, the Virgin Islands and Dominica and forms a well-supported clade well separated from the Jamaican lineages.

This matters because the tribe is under active description. Eleven species and two genera have been described since 2023 (our count), and each was placed by external morphology into a genus whose reciprocal limits had never been tested. Our results indicate that at least some of those placements cannot be right, not because the species are misidentified but because the receiving genus is not a clade. The practical recommendation is that new Colpopterini be described with explicit reference to the molecular framework presented here, and that generic transfers wait on sequencing of or thorough photographic digital microscopy examination of *C. sinuata*.

The same caution applies one rank up. The ASTER topology places *Vutina* sister to a clade of *Bladina* and *Biolleyana*, which renders Nogodinini paraphyletic and obliged us to drop a planned fossil calibration on its stem. Support for that arrangement is weak, and our outgroup sampling is thin, so we do not propose any change to the classification of Nogodinidae. We note it because it affects the calibration and because it suggests that instability in this family is not confined to Colpopterini.

### Tegmen shape tracks the phylogeny, with few departures

New Colpopterini have been placed in genera on external morphology, and the outline of the tegmen is far from uninformative for that purpose. It carries clear phylogenetic signal, and its main axis of variation evolves as Brownian motion predicts (Fig. 7; Table S6). The departures are few and identifiable. On the second axis the *C. maculifrons* complex, with its falcate tegmen, differs from all other taxa, best described by a mean of its own, with a separate optimum close behind; lineages appear to reach that optimum quickly (half-life 4.5 Myr), so their position on this axis retains little of their ancestry. The fastest change on the main axis lies on the stems leading to that complex, the narrow, pointed apex of JNC1 is the largest single departure, and the lowest rates lie on the deep branches of the tree and in the Hispaniolan *C. insularis*.

Two of these results bear directly on the generic problem. The falcate form characterises the *C. maculifrons* complex as the molecular data delimit it, so tegmen shape can diagnose groups at that level. On the other hand, SURFACE grouped JNC1 with *Neocolpoptera* in a shared regime of the main shape axis, although that model was not preferred over Brownian motion, and on the second axis unrelated lineages, *Colpoptera* cf. *nana* (CDR1), JGH, *Neocolpoptera monticolens* and *C. acinaces*, share the extreme opposite to the complex. A genus diagnosed on the outline of the tegmen alone could therefore unite unrelated lineages, which may be one reason why *Colpoptera*, as currently circumscribed, is not a clade.

Tegmen shape is therefore best used with, not instead of, the existing characters and the molecular trees, and the UCE and mitochondrial trees largely agree on the clades in question. Within that framework it already does useful work (Table S6F; Fig. S18), provided two properties are kept apart: whether a clade is recognisable, so that a tegmen left out of the analysis is assigned back to it, and whether it is distinctive, its tegmina differing in shape from all others. Most clades are recognisable. The tegmina of *Neocolpoptera*, *C. insularis* and the Jamaican lineage of *Jamaha* sp. JBT and JGH were all assigned back, as were all but one of the *C. maculifrons* complex and two of the three Costa Rican species. Distinctiveness is harder to show with two or three tegmina per clade: only the complex, with twelve, passes after correction, with *Neocolpoptera* close behind, and for the smaller clades recognisable but not yet demonstrably distinctive is the fair description. The most divergent outlines belong to lineages that also stand apart in the trees, JNC1, separated from the complex for about 35 Myr, *Neocolpoptera* and *Ugoa*. Shape also shows where it would mislead on its own. The tegmina of *C. insularis* and of the Costa Rican species are similar, not because they converged but because both stay close to the average outline of the tribe, and yet the two clades are far apart in the trees, the Costa Rican clade being nested among Antillean lineages; a genus drawn on that resemblance would not be a clade. Conversely, the tegmina of *C. brunnea*, *C.* cf. *nana* and *Dozierana* sp. differ from one another, although the three form a clade some 41 Myr old, old enough to hold more than one genus (see below).

These conclusions rest on 26 specimens (27 for the placement of JNC2), one per lineage, and several caveats apply. With one specimen per tip, the terminal branches combine evolutionary change with individual variation, sex and photographic pose, and variation within species could not be estimated. The outlines come from lateral profile photographs of a tegmen, taken of pinned and ethanol-preserved material under different set-ups, so they are projections rather than flattened wings. The *C. maculifrons* complex was contrasted with the other taxa partly because its falcate tegmen is recognisable in the same outlines that the models analyse, so its distinct mean or optimum on PC2 is in part built into the test, although the complex itself is delimited by the molecular data. The branch rates are descriptive and conditional on the maximum clade credibility tree, without its uncertainty. Two Costa Rican species, *C. acinaces* and *C. falx*, are represented by photographs of their holotypes rather than of the sequenced specimens, and eight of the 34 ingroup tips, as well as the type species, *C. sinuata*, lack a usable tegmen. The next step is more complete taxon sampling: the type species, the Colpopterini described since 2023 and further mainland species, with several specimens of each species and of both sexes, dissected, and flattened tegmina photographed in a standard orientation. That would separate variation within species from divergence between lineages and test whether the shifts found here mark generic boundaries. Nonetheless, our results show that tegmen shape is a useful and phylogenetically informative character (Kmult = 0.61, P = 0.001), diagnostic where it is distinctive, as in the falcate tegmen of the *C. maculifrons* complex, but best combined with other characters for generic placement, because similar outlines occur in unrelated lineages.

### The trinomials describe morphs, not geographic races

Subspecies are, by definition, geographic segments of a species: allopatric or parapatric populations diagnosable by their distribution (Mayr, 1942). The *C. maculifrons* trinomials fail that definition on the collection data alone, before any tree is consulted. Three of our localities are morphologically mixed, with two morphs taken at the same site at Maricao, at Carite and on St. Thomas, and collection records show both the *maculifrons* and *maculata* morphologies throughout the Puerto Rican Bank and the Virgin Islands. Morphs that co-occur cannot be geographic races.

The molecular data agrees from an independent direction. No subspecies is monophyletic in any analysis of either marker, and the nuclear genome carries no signal of morph membership at all: two of the three morph comparisons return negative Hudson’s FST, the third is near zero, and the single locality comparison is threefold larger than the mean morph value. At Maricao two individuals of the same morph differ at 30.2% of shared SNPs while a *carinata* and a *maculifrons* individual from that site differ at 28.8%. Geography structures the nuclear variation; morphology does not. This is the pattern Zink (2004) documented across avian subspecies, and it has the same implication: the trinomials record phenotypic variation that a competent taxonomist could see, but not lineages.

That the morphs appear scattered across the tree rather than merely unresolved is expected rather than surprising. Internal branches within the complex are very short in coalescent units, gene concordance factors are low, and the two discordant topologies are balanced at all but one branch, which is the signature of incomplete lineage sorting rather than introgression; the exception, the Cmacu16 + CMM1 + CMM3 lineage in the 9-taxon analysis, allows limited gene flow there but cannot explain the scattering of the morphs across the tree. Under those conditions, a single ancestral polymorphism sorting discordantly among lineages produces the appearance of repeated evolution - hemiplasy rather than homoplasy (Avise & Robinson, 2008; Guerrero & Hahn, 2018; Hibbins et al., 2020). Our estimates put hemiplasy risk near 30 for this dataset (Appendix S1), so the polyphyletic distribution of the morphs requires no adaptive explanation.

Two caveats bound that inference. Gene concordance factors within the complex fall below the floor expected under pure incomplete lineage sorting, indicating that gene tree estimation error from short UCE loci contributes to the discordance and that the hemiplasy estimate is an upper bound. More importantly, the multispecies coalescent assumes each tip is a separate panmictic species, whereas our tips are individuals from what the population-genetic results indicate is effectively one interbreeding population. Under that violation, the fitted branch lengths do not estimate population divergences, and quantities derived from them are not meaningful as checks on the dating. We use them only for the relative shortness of internal branches, which is what governs hemiplasy risk and is unaffected by the absolute timescale.

That the morphological differences are not accompanied by coding-sequence divergence points to regulatory variation as the substrate (Carroll, 2008). A survey of 48 candidate proteins spanning pigmentation, genitalic, patterning and detoxification pathways found no divergence attributable to morph, with abdominal-B effectively identical across all three despite clear genitalic differences (Appendix S1). Discrete, heritable polymorphisms of exactly this kind are well documented within single insect populations and are governed by cis-regulatory or supergene variation - in *Heliconius numata* (Cramer) (Joron et al., 2011), *Papilio polytes* L. (Kunte et al., 2014), *Harmonia axyridis* (Pallas) (Ando et al., 2018; Gautier et al., 2018), *Biston betularia* L. (van’t Hof et al., 2016) and, in a delphacid, *Nilaparvata lugens* (Stål) (Xu et al., 2015). Several were described under formal trinomials before being recognised as intraspecific variation. We accordingly treat *maculifrons*, *maculata* and *carinata* as morphs of a single polymorphic species and regard the trinomial arrangement as unsupported, while deferring the formal synonymy to a revision that can examine the type material.

### The peripheral populations are a different problem

Two populations do not fit that account. St. Croix and Dominica are known only from *maculifrons* morphology, and both fall entirely outside the mitochondrial variation of the core: the nearest core individual is 10.6% and 10.8% distant, respectively, against a core mean of 3.0% and maximum of 6.8%. The morphological and mitochondrial discontinuities coincide, and both separate these two populations from a polymorphic core rather than separating the three named morphs from one another.

The explanation is geological rather than ecological. At Pleistocene lowstands, with sea level 120-130 m below present (Lambeck et al., 2014), Puerto Rico, Vieques, Caja de Muertos, St. Thomas, Tortola, Virgin Gorda and Anegada formed one emergent landmass. St. Croix lies close to that bank but is separated from it by the Anegada Passage and the Virgin Islands Basin and was never joined to it (Liu & Wang, 2015), and Dominica, on the Lesser Antillean arc, was never joined to any of them. Mitochondrial divergence partitions the complex exactly along that boundary and does so as a step: flat at 3.0-3.4% across a 5.2-fold range of distance among bank islands, then more than threefold higher and flat again beyond it. St. Croix and St. Thomas sit at essentially the same distance from Puerto Rico and differ from it by 11.1% and 3.4%. Connectivity, not distance, is the predictor.

This explains why the two markers appeared to disagree. A Mantel test fits a slope to what is here a step, so the mitochondrial correlation across the whole complex is generated by two individuals rather than distance decay, and it collapses to zero when they are removed. The nuclear gradient within the core was masked in the unstratified test for the same reason. The markers are not measuring the same thing at different resolutions: the nuclear genome records restricted but ongoing gene flow across the core, the mitochondrial genome a discontinuity at its edge. That St. Croix and Dominica are strongly divergent in mitochondrial but not nuclear markers is expected from the fourfold smaller effective population size of mtDNA and its correspondingly faster sorting (Birky et al., 1989; Moore, 1995): isolation has been long enough for matrilines to sort, not yet long enough for the biparental genome to follow. Neither population resolves as a separate ancestry cluster at any value of K.

We therefore interpret the complex as two entities of different kinds - a polymorphic, geographically structured core for which the trinomials are unsupported, and peripheral populations on never-connected islands that are diverging. On present evidence, Dominica is the stronger candidate for recognition as a distinct species, being morphologically distinguishable from all other members of the complex as well as mitochondrially divergent. We formalize neither, for three reasons: each peripheral population is represented by a single specimen, the Dominica voucher was collected in 1940, and the mutual distance between the two peripherals (8.84%) itself exceeds the core maximum (6.8%), so their pairing may reflect shared long branches rather than close relationship. Sampling of the intervening Lesser Antilles is required, and yields a directly falsifiable prediction: any population on a bank island should differ from Puerto Rico by about 3% (3.0-3.4% here) irrespective of distance, and any population on a never-connected island should show the threefold step irrespective of proximity.

### Caribbean Colpopterini were assembled from repeated independent arrivals

No island fauna sampled here is a single radiation. Puerto Rican taxa fall into three or more distantly related clades and Jamaican and Hispaniolan taxa into at least two each, and the pattern held in every analysis, across two topologies and two codings of St. Croix. How these clades arose, however, depends on the island history assumed. Under the IVM99 strata the reconstruction implied a Central American ancestor (P = 0.86) and eight to ten independent over-water arrivals, each following the emergence of the island concerned, but that timing was imposed by the strata themselves, and arrivals cluster soon after each island becomes available. Allowing earlier island land improved the fit in both alternative scenarios, and the best-supported one, built on PALEOMAP, replaces the Central American origin with a Late Cretaceous ancestor shared by Central America, Hispaniola and South America whose range broke up, followed by dispersal from Hispaniola to the Puerto Rican Bank and Jamaica. Such a history recalls the Late Cretaceous vicariance model of Rosen (1975), also invoked for Caribbean leafhoppers (Felix & Mejdalani, 2011), whereas the GrANoLA scenario, the better constrained geologically of the two, implies dispersal from Central America at about 37–39 Ma, while the islands from Puerto Rico to Antigua were emerging (Montheil et al., 2025). Because there is no consensus on the geological history of the region, we treated the three scenarios as competing hypotheses rather than choosing one, and what they share is more robust than where they differ: Jamaica received more than one independent arrival under all three, as did the Puerto Rican Bank in every GrANoLA and IVM99 map and 84% of PALEOMAP maps; Hispaniola contributed to Jamaica; and the Lesser Antilles were reached once, from the Puerto Rican Bank. They differ most for Hispaniola, whose two clades arose by independent arrivals under GrANoLA and IVM99 but are mostly inherited from the shared ancestral range under PALEOMAP (no arrival in 74% of maps; Table 3).

Two methodological points follow. First, unconstrained models preferred founder-event speciation and reconstructed an island ancestor (Hispaniola or the Puerto Rican Bank) at 72 Ma, when the Greater Antilles were largely submarine; time stratification removed that artefact. Biogeographic model selection on Caribbean data is not informative unless island availability is imposed, and the reconstruction then depends on which island history is imposed (Table S5). Second, the coding of St. Croix - biologically of Puerto Rican Bank affinity, geologically never connected to it - affects the reconstruction at the root and at the St. Croix + Dominica node, which is why we report the sensitivity analysis rather than a single reconstruction. Multiple independent arrivals in Jamaica and on the Puerto Rican Bank, of the kind long documented for Caribbean vertebrates (Losos, 2009) and crickets (Oneal et al., 2010), are robust to that choice; the deeper nodes are not.

These comparisons come with three caveats. First, the strongest support went to the scenario that allows island land earliest, and PALEOMAP is a global compilation: for the Greater Antilles it shows land back into the Late Cretaceous (Hispaniola throughout the analysis and the Puerto Rican Bank from 82.5 Ma; Appendix S1), whereas regional studies place most of the eastern Caribbean below sea level until about 45 Ma (Montheil et al., 2025). The better fit therefore shows that the phylogeny favours early island lineages, not that Cretaceous islands existed. Second, the stems that drive this preference are old but imprecisely dated (the Colpopterini crown has a 95% HPD of 36.9–117.9 Ma), and unsampled or extinct mainland relatives would lengthen island stems without implying early arrival. Third, no geological scenario fitted as well as the unconstrained reference, so none captures the history fully. Distinguishing early vicariance from later over-water dispersal will require denser sampling of Colpopterini, particularly from Central America, Cuba and the Lesser Antilles, and further geological work on the emergence history of Central America and the Greater Antilles.

### Limitations

Our sampling is uneven, and the reason is the design of the study. Fresh material could be collected only in Puerto Rico and Costa Rica. Expeditions to the other islands, each with its own travel, permits and export arrangements, were beyond the resources of the project, so we sampled the two collections with the most extensive series of *Colpoptera*: the UPRM Invertebrate Collection, in which Auchenorrhyncha are particularly well represented (Franz & Yusseff Vanegas, 2009), and the USNM, with further material from FLREC. All 23 specimens from outside Puerto Rico and Costa Rica are pinned museum specimens collected between 1940 and 2008 (Table S1). This coverage is usual for recent phylogenomic studies of insect genera, tribes and families: counted against the same checklist, coverage ranged from 5% to 90% of the described species (median 26%) in seven studies published in *Systematic Entomology* since 2023 that report both figures (Saenz Manchola et al., 2023; He et al., 2024; Johnston et al., 2024; Gonzalez-Mozo et al., 2025; Norrbom et al., 2026; Onsongo et al., 2026; Wood et al., 2026), and generic classifications were revised with 13–15% (Johnston et al., 2024; Wood et al., 2026). Ancestral ranges have likewise been estimated from a small fraction of a group’s species: at most 131 of the 726 species of Dolichoderinae (Lieberman et al., 2026), and 76 of the 90 genera of Zodariidae, a family of 1,324 species (Ortiz et al., 2025). This design has two costs. The Puerto Rican Bank is sampled far more densely than Jamaica, Hispaniola or the mainland. And because every specimen is collection material, the data depend on how well DNA survives in pinned planthoppers, which we therefore measured rather than assumed: recovery is predicted by specimen age rather than by preservation, pinned material collected since 2000 performed as well as ethanol-preserved series, but pins from the 1940s yielded as few as 19 loci (Fig. S1), and the low-coverage specimens contribute disproportionately to the gene tree discordance.

The main results do not depend on denser sampling. The non-monophyly of *Colpoptera* rests on genera represented by their type species, *Ugoa* by *U. glauca* and the monotypic *Dozierana* by *D. gibbicollis*, nested among species of *Colpoptera* in both the nuclear and the mitochondrial trees. Additional species could divide *Colpoptera* further, but they could not make it monophyletic unless the topology that the two data sets recover independently were wrong. Similarly, additional islands could add independent arrivals, but they could not unite the three Puerto Rican clades. The type species of *Colpoptera*, *C. sinuata*, is absent, which is why we do not revise the nomenclature; instead, we identify the clade that the name will probably follow and the lineages that will need genera of their own (below).

The data are built to be extended. The probe set, the alignments and the assemblies of all 44 specimens, together with COI for 42 of them (Data availability), allow new specimens, *C. sinuata* above all, to be added to both the UCE matrix and the COI tree without repeating this work. Because pinned specimens collected since 2000 yield as many loci as fresh material, collections can fill most of the remaining gaps. Fresh collections from the undersampled islands and from Central and northern South America, together with the type species, would settle the generic limits that this study can only delimit.

The analyses of tegmen shape share these limits and add their own, discussed above: one specimen per lineage, lateral photographs rather than flattened tegmina, and a contrast, the *C. maculifrons* complex against the other taxa, suggested in part by the same outlines that the models analyse.

### A direction for the generic classification of Colpopterini

Taken together, the molecular trees and the tegmen point to an arrangement of the tribe at the level of genus, which we offer as a direction for its revision rather than as formal changes, because the type species of *Colpoptera* and the types of the species concerned have yet to be examined. Ten lineages emerge among the Colpopterini sampled (Fig. 1). Four already have names: *Jamaha*, which would hold the Jamaican lineage, JBT and JNEW1 with the undescribed species JGH and JNC2; *Dozierana*, a monotypic genus separated from its sister, *C.* cf. *nana*, for about 33 Myr (95% HPD 8.5-59.8); and *Neocolpoptera* and *Ugoa*, each of which stands apart in both the molecular data and the outline of the tegmen. Four further lineages, each separated from its nearest sampled relative by tens of millions of years, are probably undescribed genera: *C. insularis* from Hispaniola, sister to *Jamaha* for about 33 Myr (8.1-63.5), whose tegmen lies close to the average outline of the tribe, so that its diagnosis will rest on other characters; *Colpoptera* sp. JNC1 from Jamaica, separated from the *C. maculifrons* complex for about 35 Myr (14.5-58.9); *C. brunnea* from Puerto Rico, separated from *C.* cf. *nana* and *Dozierana* for about 41 Myr (13.4-69.6); and *C.* cf. *nana* from Hispaniola, whose tegmen, like that of *C. brunnea*, differs from that of *Dozierana*. The remaining two, the Costa Rican species and the *C. maculifrons* complex, are where the name *Colpoptera* will come to rest. Its type species, *C. sinuata*, is recorded from Mexico to Panama, so the Costa Rican clade is probably *Colpoptera* in the strict sense, and the complex would then need a genus of its own. That genus should not be diagnosed on the external characters used so far, because the morphs of the complex recur across it rather than tracking descent, and *C. sinuata* itself needs redescription to modern standards, or fresh material sequenced, before either clade can be tied to the name.

Three lines of work would turn this direction into a classification. The first is the types: *C. sinuata* above all, and those of the species that would change genus, examined and redescribed to modern standards, with fresh material sequenced where the types cannot be. The second is denser sampling for the UCE tree, with several specimens of each lineage and the genera and species described since 2023, to test these generic limits where they are weakest, within the clade of *Jamaha* and *C. insularis*, whose low-coverage specimens share few loci. The third is genome sequencing within the *C. maculifrons* complex, to find the regulatory changes that its repeated switches between morphs appear to reflect. Even before then the tribe has a direction: the boundaries that a revised classification must respect are now known, and new Colpopterini can be placed against them as they are described.

## Data availability statement

The mitochondrial COI sequences generated in this study are available in GenBank under accession numbers QB397310–QB397351. The draft genome assemblies of the 44 sequenced specimens, with every contig that Kraken2 classified as human removed and the changes requested by NCBI’s submission screen, are deposited in GenBank as whole-genome shotgun genomes under BioProject PRJNA1563293, with one BioSample per specimen, and the raw reads of 42 of them, with read pairs classified as human by Kraken2 removed, are in the NCBI Sequence Read Archive under the same BioProject; the reads of NCM1 and NCP1 could not be located, and these two are deposited as assemblies only. The BioSample and GenBank COI accession numbers of each specimen are given in Table S7. The assemblies, alignments, trees, analysis output and all scripts are also archived on Zenodo (https://doi.org/10.5281/zenodo.24200977). The tegmen outlines (COCO annotation files), the aligned semilandmarks, the reconstructed ancestral outlines and the Descriptron v2.8.8 configuration are included in the same archive.

## Acknowledgements

We thank the Puerto Rico Departamento de Recursos Naturales y Ambientales and the staff of the Bosque Estatal de Maricao and the Bosque Estatal de Guánica for permission to collect insects. Specimens newly collected in Puerto Rico were taken under DRNA permit R-VS-PVS15-SJ-00739-07092017. Costa Rican specimens were collected under permit SINAC-ACTo-GASPPNI-016-2018 and exported under permit P526-170201-001. The remaining specimens are museum material collected before collecting permits were required. This work was supported by the USDA-NIFA-HSI grant program under award number 2018-38422-28612, USDA-NIFA-RIIA grant 2019-70004-30060, and NSF-OIA 2327168, which provided resources, faculty salary buy-out and student salaries. TJC was supported by US NSF DBI-2334779 and IOS-2439123.

## Author contributions

ARVD: conceptualization, methodology, investigation (laboratory work), formal analysis, data curation, visualization, funding acquisition, project administration, writing – original draft, writing – review and editing. ARR: investigation (laboratory work), formal analysis (bioinformatics). CAG, DFR and LVMA: investigation (molecular laboratory work). DFR and JCRI: investigation (specimen photography). CSF and TJC: supervision of the student researchers. CRB: data curation (species database), validation (taxonomic review), conceptualization (taxon selection), writing – review and editing. BWB: resources (specimens), conceptualization (taxon selection), writing – review and editing.

## Supporting Information

**Appendix S1.** Extended methods and ancillary analyses.

**Figure S1.** Ultraconserved element recovery against specimen collection date, coloured by preservation mode, for the 43 museum specimens with both fields recorded.

**Figure S2.** Maximum-likelihood ancestral area reconstruction, sensitivity analysis.

**Figure S3.** Summary plate for the *C. maculifrons* complex.

**Figure S4.** ADMIXTURE analysis of the complex (22 specimens plus the JNC1 outgroup; 2,921 biallelic UCE SNPs); at each K the run with the highest likelihood of 100 is shown, with clusters matched across K. (A-D) Ancestry proportions at K = 2-5 mapped as pie charts on sampling localities; pie outlines show the nominal subspecies.

**Figure S5.** NeighborNet of the *C. maculifrons* complex from logDet distances on the 23-taxon concatenated alignment (306,200 bp).

**Figure S6.** Distribution of normalized Robinson-Foulds distances between each of the 1,073 gene trees and the concatenated species tree (mean 0.907).

**Figure S7.** Gene concordance factors mapped onto the branches of the species tree as a heatmap.

**Figure S8.** Bayesian species delimitation under the multispecies coalescent (BPP A11).

**Figure S9.** Mitochondrial COI.

**Figure S10.** Isolation by distance.

**Figure S11.** The dated phylogeny of the *C. maculifrons* complex (Fig. 5A) reproduced at full page width.

**Figure S12.** Cytonuclear tanglegram restricted to the *C. maculifrons* complex, at larger scale than Fig. 3.

**Figure S13.** Locus screening.

**Figure S14.** Lineage-range alluvial diagram as in Fig. 6, under the IVM99 strata (islands available from 35 Ma; Jamaica and the Lesser Antilles from 15 Ma; DEC lnL −72.28).

**Figure S15.** Time–area diagram for the PALEOMAP strata.

**Figure S16.** Time–area diagram as in Fig. S15, under the GrANoLA strata after Montheil et al. (2025).

**Figure S17.** Time–area diagram as in Fig. S15, under the IVM99 strata.

**Figure S18.** Tegmen shape space and the clades of the dated tree (26 specimens; Descriptron v2.8.8 GPA of 99 semilandmarks).

**Figure S19.** Placement of JNC2 by tegmen shape (27 tegmina: the 26 of Fig. S18 and JNC2, which is not in the dated tree; Descriptron v2.8.8 GPA of 99 semilandmarks re-run on all 27).

**Table S1.** Specimen data.

**Table S2.** Assembly statistics for all 44 sequenced specimens and the published *Zanna intricata* genome, and candidate gene scan results.

**Table S3.** Hudson’s FST between *C. maculifrons* morphs and between localities, from the eight individuals with at least 40% SNP coverage.

**Table S4.** Mantel correlations between genetic and geographic distance, with the peripheral populations removed individually and together (9,999 permutations).

**Table S5.** Log-likelihoods of the time-stratified BioGeoBEARS analyses under the PALEOMAP, GrANoLA (with and without the South American corridor) and IVM99 strata, and of the reference analysis without strata, for DEC, DEC+J, DIVALIKE and DIVALIKE+J; same tree, data and dispersal multipliers throughout.

**Table S6.** Models of tegmen shape evolution (26 specimens, one per tip of the dated tree; see Materials and Methods).

**Table S7.** NCBI accession numbers of the 44 sequenced specimens.

