## Supporting Information: Appendix S1, Figures S1-S19 and Tables S1-S7 for "Museomics reveals a non-monophyletic *Colpoptera* and repeated independent arrivals of Colpopterini in the Caribbean (Hemiptera: Fulgoroidea: Nogodinidae)"

Contents: Appendix S1; Figures S1–S19; Tables S1–S7; references cited in the Supporting Information.

### Appendix S1. Extended methods and ancillary analyses

#### S1.1 Laboratory protocols

Genomic DNA was extracted from muscle dissected from the pro- and mesothorax using the DNeasy Blood & Tissue Kit following the manufacturer's protocol (Qiagen, Hilden, Germany). DNA was quantified by fluorometry (Promega Quantus, QuantiFluor dsDNA chemistry) and assessed for integrity by gel electrophoresis. Extracts yielding under 1 ng/uL were damage-repaired with NEBNext FFPE DNA Repair Mix (New England Biolabs, Ipswich, MA) and whole-genome amplified with a phi29-based kit (GenomiPhi V2, Cytiva) using a 2 h incubation, half the recommended duration, to limit amplification bias. Amplified or unrepaired DNA was sheared on a Covaris M220 using the manufacturer's microTUBE settings to a modal 300-500 bp. Libraries were built with the NEBNext Ultra II DNA Library Prep Kit and indexed with NEBNext Multiplex Oligos (Index Primer Sets 1-4) at quarter reaction volumes, including bead-based size selection and PCR enrichment, then pooled and sequenced on an Illumina NovaSeq 6000 (150 bp paired-end) at Medgenome (Foster City, CA); five specimens (CMM3, CMM5, CMM7, Cmacu2 and CMC1) were sequenced on an Illumina HiSeq X (150 bp paired-end).

UCE loci were identified with PHYLUCE v1.7.3 (Faircloth et al., 2012). Scaffolds were converted to 2bit, aligned to the probe set with LASTZ (Harris, 2007) at an identity threshold of

50, matched with phyluce_assembly_match_contigs_to_probes at 67% minimum coverage and 80% minimum identity, and sliced with 400 bp flanks. Alignment used MAFFT v7 (Katoh & Standley, 2013) with an incomplete matrix permitted, followed by Gblocks trimming (Castresana, 2000; Talavera & Castresana, 2007) at $b1 = 0.5$, $b4 = 8$. Matrices were generated at 40% and 50% completeness; the 40% matrix was used throughout (Fig. S13).

To screen for human DNA, the source contig of every UCE sequence of every specimen was classified with Kraken2 v2.17.2 (Wood et al., 2019) against a custom database built from the human reference genome GRCh38.p14 (GCF_000001405.40), the published *Zanna intricata* genome and the CMM3 and CB1 assemblies. Before the database was built, the contigs of the two Colpopterini assemblies were aligned to the human genome with minimap2 (Li, 2018), and contigs with at least half of their length in alignments of at least 98% identity over at least 100 bp (low-complexity segments excluded) were removed. Every sequence whose source contig Kraken2 classified as human was deleted from its alignment: in the 39-taxon matrix, 119 sequences in 72 loci from 20 specimens. JNC2 lost 46 of its 74 loci, and several loci carried the same human-derived sequence in up to 12 specimens. Loci left with fewer than 15 of the 39 taxa were dropped (19 loci; 2,553 retained), and gene trees were re-estimated for the affected loci that remained.

Recovery per specimen is reported in Table S1 and plotted against collection date in Fig. S1. Across the 43 specimens for which both collection year and preservation mode are recorded, ordinary least squares regression of log10(loci) on year gives $r = 0.79$ ($R2 = 0.62$, $n = 43$, $P < 0.001$). Preservation mode adds little once age is accounted for: pinned specimens collected since 2000 returned a median of 1,588 loci (range 123-2,676) against 170 (19-555) for pinned material collected before 2000, and four pinned specimens from 2007-2009 each exceeded every ethanol-preserved Costa Rican specimen from 2019.

#### S1.2 Population structure

Principal component analysis of 2,794 biallelic SNPs from the 9-taxon dataset showed no clustering by nominal subspecies (Fig. S3E). PC1 and PC2 explained 17.7% and 16.6% of the variance, with the first eight components each explaining 7-18%, an even spread indicating the absence of strong structure; only CB1 separated from the remainder. In the 23-taxon ADMIXTURE analysis (2,921 SNPs; Fig. S4), replicate runs did not converge: at each K the highest likelihood was reached by only one of 100 runs from different random seeds. In the best runs every individual was assigned at least 99.998% to a single cluster at $K = 2$ and $K = 3$, with no detectable mixed ancestry and no correspondence between cluster membership and either subspecies or locality. Because 14 of the 23 individuals lack more than 80% of the genotypes, these assignments should be read with caution. In the 9-taxon dataset, cross-validation error was effectively tied between $K = 1$ (3.52) and $K = 4$ (3.44), so the data cannot distinguish one panmictic population from four weakly differentiated groups. Partial assignments appearing at $K = 4$ and $K = 5$ are consistent with overfitting.

Hudson's FST computed as a ratio of averages (Bhatia et al., 2013) is given in Table S3A, with per-pair coverage in Table S3B. These estimates supersede exploratory pairwise values reported in earlier drafts of this work, several of which were computed from groups containing a single individual and are not interpretable as FST. Power is low: only eight of 23 individuals passed the 40% coverage filter, one pair of localities could be compared, and one locality supported a within-site morph contrast. The direction of the result is nonetheless consistent across every comparison and agrees with the absence of morph-associated structure in PCA and ADMIXTURE.

#### S1.3 Isolation by distance and the peripheral populations

Mantel results are given in Table S4 and plotted in Fig. S10. Including the Jamaican outgroup produced a strong correlation ($r = 0.771$, $P = 0.004$) driven entirely by that one distant terminal. Restricted to the complex, the correlation was weak and non-significant ($r = 0.170$, $P = 0.100$); restricted further to the Puerto Rican Bank and Virgin Islands core, it became significant ($r = 0.260$, $P = 0.002$, $n = 20$). The two peripheral populations contribute differently. St. Croix is divergent but geographically close, so it falls far from the regression line and depresses the correlation in both markers; Dominica is both divergent and remote, acting as a high-leverage point at the end of the distance axis. Removing St. Croix alone raises the nuclear correlation to 0.146 and the mitochondrial to 0.610; removing Dominica alone raises the nuclear to 0.189 ($P = 0.005$) and collapses the mitochondrial to 0.056 ($P = 0.220$).

Mean COI divergence from Puerto Rican mainland samples is 3.0-3.4% for the seven Bank localities (53-274 km; Table 2), against 11.1% for St. Croix (218 km) and 11.3% for Dominica (652 km). Divergence is therefore a step on a binary variable, whether an island lay on the emergent Puerto Rican Bank at Pleistocene lowstands, and is independent of distance within each state. The pairwise distance distribution is strongly bimodal, with 210 of the 231 pairs among complex specimens in the nuclear data (171 of 190 for COI) at or below 309 km, the rest at or above 447 km, and nothing between, which is the configuration in which a Mantel test is least reliable. Prevailing northeasterly trade winds and the westward Caribbean Current create a dispersal corridor from the Bank toward St. Croix (Chérubin & Garavelli, 2016), which is why the island's biota is of Bank affinity despite never having been connected to it. All 42 COI sequences were checked for internal stop codons under the invertebrate mitochondrial code and none was found, so the divergent peripheral haplotypes are not NUMTs.

#### S1.4 Hemiplasy risk

Coalescent branch lengths were estimated with ASTRAL (--length CULength) from the 2,553 gene trees pruned to the 17 members of the complex, excluding JNC1 and all other outgroups so that no quartet informing these branches involves a taxon outside the complex. Across the 15 internal branches the median length was 0.061 coalescent units (range 0.000-0.491). At branches this short the multispecies coalescent predicts gene tree discordance with probability $(2/3)e^{-t}$, giving a median of 0.63, implying that only 6.0 of 15 nodes are expected to be recovered correctly in any one gene tree, and a probability of $9.0 \times 10^{-7}$ that a single gene tree matches the species tree at every node. The hemiplasy risk factor exceeded 1 in 15 of 16 parameter cells and was near 30 at central values, so hemiplasy is strongly favoured over homoplasy as the explanation for the apparent polyphyly of the morphs (Avise & Robinson, 2008; Guerrero & Hahn, 2018; Hibbins et al., 2020). Gene concordance factors within the complex fall below the 33% floor expected under pure incomplete lineage sorting, indicating that gene tree estimation error from short UCE loci also contributes; because such error deflates estimated coalescent branch lengths, the reported risk is an upper bound. The multispecies coalescent assumption that each tip is a separate panmictic species is violated here, so these branch lengths do not estimate population divergences and no effective population size derived from them should be read as a check on the dating.

Whether the resulting entities are best treated as species or subspecies depends on the concept applied. Under a genealogical concordance criterion the absence of monophyly at any locus argues against species status (Avise & Ball, 1990; Hudson & Coyne, 2002), whereas the multispecies coalescent can recognize very recently diverged lineages even with massive incomplete lineage sorting (Yang & Rannala, 2010); here, however, BPP gave no stable delimitation, and replicate runs agreed only in separating CB1 from the other specimens (Fig. S8). Under the coalescent the probability that a gene tree matches the species tree at a node is $1 - (2/3)e^{(-t/2Ne)}$ (Degnan & Rosenberg, 2009), so the observed concordance factors imply either extremely shallow divergences relative to Ne or a very large ancestral Ne; with 2-3 generations per year for Nogodinidae of this size (Bartlett et al., 2014), the latter is the more plausible reading for a widespread insect in continuous habitat.

#### S1.5 Candidate gene scan

A tblastn survey (Gertz et al., 2006) of 48 reference proteins was performed against the assemblies of the nine best-covered complex specimens, using an E-value threshold of $1 \times 10^{-10}$ and 30% minimum query coverage. Reference proteins came from *Nilaparvata lugens*, *Drosophila melanogaster* and *Tribolium castaneum* and spanned cytochrome P450 detoxification enzymes (25 queries), pigmentation genes (10: ebony, yellow, pale/tyrosine hydroxylase, laccase2), genitalic morphology genes (8: doublesex, abdominal-B, decapentaplegic, Wnt) and patterning genes (5: optix, hedgehog, engrailed). Hit regions plus 50 bp of flanking sequence were extracted and aligned with MAFFT, and pairwise p-distances computed. Because multi-copy families frequently produced hits to different paralogs in different specimens, ortholog clusters were identified at a 15% mutual divergence threshold and comparisons restricted to within-cluster pairs; only loci recovered in five or more specimens were analysed.

No category showed elevated divergence relative to the UCE background. Within-ortholog divergence was 0-7% throughout with all morphs intermixed: eight P450 loci at 0.5-7.0%, abdominal-B at 0.00-0.24% across four specimens spanning all three morphs, three yellow ortholog clusters at 0-6.3%, and hedgehog at 0.5-4.9%. Because the assemblies derive from UCE-enriched libraries rather than whole-genome sequencing, non-coding regulatory elements flanking these genes were not recoverable, and this result therefore excludes coding-sequence divergence rather than regulatory divergence as the substrate of the morph differences (Carroll, 2008). Genitalic characters are the classic case in which rapid divergence is driven by selection acting on a small number of loci without genome-wide differentiation (Eberhard, 2010).

#### S1.6 Comparative context for the morph polymorphism

Two bodies of comparative work bear on this result. The first concerns lineages in which taxon-diagnostic morphology is governed by regulatory rather than coding change while pervasive incomplete lineage sorting leaves the taxa non-monophyletic at most loci. In *Heliconius*, mimetic wing patterns are controlled by modular cis-regulatory elements at optix, WntA and cortex while coding sequences remain nearly identical across species (Reed et al., 2011; Martin et al., 2012; Nadeau et al., 2016; Van Belleghem et al., 2017). Beak morphology in Darwin's finches is governed by regulatory haplotypes at ALX1 and HMGA2 segregating across a radiation whose species are not reciprocally monophyletic (Lamichhaney et al., 2015, 2016), and repeated pelvic and armour reduction in stickleback arises from standing regulatory variation at Pitx1 and Eda (Colosimo et al., 2005; Chan et al., 2010). The *Anopheles gambiae* complex, with its very large effective population size and recent divergence, shows genome-wide topological conflict of the kind seen here (Fontaine et al., 2015; Turner et al., 2005), as do Lake Malawi cichlids (Brawand et al., 2014; Malinsky et al., 2018).

The second is the closer analogue, because the *C. maculifrons* morphs co-occur sympatrically and are cuticular characters fixed at the imaginal moult. Discrete heritable polymorphisms of this kind segregate within single insect populations under cis-regulatory or supergene control, and several were described under formal trinomials before being recognised as intraspecific variation: *Heliconius numata* (Joron et al., 2011), *Papilio polytes* (Kunte et al., 2014), *Harmonia axyridis* (Ando et al., 2018; Gautier et al., 2018), *Biston betularia* (van't Hof et al., 2016) and, within Fulgoroidea, *Nilaparvata lugens* (Xu et al., 2015). The repeated *Anolis* ecomorphs of the Greater Antilles are not an appropriate analogue: those are convergent ecological specialists that evolved independently in separate species on different islands (Losos, 2009), whereas the *C. maculifrons* morphs co-occur at single localities with no evident ecological partitioning.

#### S1.7 Ancestral area sensitivity analysis

Maximum-likelihood ancestral area reconstruction under an all-rates-different model was performed with fitMk in phytools (Revell, 2012) on the concatenated and coalescent topologies, each made ultrametric with chronos and pruned of *Zanna*, with Vutina (Peru) coded as South America, and under two codings of St. Croix (Fig. S2). The Puerto Rican Bank was defined to include St. Croix in the primary coding because the island's terrestrial biota is overwhelmingly of Bank affinity, despite the intervening Virgin Islands Basin (Liu & Wang, 2015); the alternative assigned it to the Lesser Antilles. The Puerto Rican Bank (three) and Hispaniola (two) received more than one independent arrival in all four reconstructions and the Lesser Antilles one or two;

Jamaica received two in two reconstructions and none in the two whose root was itself Jamaican or equally Jamaican and South American. On the concatenated topology, where that specimen is embedded deep within the Bank clade, recoding St. Croix left its ancestral node on the Bank ($P = 0.92$) but added a second Lesser Antillean arrival; on the coalescent topology, where St. Croix and Dominica are sisters, recoding shifted their ancestral node from the Bank ($P = 0.98$) to the Lesser Antilles ($P = 0.96$). The root was poorly resolved and inconsistent among the four reconstructions: Jamaican in the concatenated topology with St. Croix on the Bank ($P = 0.96$), South American in the concatenated topology with St. Croix in the Lesser Antilles ($P = 0.40$), equally Jamaican and South American in the coalescent topology with St. Croix in the Lesser Antilles ($P = 0.47$ each), and Lesser Antillean in the coalescent topology with St. Croix on the Bank ($P = 0.56$), an area not available at that age under any of the time strata defined below; deep nodes are therefore not interpreted from these single-area models, which lack time strata.

The three time-stratification schemes were defined as follows. IVM99 strata (Iturralde-Vinent & MacPhee, 1999; Jamaica after Robinson, 1994): mainland areas only before 35 Ma; the Puerto Rican Bank and Hispaniola added at 35 Ma; all six areas after 15 Ma. GrANoLA strata (Montheil et al., 2025): mainland only before 45 Ma; the Puerto Rican Bank, Hispaniola and the Lesser Antilles from 45 Ma, with the dispersal multipliers between South America and the Lesser Antilles and between the Lesser Antilles and the Puerto Rican Bank raised from 0.5 to 1.0, and between South America and the Puerto Rican Bank from 0.1 to 0.5, during the 45–25 Ma corridor; Jamaica from 15 Ma. PALEOMAP strata: land above sea level was measured on the 6-arc-minute PaleoDEMs of Scotese & Wright (2018) at 5-Myr intervals in a box around each area (Central America 7–15.5°N, 88–77°W; boxes around the present islands of Jamaica,

Hispaniola and the Puerto Rican Bank; Lesser Antilles 11.9–18.3°N, 63.3–59.4°W; northern South America 0–11°N, 80–59°W). Each box was moved with the PALEOMAP reconstruction of a land anchor point (GPlates Web Service), the Lesser Antilles box with the Puerto Rican anchor because the arc has no PALEOMAP plate before the present, and land falling inside the reconstructed mainland boxes was counted as mainland. An island was available in a slice (age ± 2.5 Myr) holding at least 1,000 $km^2$ of land, and single-slice gaps between two slices with land were filled. This makes Hispaniola available throughout, the Puerto Rican Bank from 82.5 Ma, the Lesser Antilles from 52.5 Ma, and Jamaica from 77.5 to 42.5 Ma and again from 32.5 Ma.

#### S1.8 Prospects: the taxon cycle and the genomic basis of the morphs

Colpopterini would support the first phylogenetic test of the taxon cycle (Wilson, 1961; Ricklefs & Cox, 1972) in a Caribbean insect group. The model predicts that recent arrivals are widespread, lowland and generalized, contracting into montane and interior refugia as they age and are displaced. It has phylogenetic support in Caribbean birds (Ricklefs & Bermingham, 2002) and distributional support in Lesser Antillean beetles (Peck, 2006) and Jamaican carabids (Liebherr, 1988), and has been tested with dated phylogenies in Indo-Pacific ants (Economo & Sarnat, 2012; Matos-Maraví et al., 2018); the data exist to test it in Caribbean *Calisto* butterflies (Matos-Maraví et al., 2014) but no formal test has been attempted. Colpopterini are suitable because montane and lowland lineages co-occur on individual islands: on Puerto Rico, *C. m. carinata* (Maricao, Carite) and *Neocolpoptera* monticolens occupy montane wet forest while the maculifrons and maculata morphs are widespread in lowland dry forest, with analogous segregation on Jamaica and Hispaniola. Testing it will require fresh material from the undersampled islands, since the montane taxa are represented here largely by old pins.

The decoupling of neutral genomic homogeneity from conspicuous morphological divergence also invites a genomic architecture study. Whole-genome resequencing would permit FST outlier scans for localized regions of elevated divergence against a homogeneous background (Turner et al., 2005; Nosil et al., 2009). Candidate categories follow from the phenotypes: pigmentation pathways governing wing coloration, genitalic morphology genes, host-plant detoxification enzymes, and, if substrate-borne signals differ among populations, genes affecting vibrational communication (Cocroft & Rodríguez, 2005).

#### Supporting figures

**Figure S1.** Ultraconserved element recovery against specimen collection date, coloured by preservation mode, for the 43 museum specimens with both fields recorded. Dashed line, ordinary least squares fit of log10(loci) on year with 95% confidence band ($r = 0.79$, $R2 = 0.62$). Recovery is predicted by specimen age rather than by preservation: pinned specimens collected since 2000 reach the ethanol range, while pins from the 1940s yield tens of loci. *Zanna intricata* is excluded as a published genome rather than a collection specimen. Costa Rican collection dates follow the 2019 field season.

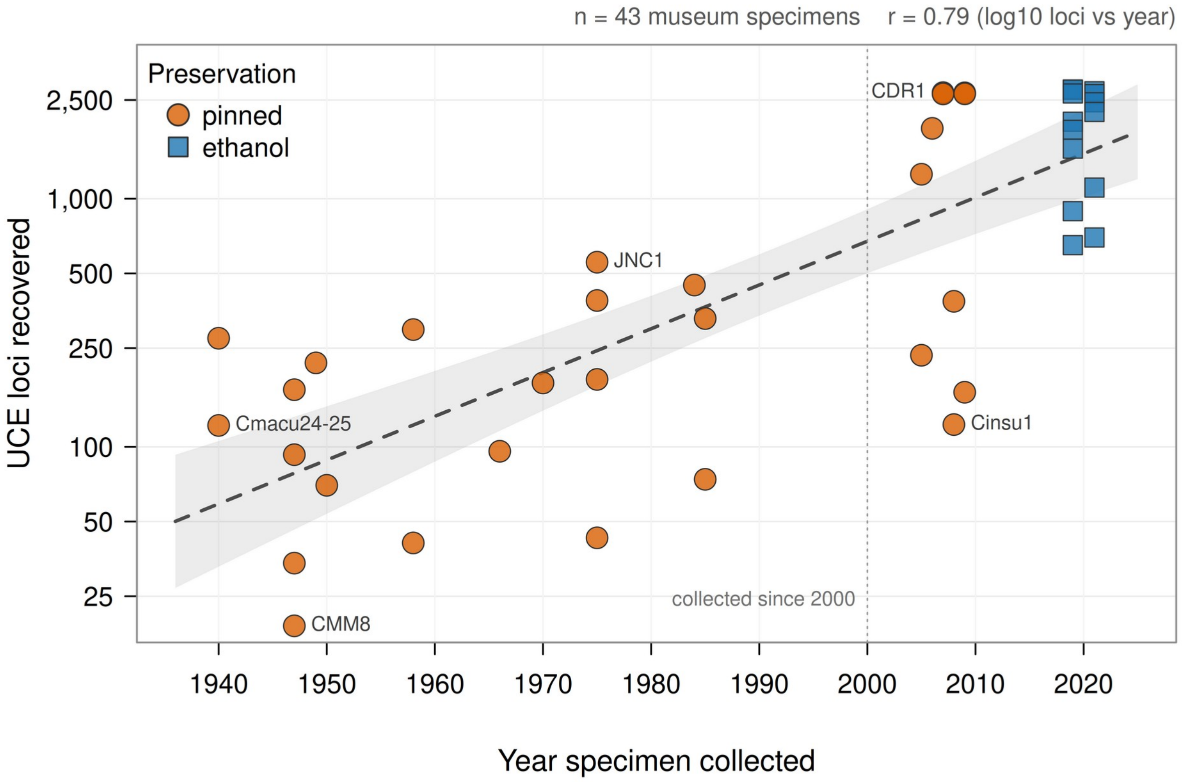

**Figure S2.** Maximum-likelihood ancestral area reconstruction, sensitivity analysis. (A) IQ-TREE topology, St. Croix coded as Puerto Rican Bank; (B) IQ-TREE, St. Croix as Lesser Antilles; (C) ASTER topology, St. Croix as PR Bank; (D) ASTER, St. Croix as Lesser Antilles. Pies give ancestral area probabilities under an all-rates-different model fitted with fitMk, with Vutina (Peru; not drawn) coded as South America. The Puerto Rican Bank and Hispaniola receive more than one independent arrival in all four, Jamaica in two (B, C); the sensitivity is at the root and at the St. Croix + Dominica node.

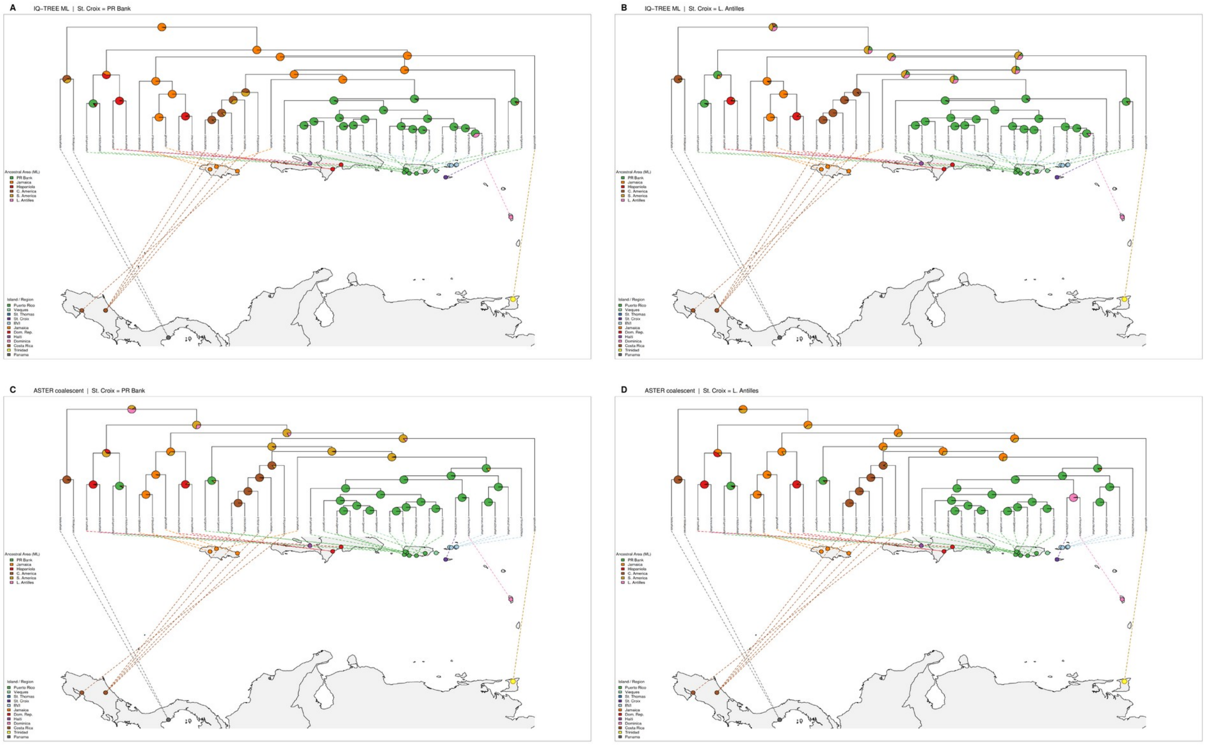

**Figure S3.** Summary plate for the *C. maculifrons* complex: (A, B) concatenated 39-taxon trees from the 40% (2,553 loci) and 50% (187 loci) matrices; (C) 23-taxon and (D) 9-taxon concatenated trees; (E) principal component analysis of 2,794 biallelic UCE SNPs, showing no clustering by nominal subspecies; (F) gene concordance factors at the six internal branches of the 9-taxon tree, with gDF1 and gDF2 balanced at every branch except branch 10 (Cmacu16 + CMM1 + CMM3; asterisk; Table 1).

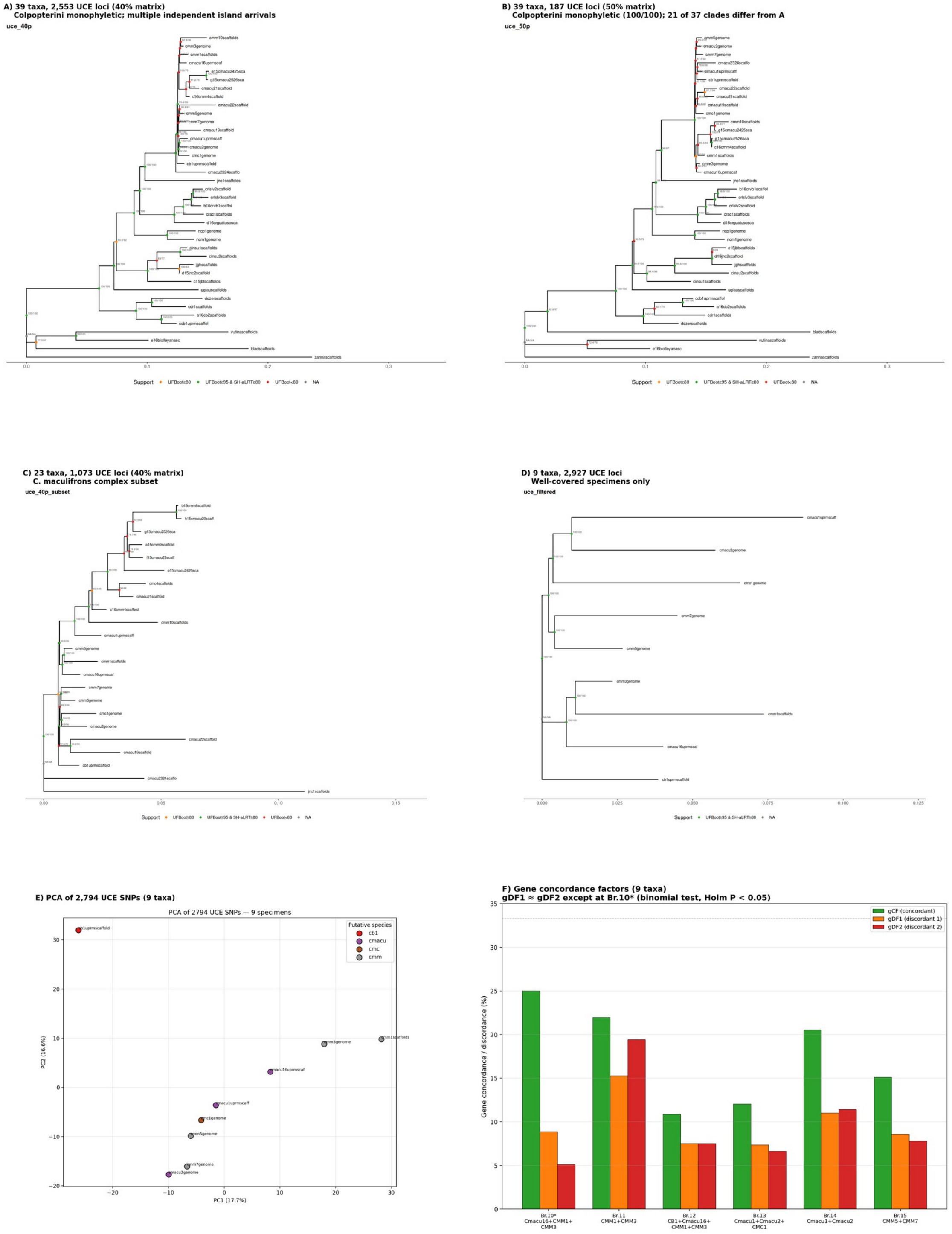

**Figure S4.** ADMIXTURE analysis of the complex (22 specimens plus the JNC1 outgroup; 2,921 biallelic UCE SNPs); at each K the run with the highest likelihood of 100 is shown, with clusters matched across K. (A-D) Ancestry proportions at $K = 2$-$5$ mapped as pie charts on sampling localities; pie outlines show the nominal subspecies. (E) Barplot at $K = 3$, ordered by cluster, with photographs of the specimens where available. Every individual is assigned at least 99.998% to a single cluster at $K = 2$ and $K = 3$, and cluster membership corresponds to neither nominal subspecies nor locality.

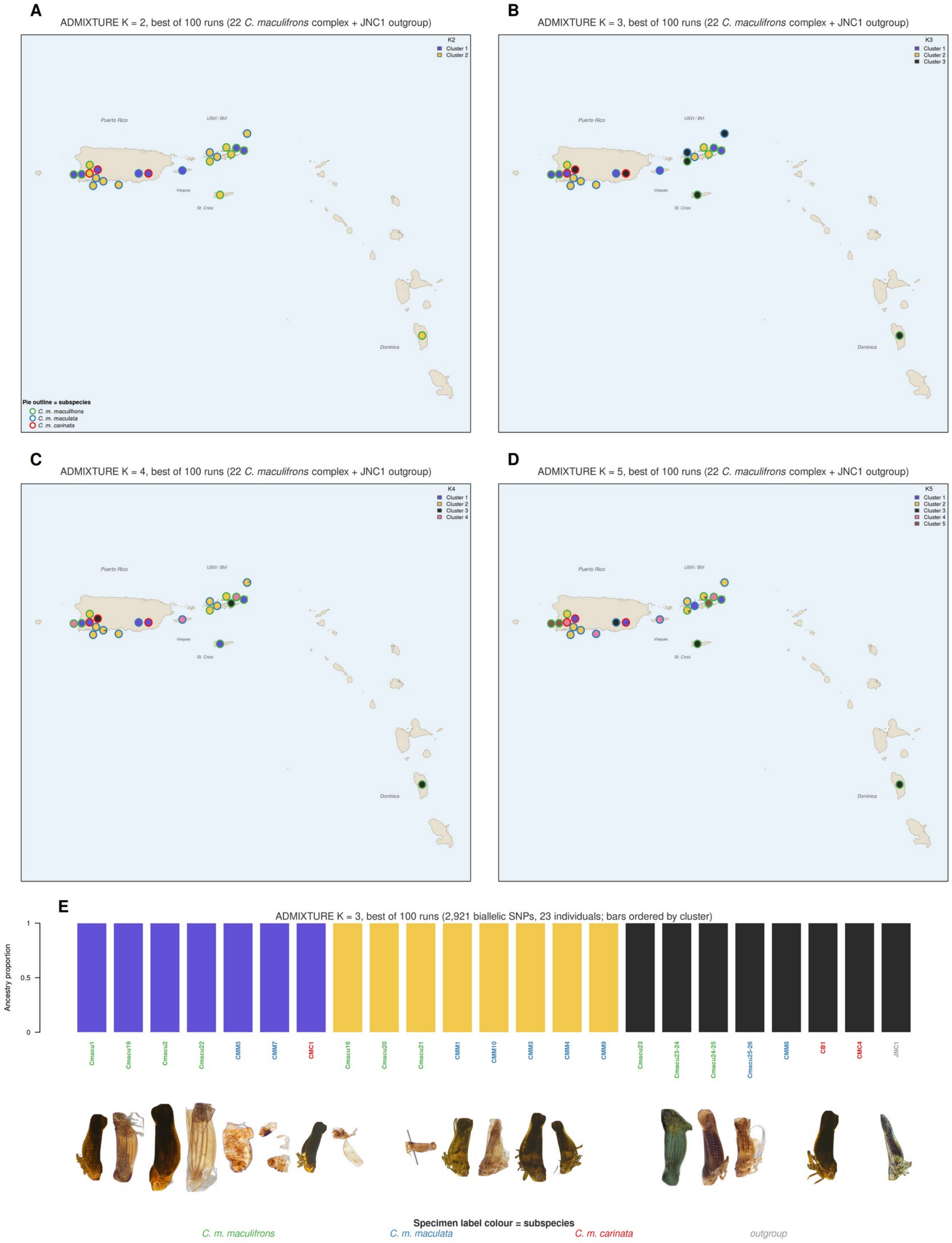

**Figure S5.** NeighborNet of the *C. maculifrons* complex from logDet distances on the 23-taxon concatenated alignment (306,200 bp). Conflicting splits appear as parallelograms, so a single underlying history collapses to a tree. Tips are labelled by voucher and coloured by nominal subspecies, with leaders to their vertices. The complex forms a densely reticulate core with short external edges and the three morphs occupy no separate regions of the graph.

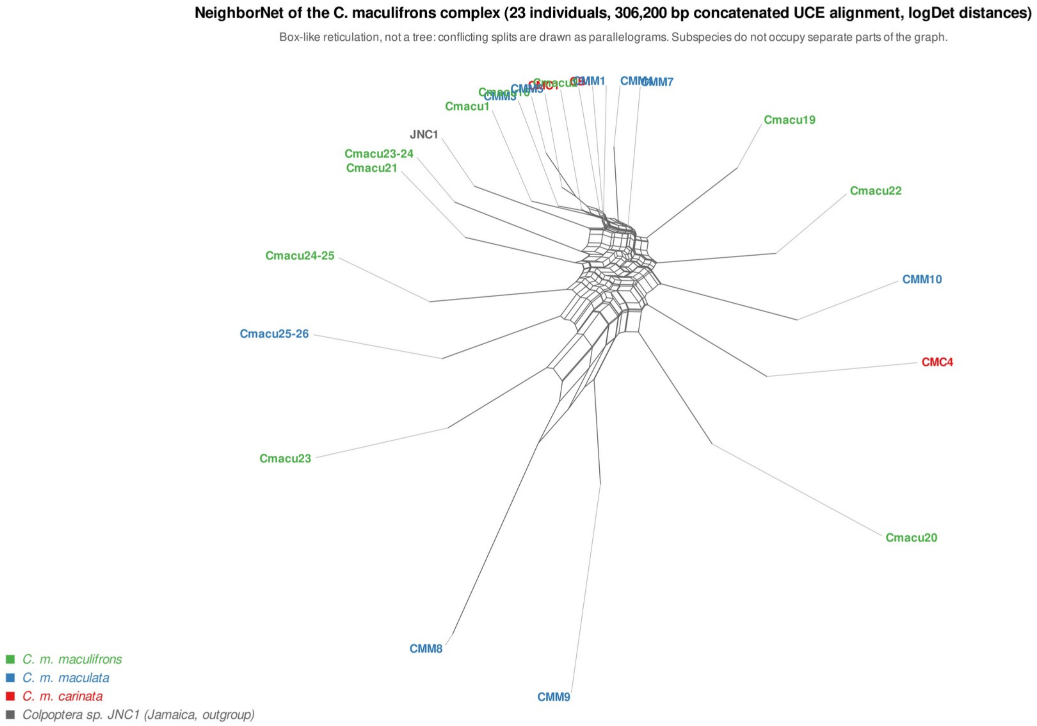

**Figure S6.** Distribution of normalized Robinson-Foulds distances between each of the 1,073 gene trees and the concatenated species tree (mean 0.907).

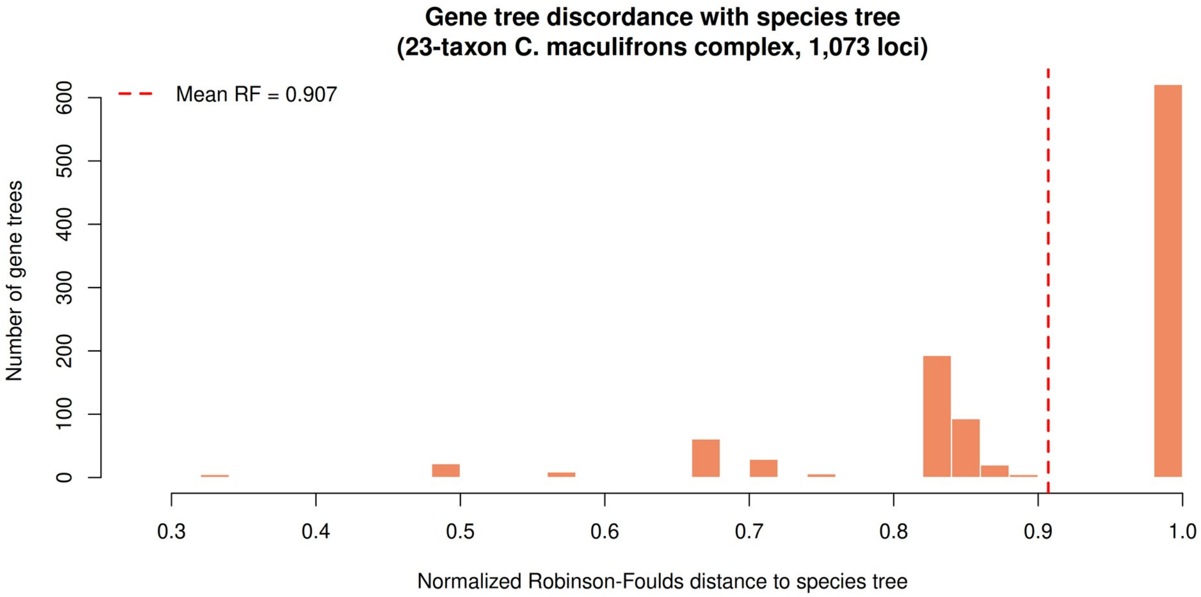

**Figure S7.** Gene concordance factors mapped onto the branches of the species tree as a heatmap.

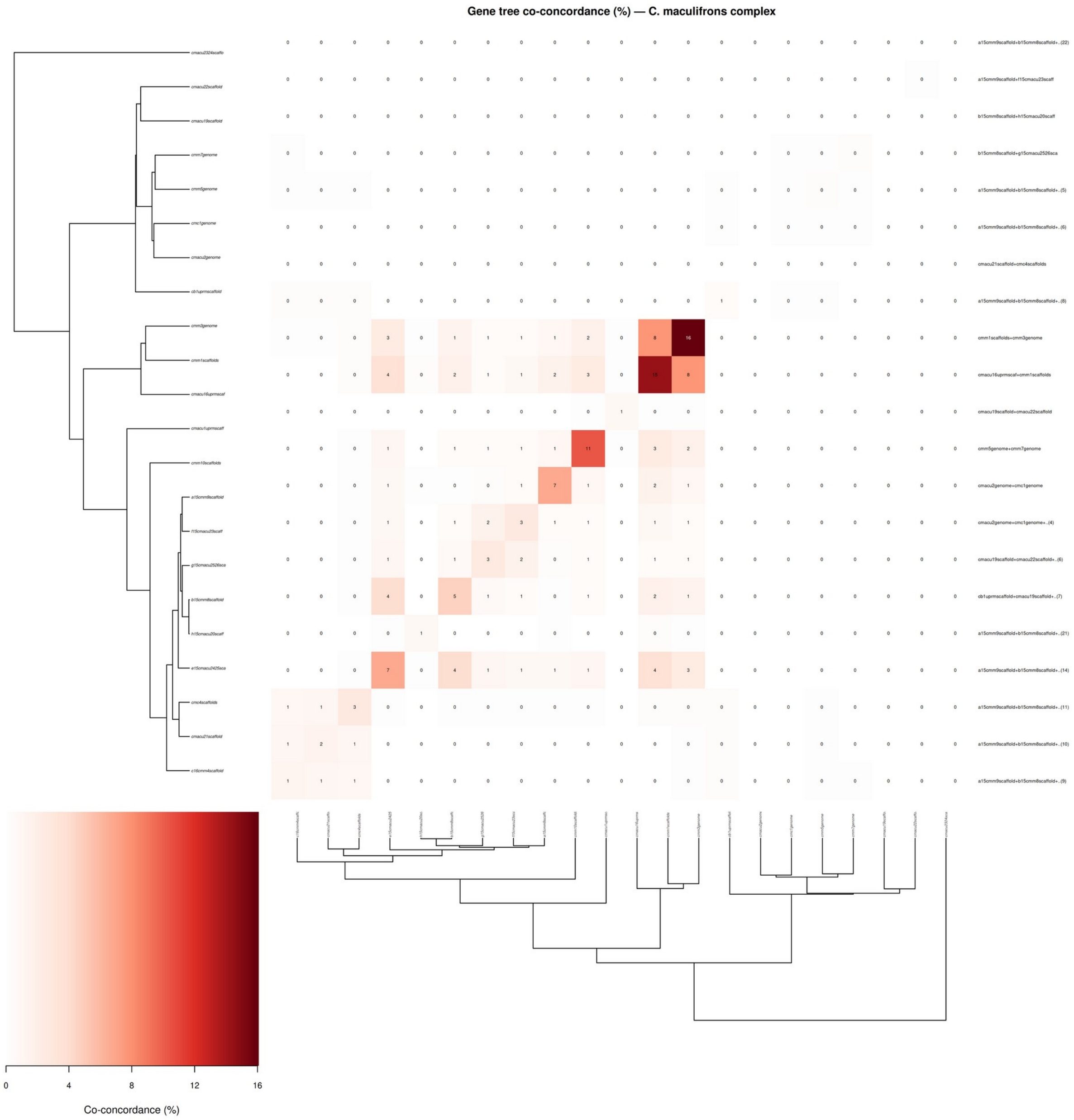

**Figure S8.** Bayesian species delimitation under the multispecies coalescent (BPP A11): posterior probabilities of the delimitation models in (A) the 23-taxon analysis and (B) three replicate runs of the 9-taxon analysis from different random seeds. Groups: cb1, CB1 (*C. m. carinata*); cmc, the other *C. m. carinata* specimens (CMC1, and CMC4 in the 23-taxon analysis); cmacu, *C. m.*

*maculifrons* (in the 23-taxon analysis also Cmacu25-26, since re-identified as *C. m. maculata*); cmm, *C. m. maculata*; outgroup, JNC1.

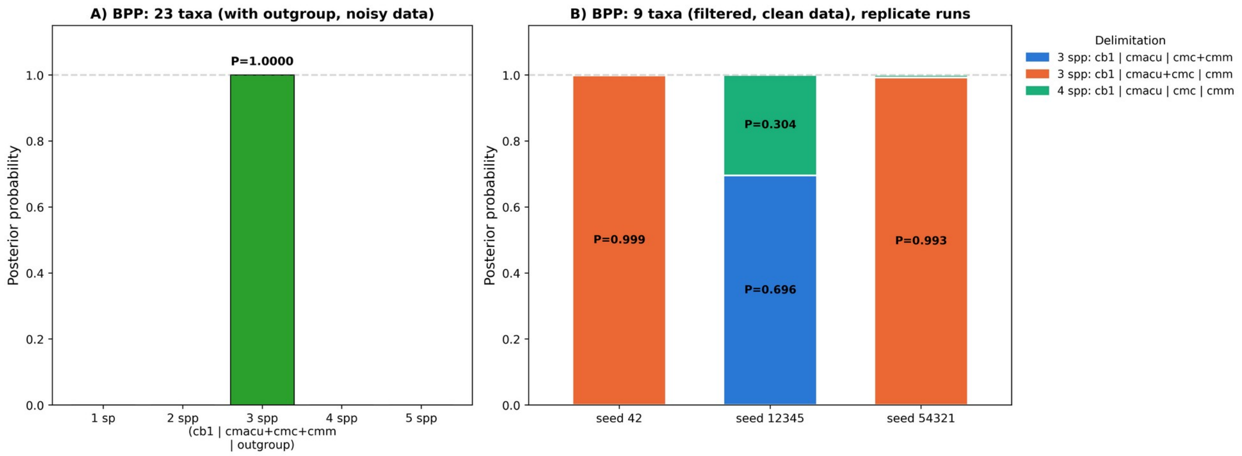

**Figure S9.** Mitochondrial COI: (A) gene tree of the 52-sequence alignment; (B) pairwise p-distance heatmap; (C) genetic against geographic distance across the complex.

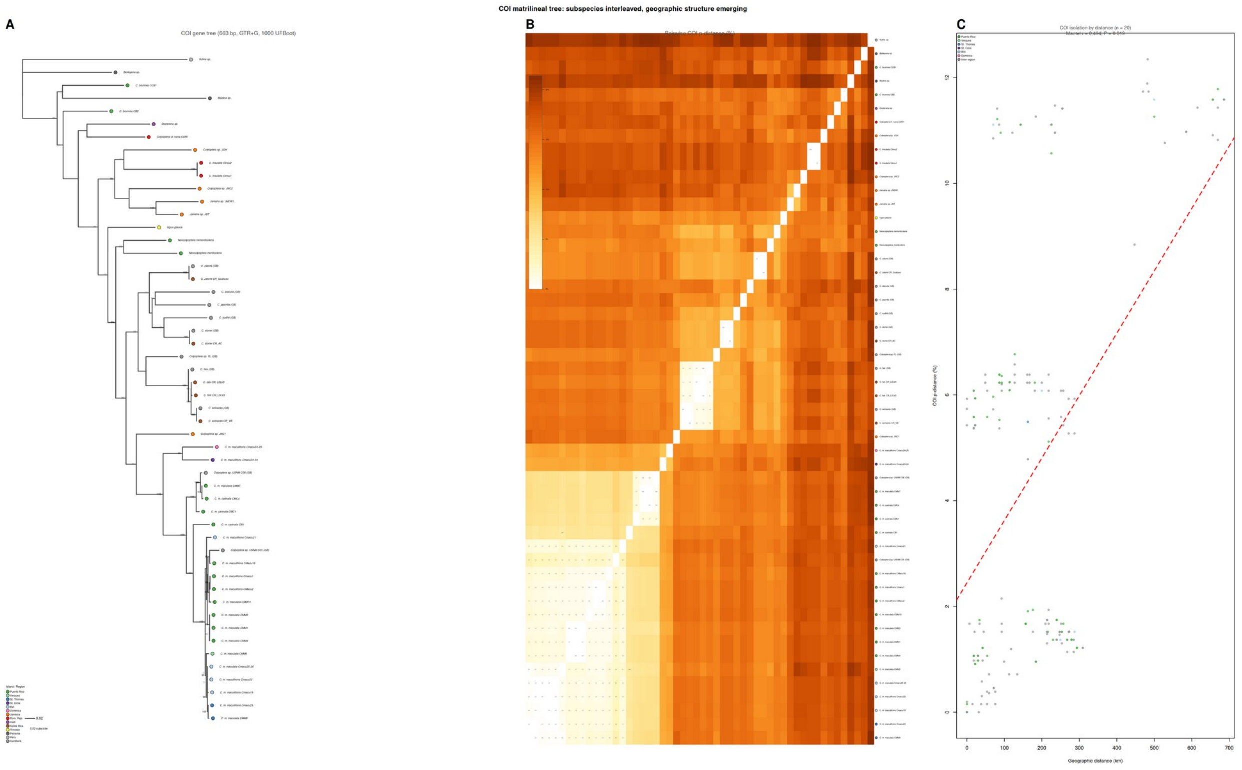

**Figure S10.** Isolation by distance: patristic against geographic distance, with and without the Jamaican outgroup.

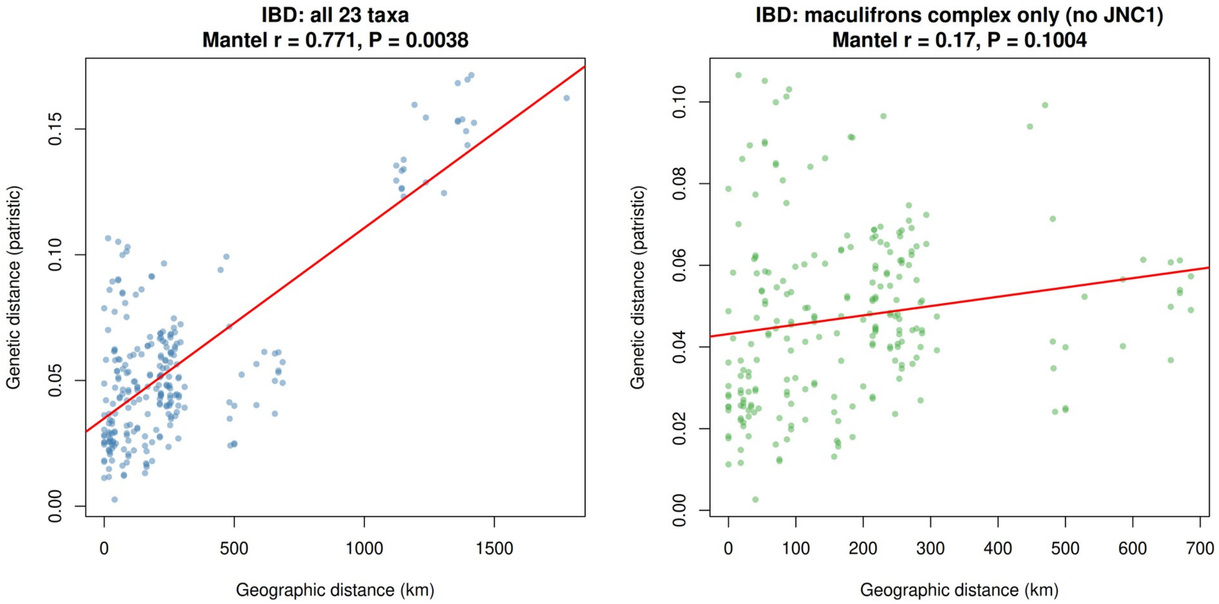

**Figure S11.** The dated phylogeny of the *C. maculifrons* complex (Fig. 5A) reproduced at full page width.

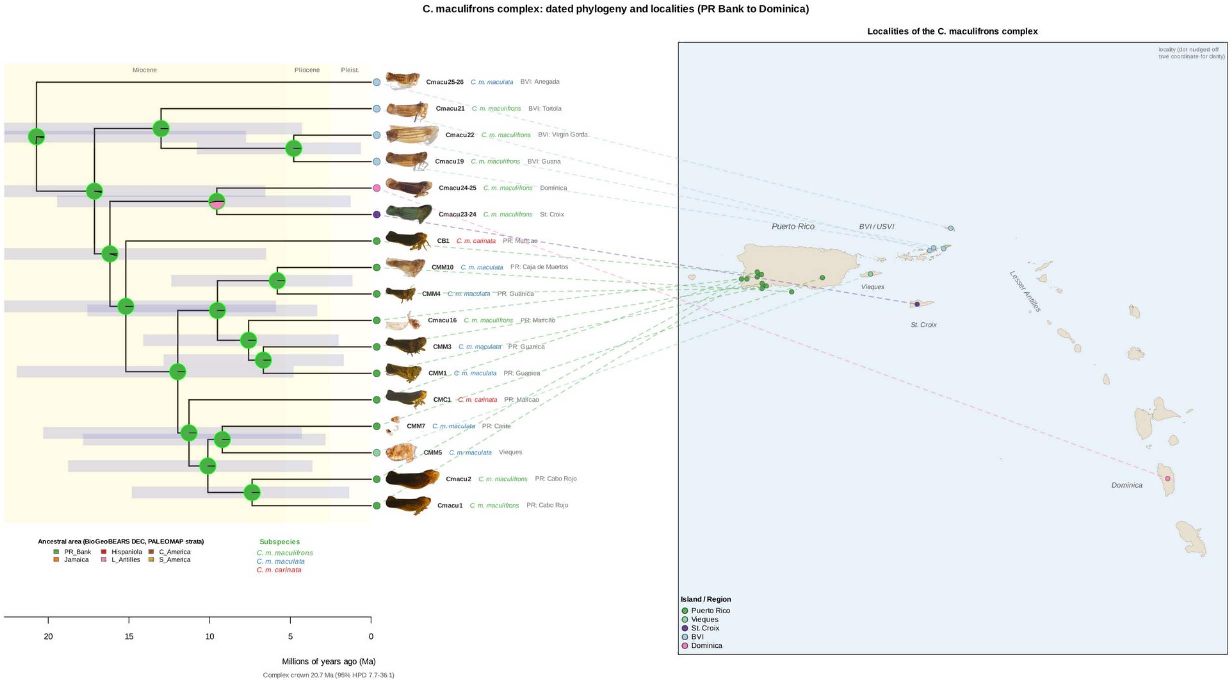

**Figure S12.** Cytonuclear tanglegram restricted to the *C. maculifrons* complex, at larger scale than Fig. 3.

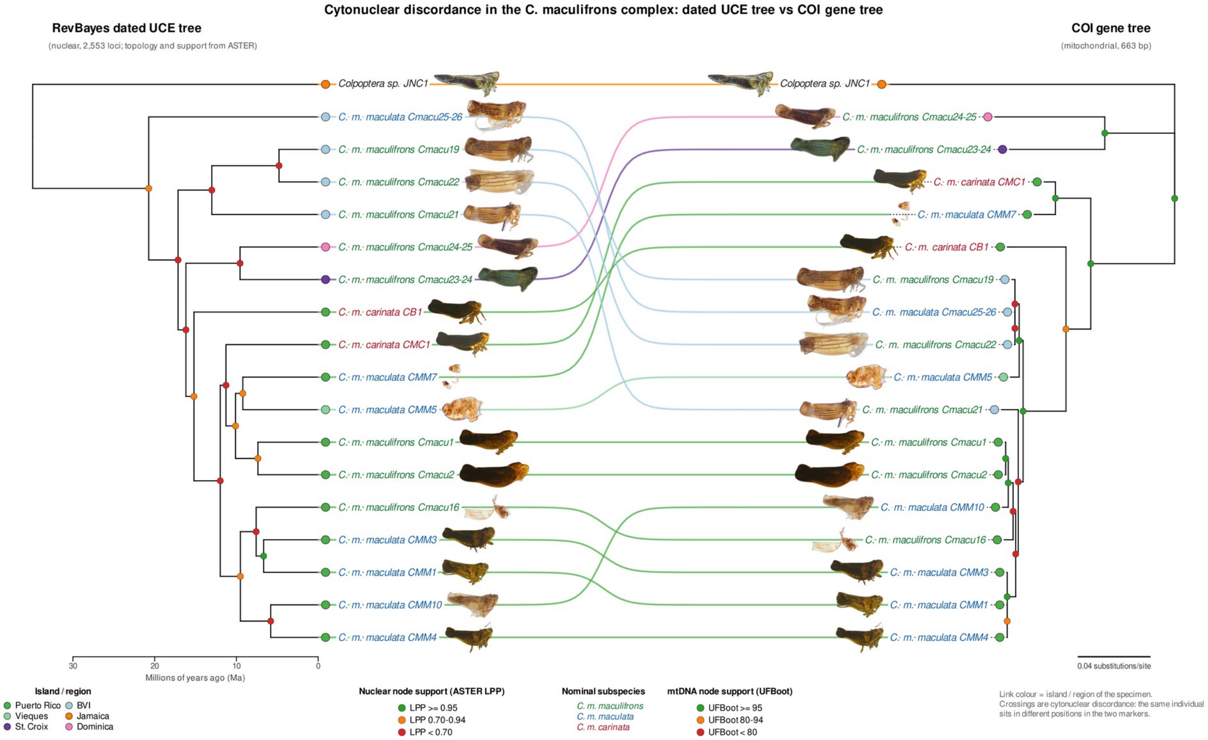

**Figure S13.** Locus screening: recovery and alignment statistics across the UCE matrix.

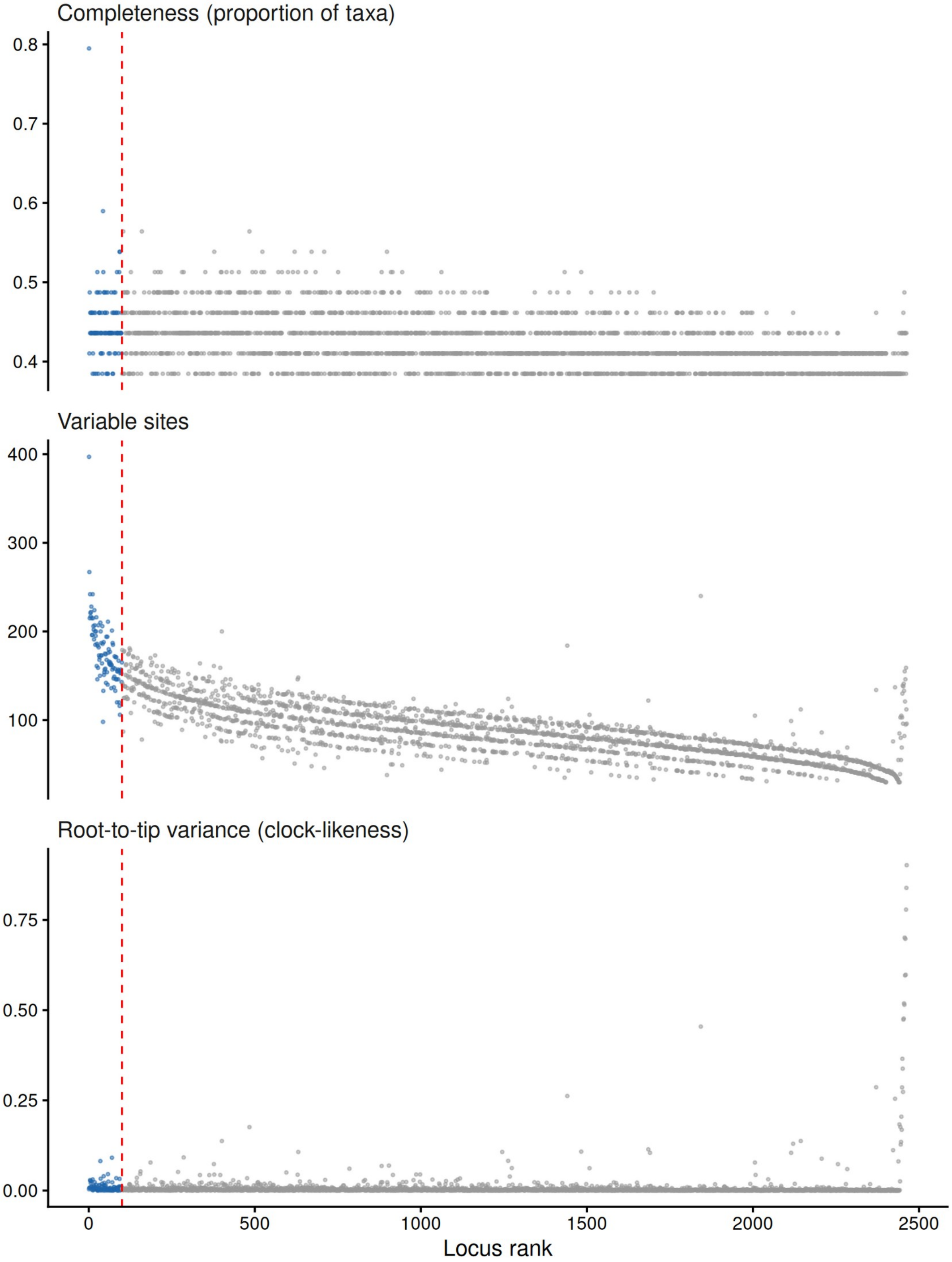

**Figure S14.** Lineage-range alluvial diagram as in Fig. 6, under the IVM99 strata (islands available from 35 Ma; Jamaica and the Lesser Antilles from 15 Ma; DEC lnL −72.28).

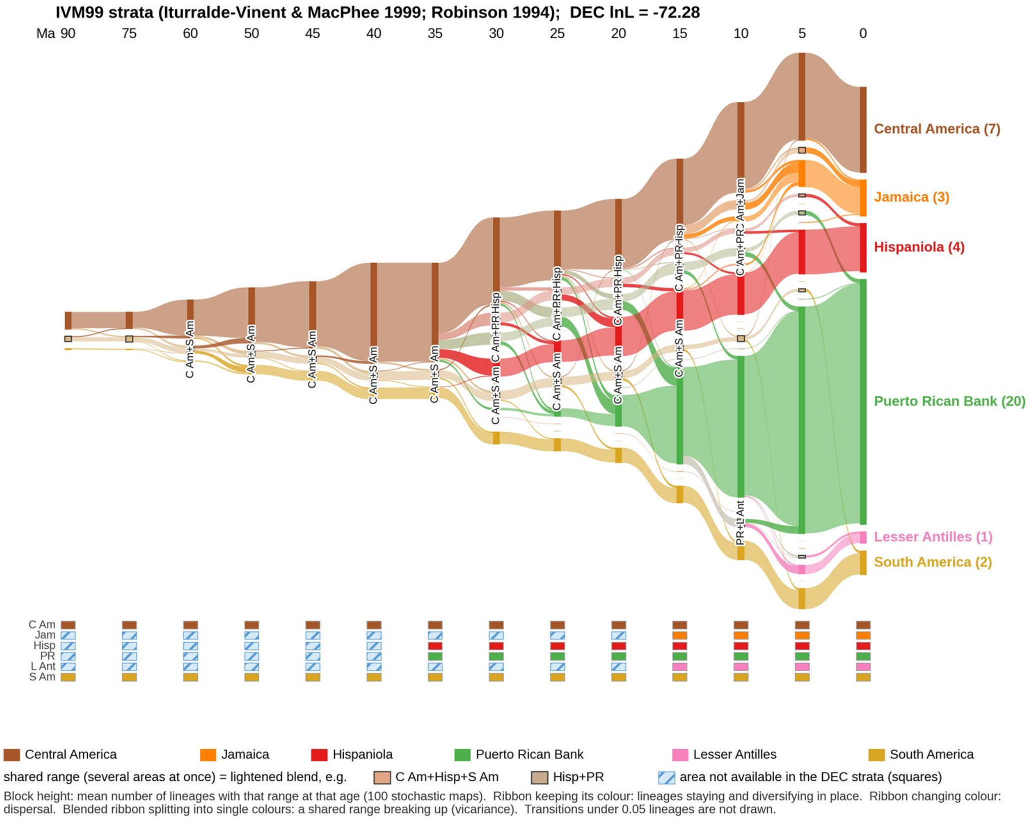

**Figure S15.** Time–area diagram for the PALEOMAP strata. Each band is one area, west (top) to east (bottom). The tan silhouette is land above sea level in that area from the PALEOMAP palaeo-elevation models (Scotese & Wright, 2018), scaled to the area's own maximum; the coloured ribbon is the mean number of lineages present (100 stochastic maps); curves at the band edges give the timing of dispersal into the area, coloured by source area, and arrows mark the median time of each route found in at least 25% of maps, labelled with the mean number of events per map; these include dispersals whose descendants later lost the area, so their ages can differ from those of the independent arrivals in Table 3. Hatched blue marks times when the area is unavailable in the strata. Island labels give the number of independent arrivals that left sampled descendants.

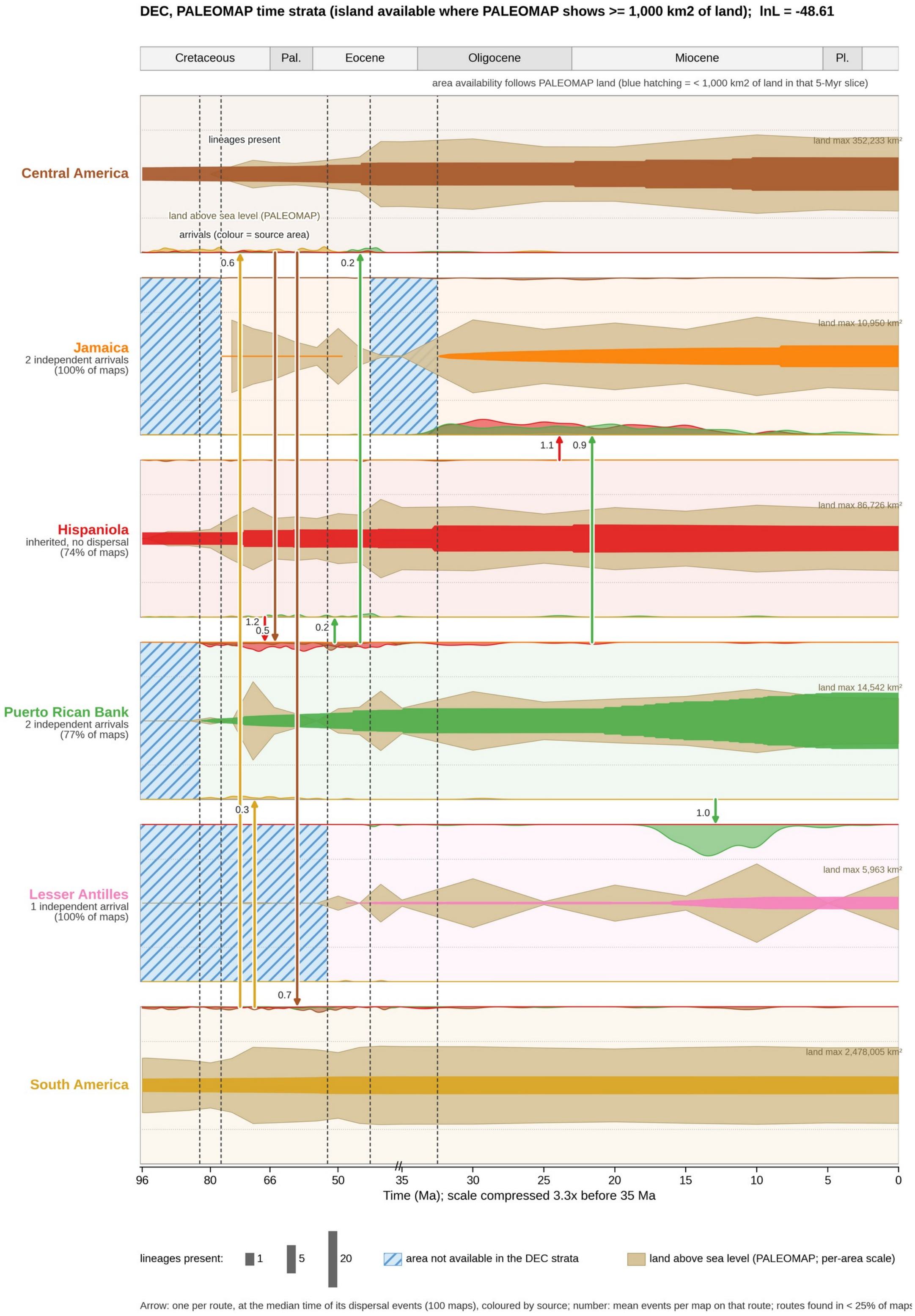

DEC, PALEOMAP time strata (island available where PALEOMAP shows >= 1,000 km2 of land); lnL = -48.61
Cretaceous
Pal.
Eocene
Oligocene
Miocene
Pl.
area availability follows PALEOMAP land (blue hatching = < 1,000 km2 of land in that 5-Myr slice)
Central America
lineages present
land above sea level (PALEOMAP)
arrivals (colour = source area)
land max 352,233 $km^2$
0.6
0.2
Jamaica
2 independent arrivals
(100% of maps)
land max 10,950 $km^2$
1.1
0.9
Hispaniola
inherited, no dispersal
(74% of maps)
land max 86,726 $km^2$
1.2
0.5
0.2
Puerto Rican Bank
2 independent arrivals
(77% of maps)
land max 14,542 $km^2$
0.3
1.0
Lesser Antilles
1 independent arrival
(100% of maps)
land max 5,963 $km^2$
0.7
South America
land max 2,478,005 $km^2$
96
80
66
50
35
30
25
20
15
10
5
0
Time (Ma); scale compressed 3.3x before 35 Ma
lineages present:
1
5
20
area not available in the DEC strata
land above sea level (PALEOMAP; per-area scale)
Arrow: one per route, at the median time of its dispersal events (100 maps), coloured by source; number: mean events per map on that route; routes found in < 25% of maps

**Figure S16.** Time–area diagram as in Fig. S15, under the GrANoLA strata after Montheil et al. (2025).

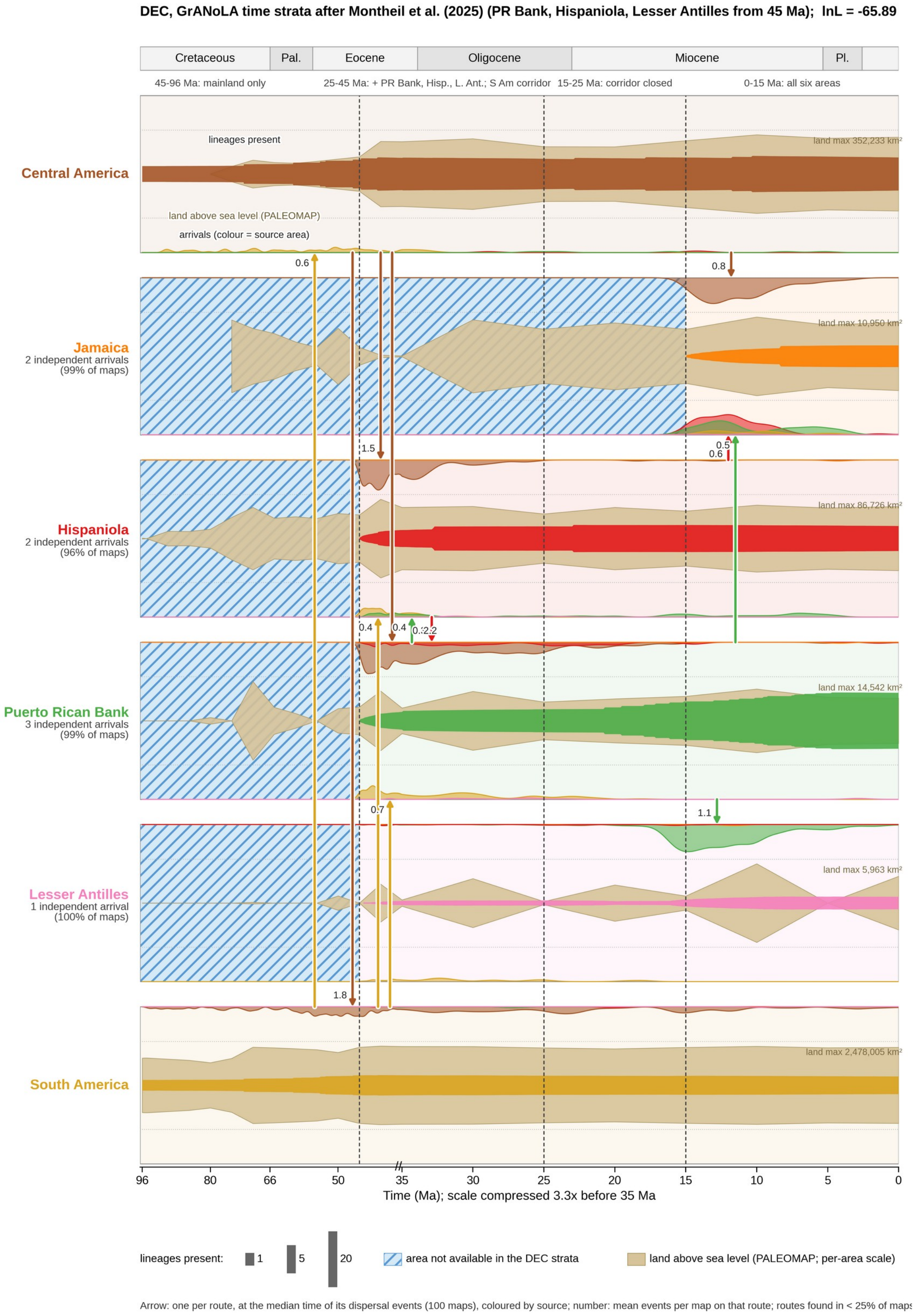

DEC, GrANoLA time strata after Montheil et al. (2025) (PR Bank, Hispaniola, Lesser Antilles from 45 Ma); lnL = -65.89
Cretaceous
Pal.
Eocene
Oligocene
Miocene
Pl.
45-96 Ma: mainland only
25-45 Ma: + PR Bank, Hisp., L. Ant.; S Am corridor
15-25 Ma: corridor closed
0-15 Ma: all six areas
Central America
lineages present
land above sea level (PALEOMAP)
arrivals (colour = source area)
land max 352,233 $km^2$
0.6
0.8
Jamaica
2 independent arrivals
(99% of maps)
land max 10,950 $km^2$
1.5
0.5
0.6
Hispaniola
2 independent arrivals
(96% of maps)
land max 86,726 $km^2$
0.4
0.4
2.2
Puerto Rican Bank
3 independent arrivals
(99% of maps)
land max 14,542 $km^2$
0.7
1.1
Lesser Antilles
1 independent arrival
(100% of maps)
land max 5,963 $km^2$
1.8
South America
land max 2,478,005 $km^2$
96
80
66
50
35
30
25
20
15
10
5
0
Time (Ma); scale compressed 3.3x before 35 Ma
lineages present:
1
5
20
area not available in the DEC strata
land above sea level (PALEOMAP; per-area scale)
Arrow: one per route, at the median time of its dispersal events (100 maps), coloured by source; number: mean events per map on that route; routes found in < 25% of maps

**Figure S17.** Time–area diagram as in Fig. S15, under the IVM99 strata.

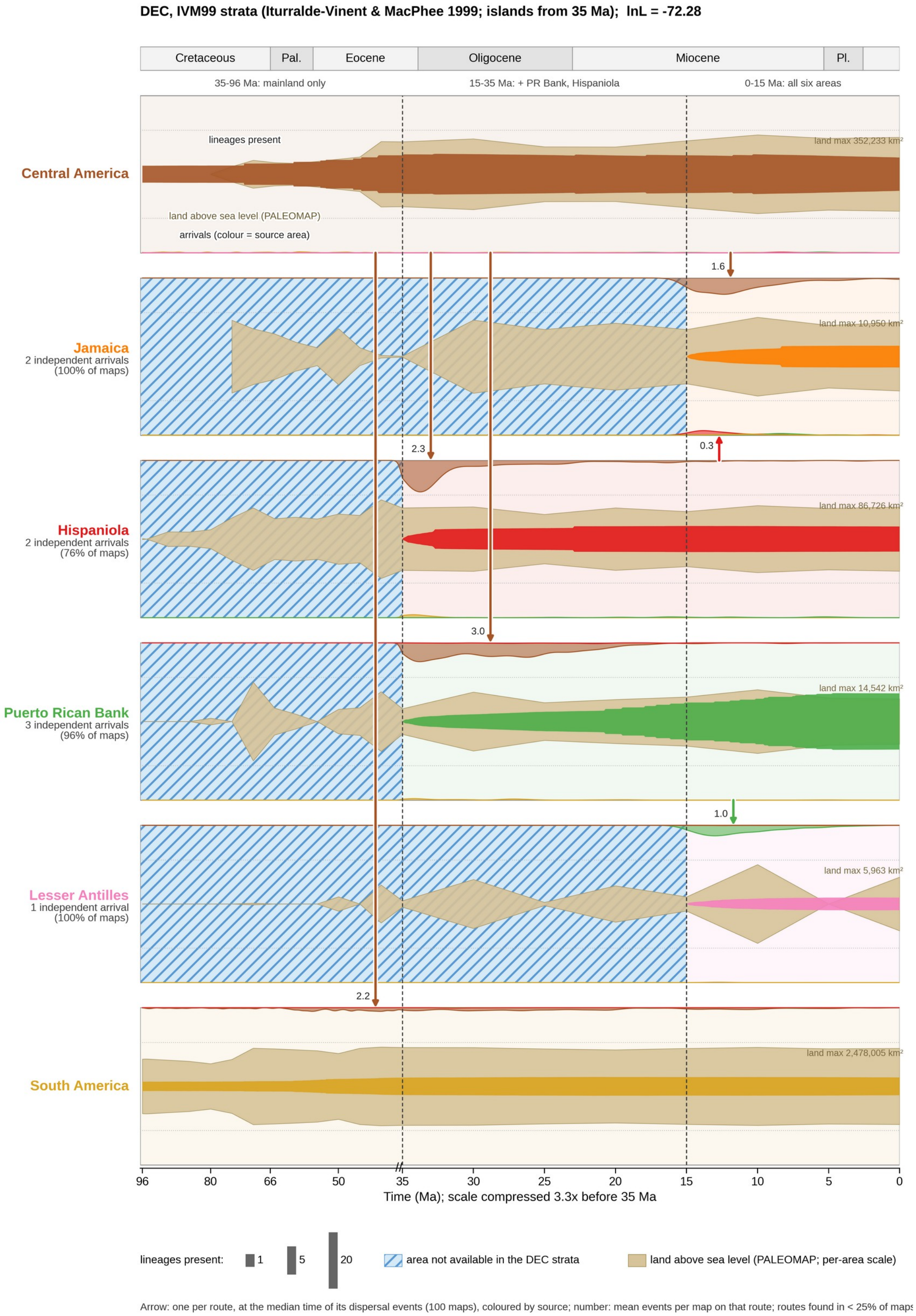

DEC, IVM99 strata (Iturralde-Vinent & MacPhee 1999; islands from 35 Ma); lnL = -72.28
Cretaceous
Pal.
Eocene
Oligocene
Miocene
Pl.
35-96 Ma: mainland only
15-35 Ma: + PR Bank, Hispaniola
0-15 Ma: all six areas
Central America
lineages present
land above sea level (PALEOMAP)
arrivals (colour = source area)
land max 352,233 $km^2$
1.6
Jamaica
2 independent arrivals
(100% of maps)
land max 10,950 $km^2$
2.3
0.3
Hispaniola
2 independent arrivals
(76% of maps)
land max 86,726 $km^2$
3.0
Puerto Rican Bank
3 independent arrivals
(96% of maps)
land max 14,542 $km^2$
1.0
Lesser Antilles
1 independent arrival
(100% of maps)
land max 5,963 $km^2$
2.2
South America
land max 2,478,005 $km^2$
96 80 66 50 35 30 25 20 15 10 5 0
Time (Ma); scale compressed 3.3x before 35 Ma
lineages present: 1 5 20
area not available in the DEC strata
land above sea level (PALEOMAP; per-area scale)
Arrow: one per route, at the median time of its dispersal events (100 maps), coloured by source; number: mean events per map on that route; routes found in < 25% of maps

**Figure S18.** Tegmen shape space and the clades of the dated tree (26 specimens; Descriptron v2.8.8 GPA of 99 semilandmarks). (A) PC1 against PC2; (B) PC1-PC3, axes to scale. Each specimen is shown by its tegmen, cut from its photograph along its hand-corrected outline and drawn in a common orientation (apex left), with its voucher code; colours give the six clades with at least two tegmina. In (A), envelopes join the members of each clade. Labels give how many of a clade's tegmina were assigned back to it in leave-one-out identification on PC1-5 (recognisability) and the result of the test of the clade against all other tegmina (PERMANOVA with Benjamini-Hochberg q across the six clades; distinctiveness): bold envelope and star, $q < 0.05$; dashed envelope, not significant after correction. The tegmina of *C. brunnea*, *C.* cf. *nana* and *Dozierana* sp., none of which was assigned back, are joined to their centroid by dashed lines. In (B), the translucent hull encloses the *C. maculifrons* complex, the only clade that differed from all other tegmina. *Colpoptera* sp. JNC1 and *Ugoa glauca* are each represented by a single tegmen. The first two or three principal components do not show all of the separation used in the identification, which is on PC1-5. The tegmina of *C. acinaces* and *C. falx* are from photographs of their holotypes, courtesy of B.W. Bahder. Plotted with descriptron_morphospace_plot.py (this study; https://doi.org/10.5281/zenodo.24200977) from the Descriptron output.

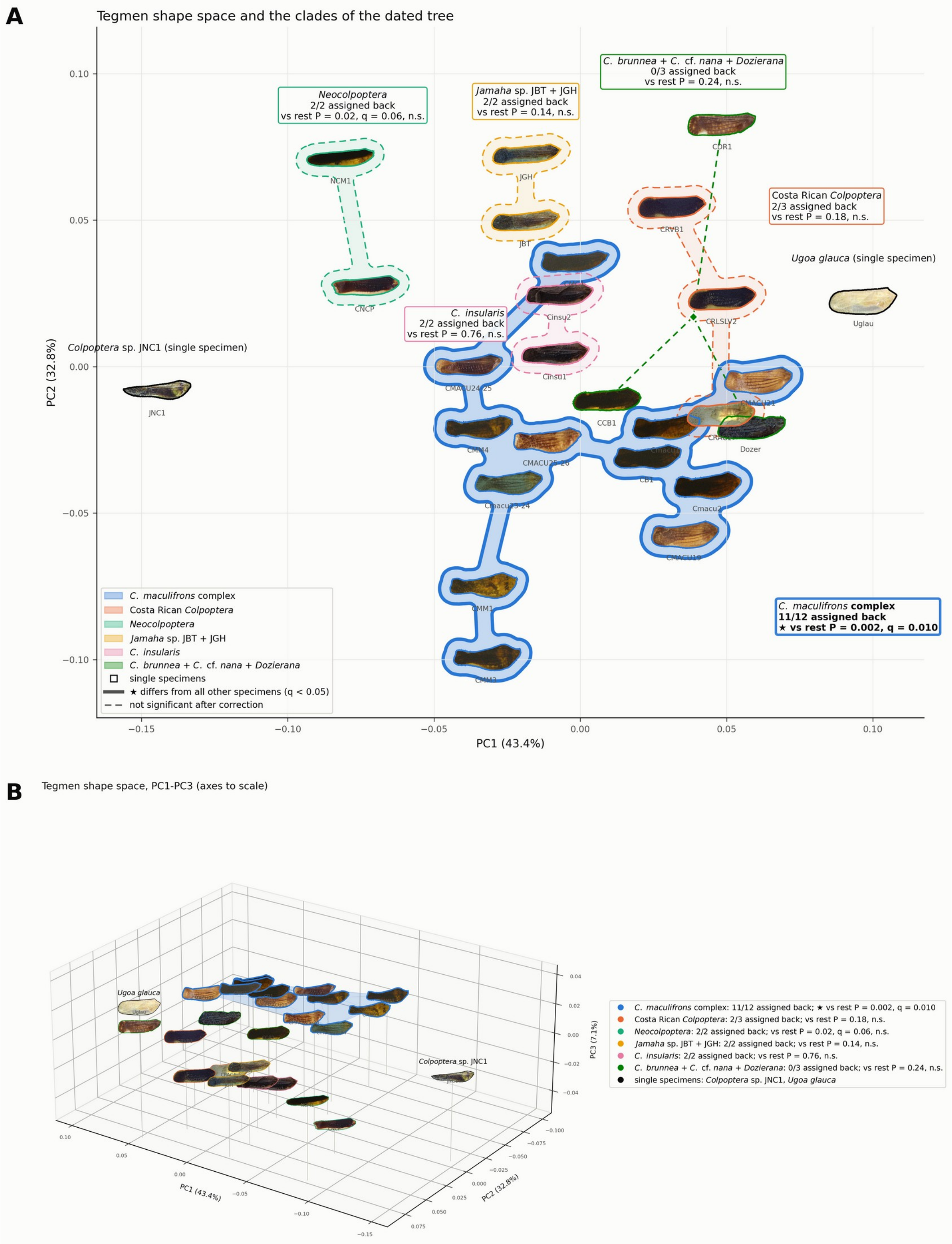

**Figure S19.** Placement of JNC2 by tegmen shape (27 tegmina: the 26 of Fig. S18 and JNC2, which is not in the dated tree; Descriptron v2.8.8 GPA of 99 semilandmarks re-run on all 27). PC1 against PC2, drawn as in Fig. S18A, with JNC2 grouped with *Jamaha* sp. JBT and JGH, as in the ASTER tree. Labels give how many of a clade's tegmina were assigned back to it in leave-one-out identification on PC1-5 and the test of the clade against all other tegmina (PERMANOVA with Benjamini-Hochberg q across the six clades): bold envelope and star, $q < 0.05$; dashed envelope, not significant after correction. JNC2 was also assigned to *Jamaha* when it was grouped with *C. insularis* (Table S6H). The tegmina of *C. acinaces* and *C. falx* are from photographs of their holotypes, courtesy of B.W. Bahder. Plotted with descriptron_morphospace_plot.py (this study; https://doi.org/10.5281/zenodo.24200977).

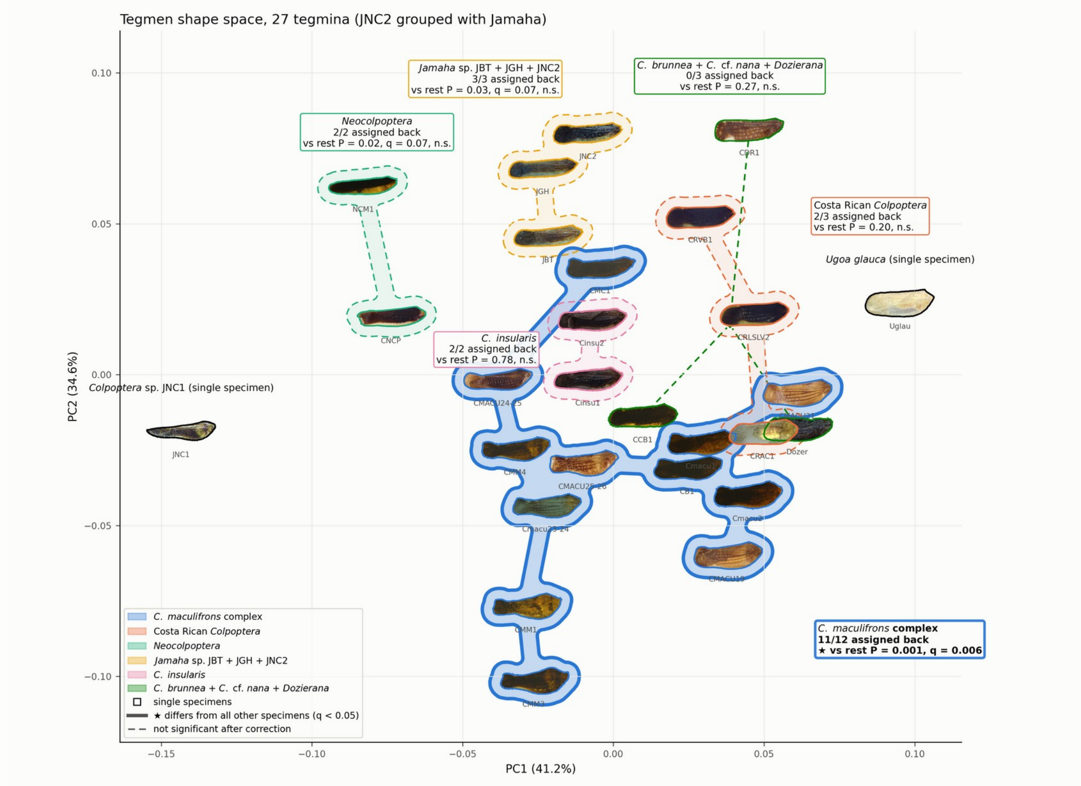

#### Supporting tables

**Table S1.** Specimen data: voucher, taxon, locality, coordinates, collection date, preservation mode, UCE loci recovered, and matrix membership.

| Voucher | Taxon | Authority | Country | Locality | Lat. | Long. | Collected | Preservation | UCE loci | Taxon sets | Closest GenBank COI |
|---|---|---|---|---|---|---|---|---|---|---|---|

| | | | | | | | | | | | **(identity)** |
|---|---|---|---|---|---|---|---|---|---|---|---|
| NCM1 | Neocolpoptera monticolens | Dozier, 1931 | Puerto Rico | Bosque estatal Maricao Road to boys correctional camp | 18.15 | -67.05 | vii-21-2019 | ethanol | 2755 | 39 | |
| CB1 | Colpoptera maculifrons carinata | Dozier in Wolcott, 1936 | Puerto Rico | Bosque estatal Maricao Road to boys correctional camp | 18.15 | -67.05 | vii-21-2019 | ethanol | 2750 | 39, 23, 9 | |
| CMM3 | Colpoptera maculifrons maculata | Dozier, 1931 | Puerto Rico | Bosque estatal 2 km north of ranger station sweeping. | 17.97 | -66.92 | June/15/2021 | ethanol | 2710 | 39, 23, 9 | |
| CDR1 | Colpoptera cf. nana | Dozier, 1931 | Dominican Republic | Juncalito, ~1000m | 18.47 | -70.64 | xi-3-4-2007 | pinned | 2676 | 39 | |
| NCP1 | Neocolpoptera nemonticolens | Caldwell, 1951 | Puerto Rico | Carite State Forest | 18.1 | -66.05 | 10/3/2009 | pinned | 2671 | 39 | |
| CCB1 | Colpoptera cf. brunnea | Muir, 1924 | Puerto Rico | Bosque estatal Maricao Road to boys correctional camp | 18.15 | -67.05 | vii-21-2019 | ethanol | 2656 | 39 | |
| CMM7 | Colpoptera maculifrons maculata | Dozier, 1931 | Puerto Rico | carite state forest | 18.1 | -66.05 | 10/3/2009 | pinned | 2647 | 39, 23, 9 | |
| CMM5 | Colpoptera maculifrons maculata | Dozier, 1931 | Puerto Rico | Cerro Monte Pirata | 18.12 | -65.45 | 11/18/2007 | pinned | 2645 | 39, 23, 9 | |
| Cmacu2 | Colpoptera maculifrons maculifrons | Muir, 1924 | Puerto Rico | Camino de Pedernales Carr. 307 km 2.4 | 18.02 | -67.19 | 5/31/2021 | ethanol | 2641 | 39, 23, 9 | |
| CMM1 | Colpoptera maculifrons maculata | Dozier, 1931 | Puerto Rico | Bosque estatal 2 km north of ranger station sweeping. | 17.97 | -66.92 | June/15/2021 | ethanol | 2448 | 39, 23, 9 | |
| CMC1 | Colpoptera maculifrons carinata | Dozier in Wolcott, 1936 | Puerto Rico | Bosque estatal Maricao Road to boys correctional camp | 18.15 | -67.05 | vii-28-2021 | ethanol | 2238 | 39, 23, 9 | |
| CR_LSLV_2 | Colpoptera falx | Bahder & Bartlett, 2025 | Costa Rica | La Selva Biological Station | 10.431269 | -84.005961 | 2019 | ethanol | 2043 | 39 | PP780002.1 (99.3%) |
| Cmacu16 | Colpoptera maculifrons maculifrons | Muir, 1924 | Puerto Rico | Bosque estatal maricao | 18.15 | -67.05 | 9/9/2006 | pinned | 1921 | 39, 23, 9 | |
| CRAC1 | Colpoptera stonei | Bahder & Bartlett, 2024 | Costa Rica | Almonds and Corals Lodge, near Manzanillo, Limón | | | 2019 | ethanol | 1895 | 39 | PP378885.1 (100.0%) |
| CR_LSLV_3 | Colpoptera falx | Bahder & Bartlett, 2025 | Costa Rica | La Selva Biological Station | 10.431269 | -84.005961 | 2019 | ethanol | 1592 | 39 | PP780002.1 (99.4%) |
| Blad | Bladina sp. | Stål, 1859 | Panama | Farallion beach access rd. 08.416N080.065W 72m | 8.42 | -80.07 | viii-17-2005 | pinned | 1255 | 39 | |
| Cmacu1 | Colpoptera maculifrons maculifrons | Muir, 1924 | Puerto Rico | Camino de Pedernales Carr. 307 km 2.4 | 18.02 | -67.19 | 5/31/2021 | ethanol | 1109 | 39, 23, 9 | |
| CR_VB_1 | Colpoptera acinaces | Bahder & Bartlett, 2025 | Costa Rica | near Hotel Villa Blanca | 10.203231 | -84.485094 | 2019 | ethanol | 891 | 39 | PV232737.1 (100.0%) |
| CMM4 | Colpoptera maculifrons maculata | Dozier, 1931 | Puerto Rico | Bosque estatal 2 km north of ranger station sweeping. | 17.97 | -66.92 | June/15/2021 | ethanol | 698 | 39, 23 | |
| CR_Guatuso | Colpoptera zalomi | Bahder & Bartlett, 2026 | Costa Rica | Guatuso | | | 2019 | ethanol | 650 | 39 | PX913410.1 (100.0%) |
| JNC1 | Colpoptera sp. | Burmeister, 1835 | Jamaica | ca. 6kmN Quick Step, nr Come | 18.2 | -77.8 | xii-13-1975 | pinned | 555 | 39, 23 | |

| | | | | | | | | | | |
|---|---|---|---|---|---|---|---|---|---|---|
| | | | | Night Cave | | | | | | |
| Cmacu19 | Colpoptera maculifrons maculifrons | Muir, 1924 | British Virgin Islands | Guana Island, 0-80m | 18.45 | -64.72 | vii/1-14/1984 | pinned | 449 | 39, 23 |
| JGH | Colpoptera sp. | Burmeister, 1835 | Jamaica | Hardwar Gap "Green Hills" | 18.1 | -76.3 | vii-24-25-1975 | pinned | 389 | 39 |
| Cinsu2 | Colpoptera insularis | Dozier, 1931 | Dominican Republic | Cienega: ROad towards Cachole night coll. (Hg & UV lights) | 18.21 | -71.1 | vi-7-2008 | pinned | 386 | 39 |
| Cmacu21 | Colpoptera maculifrons maculifrons | Muir, 1924 | British Virgin Islands | Tortola Island, Mt. Sage Nat. Park,490m | 18.43 | -64.62 | vii/7-8/1985 | pinned | 329 | 39, 23 |
| Cmacu22 | Colpoptera maculifrons maculifrons | Muir, 1924 | British Virgin Islands | Virgin Gorda, The Baths | 18.45 | -64.37 | iii/30/1958 | pinned | 297 | 39, 23 |
| Cmacu23-24 | Colpoptera maculifrons maculifrons | Muir, 1924 | US Virgin Islands | St. Croix, Let. | 17.74 | -64.93 | ii-5-1940 | pinned | 274 | 39, 23 |
| Bioll | Biolleyana sp. | Distant, 1909 | Panama | 8-10km N El LLano, 16rd. km E Chepo. 09.293N078.978W 472m | 9.29 | -78.98 | viii-16-2005 | pinned | 234 | 39 |
| Uglau | Ugoa glauca | Fennah, 1945 | Trinidad | St. Augustine | 10.65 | -61.25 | iii-1949 | pinned | 218 | 39 |
| JBT | Jamaha sp. | Gnezdilov & O'Brien, 2008 | Jamaica | Browns Town, 1mile n. of waterimount. | 18.36 | -77.45 | 6-vi-1975 | pinned | 187 | 39 |
| Vutina | Vutina sp. | Stål, 1862 | Peru | Nazareth, elev. 1000' | -6.0 | -76.0 | v-26-1970 | pinned | 181 | 39 |
| CB2 | Colpoptera brunnea | Muir, 1924 | Puerto Rico | Miradero forest | 18.2 | -67.14 | IX/16/2009 | pinned | 166 | 39 |
| CMM10 | Colpoptera maculifrons maculata | Dozier, 1931 | Puerto Rico | Caja de Muertos Isl. | 17.96 | -66.53 | xii-5-1947 | pinned | 170 | 39, 23 |
| Cmacu24-25 | Colpoptera maculifrons maculifrons | Muir, 1924 | Dominica | Ridgefield, 1200ft | 15.42 | -61.37 | i-1940 | pinned | 122 | 39, 23 |
| Dozer | Dozierana gibbicollis | (Dozier, 1931) | Haiti | Pt. au. Pr. | 18.54 | -72.34 | Feb. ??? | pinned | 122 | 39 |
| Cinsu1 | Colpoptera insularis | Dozier, 1931 | Dominican Republic | Cienega: ROad towards Cachole night coll. (Hg & UV lights) | 18.21 | -71.1 | vi-7-2008 | pinned | 123 | 39 |
| Cmacu25-26 | Colpoptera maculifrons maculata | Dozier, 1931 | British Virgin Islands | Anegada, West End | 18.47 | -64.33 | vi-4-1966 | pinned | 96 | 39, 23 |
| JNC2 | Colpoptera sp. | Burmeister, 1835 | Jamaica | | 18.2 | -77.8 | xii-13-1975 | pinned | 43 | 39 |
| CMC4 | Colpoptera maculifrons carinata | Dozier in Wolcott, 1936 | Puerto Rico | Carite Mtns. 2200ft. | 18.1 | -66.05 | x-2-1947 | pinned | 93 | 23 |
| Cmacu20 | Colpoptera maculifrons maculifrons | Muir, 1924 | British Virgin Islands | Guana Island, 0-80m | 18.43 | -64.72 | vii/5-23/1985 | pinned | 74 | 23 |
| jnew1 | Jamaha sp. | Gnezdilov & O'Brien, 2008 | Jamaica | Newcastle | | | x-1950 | pinned | 70 | |
| Cmacu23 | Colpoptera maculifrons maculifrons | Muir, 1924 | US Virgin Islands | St. Thomas , ex. fruit fly trap | 18.34 | -64.93 | vii-10-1958 | pinned | 41 | 23 |
| CMM9 | Colpoptera maculifrons maculata | Dozier, 1931 | US Virgin Islands | St. Thomas | 18.34 | -64.93 | ii/28/1947 | pinned | 34 | 23 |
| CMM8 | Colpoptera maculifrons maculata | Dozier, 1931 | US Virgin Islands | St. Thomas | 18.34 | -64.93 | ii/30/1947 | pinned | 19 | 23 |
| - | Zanna intricata | (Walker, 1858) | | | | | | | | 39 |

Taxon sets: 39-, 23- and 9-taxon UCE analyses. The full table, with municipality, genome identifiers and notes on each identification, is supplied as a spreadsheet (Table_S1_specimens_authorities.xlsx).

**Table S2.** Assembly statistics for all 44 sequenced specimens and the published *Zanna intricata* genome, and candidate gene scan results.

| Assembly | Scaffolds | Total (Mbp) | N50 (bp) | Largest scaffold (bp) |
| --- | --- | --- | --- | --- |
| a15cmm9scaffold | 35554 | 9.0 | 262 | 59281 |
| a16cb2scaffolds | 83906 | 25.0 | 271 | 11513 |
| b15cmm8scaffold | 6282 | 1.7 | 266 | 3412 |
| b16crvb1scaffol | 277957 | 92.6 | 302 | 24556 |
| bladscaffolds | 905402 | 299.3 | 312 | 15526 |
| c15jbtscaffolds | 125176 | 37.8 | 276 | 79943 |
| c16cmm4scaffold | 160503 | 49.2 | 283 | 15651 |
| cb1uprmscaffold | 867976 | 871.0 | 1714 | 64840 |
| ccb1uprmscaffol | 1038961 | 674.9 | 921 | 51805 |
| cdr1scaffolds | 1024927 | 475.0 | 509 | 27291 |
| cinsu1scaffolds | 82070 | 22.5 | 269 | 36982 |
| cinsu2scaffolds | 316408 | 91.2 | 283 | 19802 |
| cmacu16uprmscaf | 1219652 | 448.7 | 373 | 69626 |
| cmacu19scaffold | 312515 | 90.0 | 281 | 59463 |
| cmacu1uprmscaff | 542957 | 192.0 | 336 | 67096 |
| cmacu21scaffold | 181641 | 53.1 | 278 | 75054 |
| cmacu22scaffold | 217916 | 61.4 | 275 | 24578 |
| cmacu2324scaffo | 290829 | 63.0 | 261 | 38628 |
| cmacu2genome | 1309448 | 614.7 | 540 | 67096 |
| cmc1genome | 1063041 | 426.3 | 411 | 77576 |
| cmc4scaffolds | 74204 | 18.7 | 262 | 80060 |
| cmm10scaffolds | 204850 | 55.4 | 275 | 21064 |
| cmm1scaffolds | 839183 | 311.2 | 361 | 67094 |
| cmm3genome | 4206881 | 1438.3 | 727 | 50456 |
| cmm5genome | 1467443 | 849.4 | 811 | 190843 |
| cmm7genome | 1474451 | 717.5 | 629 | 22604 |
| crac1scaffolds | 980746 | 378.8 | 376 | 37623 |
| crlslv2scaffold | 884182 | 330.7 | 357 | 22716 |
| crlslv3scaffold | 653920 | 236.4 | 337 | 41957 |
| d15jnc2scaffold | 2519100 | 1118.1 | 465 | 83798 |
| d16crguatusosca | 189212 | 59.5 | 288 | 15877 |
| dozerscaffolds | 324649 | 95.6 | 278 | 92005 |
| e15cmacu2425sca | 111187 | 33.9 | 277 | 43971 |
| e16biolleyanasc | 128247 | 41.6 | 284 | 18397 |
| f15cmacu23scaff | 18441 | 4.6 | 263 | 6302 |
| g15cmacu2526sca | 48460 | 13.4 | 262 | 10074 |
| h15cmacu20scaff | 108938 | 31.1 | 278 | 15478 |
| jghscaffolds | 251667 | 73.8 | 281 | 30701 |
| jnc1scaffolds | 328863 | 97.2 | 281 | 26934 |
| jnew1scaffolds | 200845 | 58.0 | 273 | 45341 |
| ncm1genome | 1218873 | 723.1 | 855 | 63765 |
| ncp1genome | 1599005 | 759.4 | 540 | 65113 |
| uglauscaffolds | 125676 | 35.7 | 269 | 10434 |
| vutinascaffolds | 405146 | 116.0 | 283 | 36508 |
| zannascaffolds | 556451 | 2129.6 | 9769 | 143077 |

A. Assembly statistics (SPAdes) for each sequenced specimen, before human contigs were removed. Kraken2 classified 98.6% of the length of the JNC2 assembly (contigs of at least 200 bp) as human; in the other 43 assemblies human contigs made up at most 11.0% of the length (CMM8), and less than 1% in 32 of them. Human contigs were removed from the assemblies deposited in GenBank (JNC2: 15.5 Mbp in 54,303 contigs remain).

B. Candidate gene scan, summary by functional category (Appendix S1.5).

| Functional category | Reference proteins (n queries) | Loci in ≥5 taxa | Within-ortholog divergence (%) | Subspecies signal? |
| --- | --- | --- | --- | --- |
| P450 detoxification (Clan 2, 3, 4, mito) | 25 | CYP6CW1, CYP6FK2, CYP6CS1 + 5 others | 0.5–7.0 | No |
| Pigmentation (melanin/sclerotization) | 10 | yellow (3 queries) | 0–6.3 | No |
| Genitalic morphology (segment identity/signaling) | 8 | abdominal-B, Wnt | 0–3.2 | No |

| | | | | |
|---|---|---|---|---|
| Patterning/regulatory (morphogen signaling) | 5 | hedgehog | 0.5–4.9 | No |

**Table S3.** Hudson's FST between *C. maculifrons* morphs and between localities, from the eight individuals with at least 40% SNP coverage. Negative values indicate no differentiation.

| comparison | group1 | group2 | n1 | n2 | SNPs | Fst |
|---|---|---|---|---|---|---|
| morph | carinata | maculata | 2 | 4 | 1115 | 0.0295 |
| morph | carinata | maculifrons | 2 | 2 | 417 | -0.0544 |
| morph | maculata | maculifrons | 4 | 2 | 757 | -0.0657 |
| locality | PR: Guanica | PR: Maricao | 2 | 3 | 872 | 0.0941 |

A. Hudson's FST (ratio of averages) between morphs and localities.

B. Pairwise differences between individuals from the same locality, over shared SNPs.

| locality | ind1 | ind2 | morph1 | morph2 | same_morph | shared_SNPs | pct_diff |
|---|---|---|---|---|---|---|---|
| PR: Guanica | cmm1scaffolds | cmm3genome | maculata | maculata | True | 1989 | 18.4 |
| PR: Maricao | cb1uprmscaffold | cmacu16uprmscaf | carinata | maculifrons | False | 1426 | 28.75 |
| PR: Maricao | cb1uprmscaffold | cmc1genome | carinata | carinata | True | 1735 | 30.32 |
| PR: Maricao | cmacu16uprmscaf | cmc1genome | maculifrons | carinata | False | 986 | 29.92 |

**Table S4.** Mantel correlations between genetic and geographic distance, with the peripheral populations removed individually and together (9,999 permutations). Sample sizes given as nuclear / COI.

| Data set | n (nuclear / COI) | Nuclear r | Nuclear P | COI r | COI P |
|---|---|---|---|---|---|
| All 23 taxa, with the Jamaican outgroup JNC1 | 23 / - | 0.771 | 0.004 | - | - |
| C. maculifrons complex | 22 / 20 | 0.170 | 0.100 | 0.494 | 0.019 |
| Complex without St. Croix | 21 / 19 | 0.222 | 0.054 | 0.610 | 0.026 |
| Complex without Dominica | 21 / 19 | 0.210 | 0.005 | 0.056 | 0.220 |
| Core (without St. Croix and Dominica) | 20 / 18 | 0.260 | 0.002 | -0.022 | 0.527 |

**Table S5.** Log-likelihoods of the time-stratified BioGeoBEARS analyses under the PALEOMAP, GrANoLA (with and without the South American corridor) and IVM99 strata, and of the reference analysis without strata, for DEC, DEC+J, DIVALIKE and DIVALIKE+J; same tree, data and dispersal multipliers throughout.

| Time-stratification scheme (log-likelihood) | DEC | DECj | DIVALIKE | DIVALIKEj | DEC weight (geological schemes) |
| --- | --- | --- | --- | --- | --- |
| PALEOMAP (Scotese & Wright 2018) | -48.61 | -46.64 | -46.65 | -45.23 | 1.0 |
| GrANoLA (Montheil et al. 2025) | -65.89 | -62.87 | -65.30 | -63.61 | 3.1e-08 |
| GrANoLA, no corridor | -65.92 | -63.08 | -65.24 | -63.78 | 3.1e-08 |
| IVM99 (Iturralde-Vinent & MacPhee 1999; Robinson 1994) | -72.28 | -69.49 | -74.50 | -71.65 | 5.3e-11 |
| reference: no time strata | -41.05 | -33.46 | | | |

Weight: relative likelihood of the DEC fit among the four geological schemes.

**Table S6.** Models of tegmen shape evolution (26 specimens, one per tip of the dated tree; see Materials and Methods): (A) phylogenetic signal (Kmult); (B) single-rate models fitted to each shape principal component (dAICc and Akaike weight; b, a parameter at its bound, as OU with alpha at its lower bound, which is BM); (C) multi-regime models on shape PC1 and PC2: SURFACE, and the *C. maculifrons* complex against all other taxa, with the per-group rates of the BMS model; (D) the fastest internal branches under variable-rate Brownian motion; (E) the best-fitting model for each principal component among all models fitted to it, with the next best and Brownian motion (dAICc); (F) tegmen shape by clade of the dated tree (leave-one-out assignment, nearest other clade, Procrustes distance to the mean shape, each clade against all other tegmina by PERMANOVA (Benjamini-Hochberg q across the six clades) and by phylogenetic GLS, and the overall PERMANOVA); (G) pairwise PERMANOVA of outline shape between clades, with the smallest P attainable for each pair of sample sizes; (H) the placement of JNC2, which is not in the dated tree, by tegmen shape (27 tegmina; leave-one-out assignment with JNC2 grouped with *Jamaha* sp. JBT and JGH or with *C. insularis*, and each clade against all other tegmina by PERMANOVA); the complex, the *C. maculifrons* complex. The models in (C) standardise the scores, which shifts the AICc of every model by the same amount; for (E) they were placed on the scale of (B) through the Brownian motion fit common to both (the white-noise fits, also in both, then agree).

#### A. Phylogenetic signal

| trait set | Kmult | P | Z |
|---|---|---|---|
| tegmen colour pattern (578 cell features) | 0.373 | 0.014 | 2.34 |
| tegmen shape PC1-6 (95% of shape variance) | 0.631 | 0.001 | 7.13 |
| tegmen outline (198 Procrustes coordinates) | 0.607 | 0.001 | 6.57 |
| outline descriptors (aspect ratio, length/height, extent, solidity) | 0.827 | 0.001 | 9.76 |

#### B. Single-rate models per shape principal component

| PC | % shape variance | BM dAICc (w) | OU dAICc (w) | EB dAICc (w) | lambda dAICc (w) | white dAICc (w) | best |
|---|---|---|---|---|---|---|---|
| PC1 | 43.4 | 0.00 (0.53) | 2.57 (0.15) b | 2.37 (0.16) | 2.57 (0.15) b | 8.43 (0.01) | BM |
| PC2 | 32.8 | 3.39 (0.11) | 0.00 (0.61) | 5.96 (0.03) b | 2.25 (0.20) | 5.09 (0.05) | OU |
| PC3 | 7.1 | 4.19 (0.06) | 0.00 (0.48) | 6.76 (0.02) b | 1.27 (0.25) | 1.83 (0.19) | OU |
| PC4 | 4.7 | 3.62 (0.09) | 2.57 (0.16) | 6.19 (0.03) b | 2.57 (0.16) b | 0.00 (0.57) | white |
| PC5 | 3.8 | 3.58 (0.08) | 2.15 (0.17) | 6.15 (0.02) b | 1.37 (0.24) | 0.00 (0.49) | white |
| PC6 | 2.9 | 10.61 (0.00) | 2.43 (0.19) | 13.18 (0.00) b | 2.57 (0.18) b | 0.00 (0.63) | white |

#### C. Multi-regime models

| shape axis | model | k | logLik | AICc | dAICc | weight | note |
|---|---|---|---|---|---|---|---|
| PC1 (43%) | BM | 2 | -32.17 | 68.86 | 0.0 | 0.55 | |
| PC1 (43%) | OU1 | 3 | -33.11 | 73.32 | 4.46 | 0.059 | |
| PC1 (43%) | white noise | 2 | -36.38 | 77.29 | 8.43 | 0.008 | |
| PC1 (43%) | white noise by group | 3 | -36.38 | 79.85 | 10.98 | 0.002 | |
| PC1 (43%) | SURFACE | 7 | -25.3 | 70.82 | 1.96 | 0.206 | |
| PC1 (43%) | OUM | 4 | -32.73 | 75.36 | 6.5 | 0.021 | |
| PC1 (43%) | BMS | 3 | -32.17 | 71.43 | 2.57 | 0.152 | sigma2 complex 0.0237; sigma2 other taxa 0.0235 |
| PC2 (33%) | BM | 2 | -35.53 | 75.59 | 10.16 | 0.005 | |
| PC2 (33%) | OU1 | 3 | -32.57 | 72.24 | 6.81 | 0.025 | |
| PC2 (33%) | white noise | 2 | -36.38 | 77.29 | 11.86 | 0.002 | |
| PC2 (33%) | white noise by group | 3 | -29.17 | 65.43 | 0.0 | 0.739 | |
| PC2 (33%) | SURFACE | 6 | -28.46 | 73.34 | 7.91 | 0.014 | |
| PC2 (33%) | OUM | 4 | -29.02 | 67.95 | 2.52 | 0.21 | |
| PC2 (33%) | BMS | 3 | -34.07 | 75.23 | 9.8 | 0.005 | sigma2 complex 0.0464; sigma2 other taxa 0.0176 |

#### D. Fastest internal branches (variable-rate Brownian motion)

| shape axis | branch to clade | tips | rate / median |
| --- | --- | --- | --- |
| PC1 | C. m. maculifrons (6), C. m. maculata (4), C. m. carinata (2), Colpoptera sp. JNC1, C. falx, C. acinaces, C. stonei | 16 | 11.2 |
| PC1 | C. m. maculifrons (6), C. m. maculata (4), C. m. carinata (2), Colpoptera sp. JNC1 | 13 | 7.0 |
| PC1 | C. m. maculifrons (6), C. m. maculata (4), C. m. carinata (2), Colpoptera sp. JNC1, C. falx, C. acinaces, C. stonei, Neocolpoptera monticolens, Neocolpoptera nemonticolens | 18 | 6.5 |
| PC1 | C. m. maculifrons (2) | 2 | 5.7 |
| PC2 | C. m. maculata (2) | 2 | 4.7 |
| PC2 | C. m. maculata (3) | 3 | 1.9 |
| PC2 | C. m. maculifrons (2), C. m. carinata | 3 | 1.5 |
| PC2 | C. m. maculifrons (6), C. m. maculata (4), C. m. carinata (2) | 12 | 1.4 |

#### E. Best-fitting model per shape principal component

| shape PC | % of shape variance | models compared | best model | Akaike weight | next best (dAICc) | Brownian motion (dAICc) |
| --- | --- | --- | --- | --- | --- | --- |
| PC1 | 43.4 | 9 | Brownian motion | 0.39 | SURFACE regimes (2.0) | 0.0 |
| PC2 | 32.8 | 9 | one mean for the complex and one for all other taxa, no phylogenetic structure (white noise by group) | 0.73 | separate OU optimum for the complex (OUM; half-life 4.5 Myr) (2.5) | 10.2 |
| PC3 | 7.1 | 5 | one OU optimum (half-life 16.0 Myr) | 0.48 | Pagel's lambda (0.50) (1.3) | 4.2 |
| PC4 | 4.7 | 5 | white noise (no phylogenetic structure) | 0.57 | one OU optimum (half-life 0.8 Myr) (2.6) | 3.6 |
| PC5 | 3.8 | 5 | white noise (no phylogenetic structure) | 0.49 | Pagel's lambda (0.36) (1.4) | 3.6 |
| PC6 | 2.9 | 5 | white noise (no phylogenetic structure) | 0.63 | one OU optimum (half-life 5.0 Myr) (2.4) | 10.6 |

#### F. Tegmen shape by clade of the dated tree

| clade | tegmina | assigned to own clade (leave-one-out) | nearest other clade | Procrustes distance to mean shape | clade vs all other tegmina, PERMANOVA R2 (P; q) | clade vs all other taxa, PGLS R2 (P) |
| --- | --- | --- | --- | --- | --- | --- |
| C. maculifrons complex | 12 | 11/12 | C. insularis | 0.044-0.108 | 0.17 (0.002; q 0.010) | 0.031 (0.53) |
| Costa Rican Colpoptera | 3 | 2/3 | C. brunnea + C. cf. nana + Dozierana | 0.066-0.075 | 0.06 (0.179; q 0.268) | 0.033 (0.50) |
| Neocolpoptera | 2 | 2/2 | Jamaha (JBT + JGH) | 0.097-0.111 | 0.13 (0.021; q 0.065) | 0.042 (0.38) |
| Jamaha (JBT + JGH) | 2 | 2/2 | C. insularis | 0.058-0.081 | 0.07 (0.145; q 0.268) | 0.019 (0.78) |
| C. insularis | 2 | 2/2 | Costa Rican Colpoptera | 0.040-0.043 | 0.02 (0.763; q 0.763) | 0.011 (0.91) |
| C. brunnea + C. cf. nana + Dozierana | 3 | 0/3 | Costa Rican Colpoptera | 0.051-0.102 | 0.05 (0.241; q 0.290) | 0.008 (0.98) |
| JNC1 | 1 | - | - | 0.149 | - | - |

| | | | | | | |
|---|---|---|---|---|---|---|
| Ugoa glauca | 1 | - | - | 0.110 | - | - |
| All six clades, outline shape | 24 | R2 0.50, P 0.0001; assigned 19/24 (79%, 95% CI 60-91%; chance 17%) | | | | |
| All six clades, outline descriptors | 24 | R2 0.69, P 0.0001; assigned 17/24 (71%, 95% CI 51-85%; chance 17%) | | | | |
| All six clades, colour pattern | 24 | R2 0.31, P 0.0129; assigned 14/24 (58%, 95% CI 39-76%; chance 17%) | | | | |
| JGH with C. insularis (concatenated-tree grouping), outline shape | 23 | R2 0.45, P 0.0002; assigned 18/23 (78%, 95% CI 58-90%; chance 20%) | | | | |

### G. Pairwise comparisons of tegmen shape between clades

| clade A | clade B | tegmina A/B | R2 | P | q (BH) | smallest attainable P |
|---|---|---|---|---|---|---|
| C. brunnea + C. cf. nana + Dozierana | C. insularis | 3/2 | 0.26 | 0.400 | 0.429 | 0.100 |
| C. brunnea + C. cf. nana + Dozierana | C. maculifrons complex | 3/12 | 0.19 | 0.042 | 0.157 | 0.002 |
| C. brunnea + C. cf. nana + Dozierana | Costa Rican Colpoptera | 3/3 | 0.10 | 0.800 | 0.800 | 0.050 |
| C. brunnea + C. cf. nana + Dozierana | Jamaha (JBT + JGH) | 3/2 | 0.37 | 0.200 | 0.333 | 0.100 |
| C. brunnea + C. cf. nana + Dozierana | Neocolpoptera | 3/2 | 0.54 | 0.100 | 0.214 | 0.100 |
| C. insularis | C. maculifrons complex | 2/12 | 0.16 | 0.077 | 0.214 | 0.011 |
| C. insularis | Costa Rican Colpoptera | 2/3 | 0.36 | 0.300 | 0.385 | 0.100 |
| C. insularis | Jamaha (JBT + JGH) | 2/2 | 0.80 | 0.333 | 0.385 | 0.167 |
| C. insularis | Neocolpoptera | 2/2 | 0.63 | 0.333 | 0.385 | 0.167 |
| C. maculifrons complex | Costa Rican Colpoptera | 12/3 | 0.24 | 0.011 | 0.055 | 0.002 |
| C. maculifrons complex | Jamaha (JBT + JGH) | 12/2 | 0.31 | 0.011 | 0.055 | 0.011 |
| C. maculifrons complex | Neocolpoptera | 12/2 | 0.37 | 0.011 | 0.055 | 0.011 |
| Costa Rican Colpoptera | Jamaha (JBT + JGH) | 3/2 | 0.52 | 0.200 | 0.333 | 0.100 |
| Costa Rican Colpoptera | Neocolpoptera | 3/2 | 0.66 | 0.100 | 0.214 | 0.100 |
| Jamaha (JBT + JGH) | Neocolpoptera | 2/2 | 0.58 | 0.333 | 0.385 | 0.167 |

### H. Placement of JNC2 by tegmen shape (27 tegmina)

| clade (27 tegmina; JNC2 with Jamaha) | tegmina | assigned to own clade (leave-one-out) | nearest other clade | clade vs all other tegmina, PERMANOVA R2 (P; q) |
|---|---|---|---|---|
| C. maculifrons complex | 12 | 11/12 | C. insularis | 0.18 (0.001; q 0.006) |
| Costa Rican Colpoptera | 3 | 2/3 | C. brunnea + C. cf. nana + Dozierana | 0.06 (0.195; q 0.293) |
| Neocolpoptera | 2 | 2/2 | Jamaha (JBT + JGH + JNC2) | 0.12 (0.023; q 0.068) |
| Jamaha (JBT + JGH + JNC2) | 3 | 3/3 | C. insularis | 0.10 (0.034; q 0.068) |
| C. insularis | 2 | 2/2 | Costa Rican Colpoptera | 0.02 (0.778; q 0.778) |
| C. brunnea + C. cf. nana + Dozierana | 3 | 0/3 | Costa Rican Colpoptera | 0.05 (0.270; q 0.325) |

| | | | | |
| --- | --- | --- | --- | --- |
| JNC1 | 1 | - | - | - |
| Ugoa glauca | 1 | - | - | - |
| All six clades, outline shape, JNC2 with Jamaha (ASTER placement) | 25 | R2 0.52, P 0.0001; assigned 20/25 (80%, 95% CI 61-91%) | JNC2 assigned to Jamaha (JBT + JGH + JNC2) | |
| All six clades, outline shape, JNC2 with C. insularis (concatenated placement) | 25 | R2 0.48, P 0.0001; assigned 19/25 (76%, 95% CI 57-89%) | JNC2 assigned to Jamaha (JBT + JGH + JNC2) | |

**Table S7.** NCBI accession numbers of the 44 sequenced specimens: the BioSample of each specimen (BioProject PRJNA1563293), to which its raw reads in the Sequence Read Archive (42 specimens) and its whole-genome shotgun assembly are linked, and the GenBank accession of its COI sequence; —, no COI sequence was extracted from the assembly. Taxon names as in Table S1.

| Voucher | Taxon | BioSample | GenBank COI |
| --- | --- | --- | --- |
| NCM1 | Neocolpoptera monticolens | SAMN65393470 | QB397348 |
| CB1 | Colpoptera maculifrons carinata | SAMN65353868 | QB397316 |
| CMM3 | Colpoptera maculifrons maculata | SAMN65353869 | QB397323 |
| CDR1 | Colpoptera cf. nana | SAMN65353870 | QB397318 |
| NCP1 | Neocolpoptera nemonticolens | SAMN65393471 | QB397349 |
| CCB1 | Colpoptera cf. brunnea | SAMN65353871 | QB397317 |
| CMM7 | Colpoptera maculifrons maculata | SAMN65353872 | QB397325 |
| CMM5 | Colpoptera maculifrons maculata | SAMN65353873 | QB397324 |
| Cmacu2 | Colpoptera maculifrons maculifrons | SAMN65353874 | QB397327 |
| CMM1 | Colpoptera maculifrons maculata | SAMN65353875 | QB397321 |
| CMC1 | Colpoptera maculifrons carinata | SAMN65353876 | QB397319 |
| CR_LSLV_2 | Colpoptera falx | SAMN65353877 | QB397329 |
| Cmacu16 | Colpoptera maculifrons maculifrons | SAMN65353878 | QB397326 |
| CRAC1 | Colpoptera stonei | SAMN65353879 | QB397328 |
| CR_LSLV_3 | Colpoptera falx | SAMN65353880 | QB397330 |
| Blad | Bladina sp. | SAMN65353881 | QB397313 |
| Cmacu1 | Colpoptera maculifrons maculifrons | SAMN65353882 | QB397333 |
| CR_VB_1 | Colpoptera acinaces | SAMN65353883 | QB397312 |
| CMM4 | Colpoptera maculifrons maculata | SAMN65353884 | QB397315 |
| CR_Guatuso | Colpoptera zalomi | SAMN65353885 | QB397339 |
| JNC1 | Colpoptera sp. | SAMN65353886 | QB397346 |
| Cmacu19 | Colpoptera maculifrons maculifrons | SAMN65353887 | QB397334 |
| JGH | Colpoptera sp. | SAMN65353888 | QB397345 |
| Cinsu2 | Colpoptera insularis | SAMN65353889 | QB397332 |
| Cmacu21 | Colpoptera maculifrons maculifrons | SAMN65353890 | QB397335 |
| Cmacu22 | Colpoptera maculifrons maculifrons | SAMN65353891 | QB397336 |
| Cmacu23-24 | Colpoptera maculifrons maculifrons | SAMN65353892 | QB397337 |
| Bioll | Biolleyana sp. | SAMN65353893 | QB397342 |
| Uglau | Ugoa glauca | SAMN65353894 | QB397350 |
| JBT | Jamaha sp. | SAMN65353895 | QB397314 |
| Vutina | Vutina sp. | SAMN65353896 | QB397351 |
| CB2 | Colpoptera brunnea | SAMN65353897 | QB397311 |
| CMM10 | Colpoptera maculifrons maculata | SAMN65353898 | QB397322 |
| Cmacu24-25 | Colpoptera maculifrons maculifrons | SAMN65353899 | QB397341 |

| | | | |
| --- | --- | --- | --- |
| Dozer | Dozierana gibbicollis | SAMN65353900 | QB397340 |
| Cinsu1 | Colpoptera insularis | SAMN65353901 | QB397331 |
| Cmacu25-26 | Colpoptera maculifrons maculata | SAMN65353902 | QB397344 |
| JNC2 | Colpoptera sp. | SAMN65353903 | QB397338 |
| CMC4 | Colpoptera maculifrons carinata | SAMN65353904 | QB397320 |
| Cmacu20 | Colpoptera maculifrons maculifrons | SAMN65353905 | — |
| jnew1 | Jamaha sp. | SAMN65353906 | QB397347 |
| Cmacu23 | Colpoptera maculifrons maculifrons | SAMN65353907 | QB397343 |
| CMM9 | Colpoptera maculifrons maculata | SAMN65353908 | QB397310 |
| CMM8 | Colpoptera maculifrons maculata | SAMN65353909 | — |

**Table S1 (full version).** Specimen data as in Table S1, with genome identifiers, municipality and notes on each identification (also supplied as the spreadsheet Table_S1_specimens_authorities.xlsx).

| Voucher | Genome ID | Taxon | Authority | Country | Municipality | Locality | Lat. | Long. | Collected | Preservation | UCE loci | Taxon sets | Closest GenBank COI (identity) | Notes |
| --- | --- | --- | --- | --- | --- | --- | --- | --- | --- | --- | --- | --- | --- | --- |
| NCM1 | ncm1genome | *Neocolpoptera monticolens* | Dozier, 1931 | Puerto Rico | Maricao | Bosque estatal Maricao Road to boys correctional camp | 18.15 | -67.05 | vii-21-2019 | ethanol | 2755 | 39 | | |
| CB1 | cb1uprmscaffold | *Colpoptera maculifrons carinata* | Dozier in Wolcott, 1936 | Puerto Rico | Maricao | Bosque estatal Maricao Road to boys correctional camp | 18.15 | -67.05 | vii-21-2019 | ethanol | 2750 | 39, 23, 9 | | |
| CMM3 | cmm3genome | *Colpoptera maculifrons maculata* | Dozier, 1931 | Puerto Rico | Guánica | Bosque estatal 2 km north of ranger station sweeping. | 17.97 | -66.92 | June/15/2021 | ethanol | 2710 | 39, 23, 9 | | |
| CDR1 | cdr1scaffolds | *Colpoptera cf. nana* | Dozier, 1931 | Dominican Republic | Santiago Province | Juncalito, ~1000m | 18.47 | -70.64 | xi-3-4-2007 | pinned | 2676 | 39 | | |
| NCP1 | ncp1genome | *Neocolpoptera nemonticolens* | Caldwell, 1951 | Puerto Rico | Guayama | Carite State Forest | 18.1 | -66.05 | 10/3/2009 | pinned | 2671 | 39 | | |
| CCB1 | ccb1uprmscaffol | *Colpoptera cf. brunnea* | Muir, 1924 | Puerto Rico | Maricao | Bosque estatal Maricao Road to boys correctional camp | 18.15 | -67.05 | vii-21-2019 | ethanol | 2656 | 39 | | |
| CMM7 | cmm7genome | *Colpoptera maculifrons maculata* | Dozier, 1931 | Puerto Rico | Guayama | carite state forest | 18.1 | -66.05 | 10/3/2009 | pinned | 2647 | 39, 23, 9 | | |
| CMM5 | cmm5genome | *Colpoptera maculifrons maculata* | Dozier, 1931 | Puerto Rico | Vieques | Cerro Monte Pirata | 18.12 | -65.45 | 11/18/2007 | pinned | 2645 | 39, 23, 9 | | |
| Cmacu2 | cmacu2genome | *Colpoptera maculifrons maculifrons* | Muir, 1924 | Puerto Rico | Cabo Rojo | Camino de Pedernales Carr. 307 km 2.4 | 18.02 | -67.19 | 5/31/2021 | ethanol | 2641 | 39, 23, 9 | | |
| CMM1 | cmm1scaffolds | *Colpoptera maculifrons maculata* | Dozier, 1931 | Puerto Rico | Guánica | Bosque estatal 2 km north of ranger station sweeping. | 17.97 | -66.92 | June/15/2021 | ethanol | 2448 | 39, 23, 9 | | |
| CMC1 | cmc1genome | *Colpoptera maculifrons carinata* | Dozier in Wolcott, 1936 | Puerto Rico | Maricao | Bosque estatal Maricao Road to boys correctional camp | 18.15 | -67.05 | vii-28-2021 | ethanol | 2238 | 39, 23, 9 | | |
| CR_LSLV_2 | crlslv2scaffold | *Colpoptera falx* | Bahder & Bartlett, 2025 | Costa Rica | Heredia Province | La Selva Biological Station | 10.431269 | -84.005961 | 2019 | ethanol | 2043 | 39 | PP780002.1 (99.3%) | COI matches the holotype barcode of C. falx (GenBank PP780002.1) at 0.7% divergence; referred to C. falx. LSLV, La Selva Biological Station; coordinates from Barrantes et al. (2025). |
| Cmacu16 | cmacu16uprmscaf | *Colpoptera maculifrons maculifrons* | Muir, 1924 | Puerto Rico | Maricao | Bosque estatal maricao | 18.15 | -67.05 | 9/9/2006 | pinned | 1921 | 39, 23, 9 | | |
| CRAC1 | crac1scaffolds | *Colpoptera stonei* | Bahder & Bartlett, 2024 | Costa Rica | Limón Province | Almonds and Corals Lodge, near Manzanillo, Limón | | | 2019 | ethanol | 1895 | 39 | PP378885.1 (100.0%) | COI matches C. stonei (GenBank PP378885.1) at 0% divergence. AC, Almonds and Corals Lodge. |
| CR_LSLV_3 | crlslv3scaffold | *Colpoptera falx* | Bahder & Bartlett, 2025 | Costa Rica | Heredia Province | La Selva Biological Station | 10.431269 | -84.005961 | 2019 | ethanol | 1592 | 39 | PP780002.1 (99.4%) | COI matches the holotype barcode of C. falx (GenBank PP780002.1) at 0.6% divergence; referred to C. falx. LSLV, La Selva Biological Station; coordinates from Barrantes et al. (2025). |
| Blad | bladscaffolds | *Bladina sp.* | Stål, 1859 | Panama | Coclé Province | Farallion beach access rd. 08.416N080.065W 72m | 8.42 | -80.07 | viii-17-2005 | pinned | 1255 | 39 | | Identified to genus; the authority given is that of the genus. |
| Cmacu1 | cmacu1uprmscaff | *Colpoptera maculifrons maculifrons* | Muir, 1924 | Puerto Rico | Cabo Rojo | Camino de Pedernales Carr. 307 km 2.4 | 18.02 | -67.19 | 5/31/2021 | ethanol | 1109 | 39, 23, 9 | | |
| CR_VB_1 | b16crvb1scaffol | *Colpoptera acinaces* | Bahder & Bartlett, 2025 | Costa Rica | Alajuela Province | near Hotel Villa Blanca | 10.203231 | -84.485094 | 2019 | ethanol | 891 | 39 | PV232737.1 (100.0%) | COI matches the holotype barcode of C. acinaces (GenBank PV232737.1) at 0% divergence. VB, Hotel Villa Blanca; coordinates from Barrantes et al. (2025). |
| CMM4 | c16cmm4scaffold | *Colpoptera maculifrons maculata* | Dozier, 1931 | Puerto Rico | Guánica | Bosque estatal 2 km north of ranger station sweeping. | 17.97 | -66.92 | June/15/2021 | ethanol | 698 | 39, 23 | | |
| CR_Guatuso | d16crguatusosca | *Colpoptera zalomi* | Bahder & Bartlett, 2026 | Costa Rica | Alajuela Province | Guatuso | | | 2019 | ethanol | 650 | 39 | PX913410.1 (100.0%) | COI matches the holotype barcode of C. zalomi (GenBank PX913410.1) at 0% divergence. |
| JNC1 | jnc1scaffolds | *Colpoptera sp.* | Burmeister, 1835 | Jamaica | Trelawny Parish | ca. 6kmN Quick Step, nr Come Night Cave | 18.2 | -77.8 | xii-13-1975 | pinned | 555 | 39, 23 | | Identified to genus; the authority given is that of the genus. |
| Cmacu19 | cmacu19scaffold | *Colpoptera maculifrons maculifrons* | Muir, 1924 | British Virgin Islands | Guana | Guana Island, 0-80m | 18.45 | -64.72 | vii/1-14/1984 | pinned | 449 | 39, 23 | | |
| JGH | jghscaffolds | *Colpoptera sp.* | Burmeister, 1835 | Jamaica | Portland Parish | Hardwar Gap "Green Hills" | 18.1 | -76.3 | vii-24-25-1975 | pinned | 389 | 39 | | Listed under its voucher name; regarded in the Discussion as an |

| Voucher | Genome ID | Taxon | Authority | Country | Municipality | Locality | Lat. | Long. | Collected | Preservation | UCE loci | Taxon sets | Closest GenBank COI (identity) | Notes |
|---|---|---|---|---|---|---|---|---|---|---|---|---|---|---|
| | | | | | | | | | | | | | | undescribed species of Jamaha. Identified to genus; the authority given is that of the genus. |
| Cinsu2 | cinsu2scaffolds | *Colpoptera insularis* | Dozier, 1931 | Dominican Republic | Barahona | Cienega: ROad towards Cachole night coll. (Hg & UV lights) | 18.21 | -71.1 | vi-7-2008 | pinned | 386 | 39 | | |
| Cmacu21 | cmacu21scaffold | *Colpoptera maculifrons maculifrons* | Muir, 1924 | British Virgin Islands | Tortola | Tortola Island, Mt. Sage Nat. Park,490m | 18.43 | -64.62 | vii/7-8/1985 | pinned | 329 | 39, 23 | | |
| Cmacu22 | cmacu22scaffold | *Colpoptera maculifrons maculifrons* | Muir, 1924 | British Virgin Islands | Virgin Gorda | Virgin Gorda, The Baths | 18.45 | -64.37 | iii/30/1958 | pinned | 297 | 39, 23 | | |
| Cmacu23-24 | cmacu2324scaffo | *Colpoptera maculifrons maculifrons* | Muir, 1924 | US Virgin Islands | St. Croix | St. Croix, Let. | 17.74 | -64.93 | ii-5-1940 | pinned | 274 | 39, 23 | | |
| Bioll | e16biolleyanasc | *Biolleyana sp.* | Distant, 1909 | Panama | Panamá Province | 8-10km N El LLano, 16rd. km E Chepo. 09.293N078.978W 472m | 9.29 | -78.98 | viii-16-2005 | pinned | 234 | 39 | | Identified to genus; the authority given is that of the genus. |
| Uglau | uglauscaffolds | *Ugoa glauca* | Fennah, 1945 | Trinidad | | St. Augustine | 10.65 | -61.25 | iii-1949 | pinned | 218 | 39 | | |
| JBT | c15jbtscaffolds | *Jamaha sp.* | Gnezdilov & O'Brien, 2008 | Jamaica | St. Catherine Parish | Browns Town, 1mile n. of waterimount. | 18.36 | -77.45 | 6-vi-1975 | pinned | 187 | 39 | | Identified to genus; the authority given is that of the genus. |
| Vutina | vutinascaffolds | *Vutina sp.* | Stål, 1862 | Peru | | Nazareth, elev. 1000' | -6 | -76 | v-26-1970 | pinned | 181 | 39 | | Identified to genus; the authority given is that of the genus. |
| CB2 | a16cb2scaffolds | *Colpoptera brunnea* | Muir, 1924 | Puerto Rico | Mayagüez | Miradero forest | 18.2 | -67.14 | IX/16/2009 | pinned | 166 | 39 | | |
| CMM10 | cmm10scaffolds | *Colpoptera maculifrons maculata* | Dozier, 1931 | Puerto Rico | Ponce | Caja de Muertos Isl. | 17.96 | -66.53 | xii-5-1947 | pinned | 170 | 39, 23 | | |
| Cmacu24-25 | e15cmacu2425sca | *Colpoptera maculifrons maculifrons* | Muir, 1924 | Dominica | | Ridgefield, 1200ft | 15.42 | -61.37 | i-1940 | pinned | 122 | 39, 23 | | |
| Dozer | dozerscaffolds | *Dozierana gibbicollis* | (Dozier, 1931) | Haiti | | Pt. au. Pr. | 18.54 | -72.34 | Feb. ??? | pinned | 122 | 39 | | Dozierana is monotypic, hence D. gibbicollis. |
| Cinsu1 | cinsu1scaffolds | *Colpoptera insularis* | Dozier, 1931 | Dominican Republic | Barahona | Cienega: ROad towards Cachole night coll. (Hg & UV lights) | 18.21 | -71.1 | vi-7-2008 | pinned | 123 | 39 | | |
| Cmacu25-26 | g15cmacu2526sca | *Colpoptera maculifrons maculata* | Dozier, 1931 | British Virgin Islands | Anegada | Anegada, West End | 18.47 | -64.33 | vi-4-1966 | pinned | 96 | 39, 23 | | |
| JNC2 | d15jnc2scaffold | *Colpoptera sp.* | Burmeister, 1835 | Jamaica | Trelawny Parish | | 18.2 | -77.8 | xii-13-1975 | pinned | 43 | 39 | | Listed under its voucher name; regarded in the Discussion as an undescribed species of Jamaha. Identified to genus; the authority given is that of the genus. |
| CMC4 | cmc4scaffolds | *Colpoptera maculifrons carinata* | Dozier in Wolcott, 1936 | Puerto Rico | | Carite Mtns. 2200ft. | 18.1 | -66.05 | x-2-1947 | pinned | 93 | 23 | | |
| Cmacu20 | h15cmacu20scaff | *Colpoptera maculifrons maculifrons* | Muir, 1924 | British Virgin Islands | Guana | Guana Island, 0-80m | 18.43 | -64.72 | vii/5-23/1985 | pinned | 74 | 23 | | |
| jnew1 | jnew1scaffolds | *Jamaha sp.* | Gnezdilov & O'Brien, 2008 | Jamaica | | Newcastle | | | x-1950 | pinned | 70 | | | Identified to genus; the authority given is that of the genus. |
| Cmacu23 | f15cmacu23scaff | *Colpoptera maculifrons maculifrons* | Muir, 1924 | US Virgin Islands | St. Thomas | St. Thomas , ex. fruit fly trap | 18.34 | -64.93 | vii-10-1958 | pinned | 41 | 23 | | |
| CMM9 | a15cmm9scaffold | *Colpoptera maculifrons maculata* | Dozier, 1931 | US Virgin Islands | St. Thomas | St. Thomas | 18.34 | -64.93 | ii/28/1947 | pinned | 34 | 23 | | |
| CMM8 | b15cmm8scaffold | *Colpoptera maculifrons maculata* | Dozier, 1931 | US Virgin Islands | St. Thomas | St. Thomas | 18.34 | -64.93 | ii/30/1947 | pinned | 19 | 23 | | |
| - | GCA_010016005.2 | *Zanna intricata* | (Walker, 1858) | | | | | | | | | 39 | | Published genome (GenBank), used to root the tree; authority in parentheses because the species was described in another genus. |
